# Quantitative imaging of single-cell oxidative stress by white autofluorescence

**DOI:** 10.64898/2026.12.11.773310

**Authors:** Geng Wang, Xiaoxia Liao, Shu Wang, Jindou Shi, Janet E. Sorrells, Edita Aksamitiene, Shirui Luo, Jennifer Mitchell, Carlos A. Renteria, Rishyashring R. Iyer, Eric J. Chaney, R.A.C “Chanaka” Rabel, Derek J. Milner, Lianhuang Li, Matthew B. Wheeler, Martha U. Gillette, Alexander Schwing, Jianxin Chen, Wei Wang, Haohua Tu

## Abstract

Despite the acceptance of oxidative stress as a global concept in redox biology and medicine, its measurement remains unreliable, limiting widespread applications in chronic disease prevention, healthy aging, nutrition, and physical exercise. We hypothesize that cellular ultraviolet-to-infrared fluorescence from simultaneously excited intrinsic metabolites, i.e. white autofluorescence, contains spectroscopic cues that not only quantitatively decouple oxidative stress from co-existing metabolic noises such as oxidative damage and metabolic oxidation, but also noninvasively track oxidative stress at the single cell level. A system-level label-free multiphoton imaging experiment has thus tested diverse predictions from this hypothesis, producing one unique metric of oxidative stress that satisfies highly strict criteria for self-consistency and validation. In this way, seemingly random live cells in different fields-of-view and arbitrary *in vitro* or *in vivo* contexts can be directly compared to interrogate redox heterogeneity, as opposed to alternative analytical methods often complicated by measurement-associated oxidations.

## Introduction

Redox biology evolves heterogeneously among single cells in development, aging, and chronic diseases^1^. As a global concept in this field, oxidative stress has been defined as “an imbalance between oxidants and antioxidants in favor of the oxidants, leading to a disruption of redox signaling and control and/or molecular damage”^2^. Ironically, a reliable technique to measure this widely used term (in 281,726 research articles up to 2022) remains elusive^3^, raising the question whether it has clinical utility^4,5^. Limiting the scope at the single-cell level^6^, we summarize 5 testable implications from this definition: (I) a selected pair of oxidant and antioxidant becomes correlated in their cellular concentrations against arbitrary cell types and biological contexts, reflecting normal physiology of redox signaling and control that balances the rates of overall reactive oxygen species (ROS) production versus scavenging^3,4^; (II) under acute oxidative stress at a timescale of minutes, concentration elevation of the oxidant precedes that of the antioxidant due to the causal relation between oxidant *cause* and antioxidant *effect*, and depending on the magnitude of the oxidative stress, may or may not cause molecular damage^3,7^; (III) oxidative stress increases with cell senescence, organismal development/aging, immune response to infection, and disease progression^1^, and also after an exposome treatment independent of exogeneous stressors such as chemical exposure and nutritional challenge^8^; (IV) low oxidative stress occurs at the opposite side of the balance termed as ‘reductive stress’^2^, which disrupts redox signaling/control and limits cell differentiation in organismal development^9^; and (V) as a fundamentally unsteady state during homeodynamics^8^, oxidative stress can be decorrelated with (decoupled from) the redox equilibrium under steady state homeostasis between a critical redox couple, e.g. reduced (GSH) versus oxidized glutathione (GSSG) or reduced (NADH) versus oxidized nicotinamide adenine dinucleotide (NAD)^10^. Without systematically testing these implications, diverse established measurements of specific ROS and oxidative damage along with total antioxidant activity tests and omics assays have only estimated oxidative stress indirectly^11^.

To address this unmet need for quantifying single-cell oxidative stress, a noninvasive sensing method such as autofluorescence (AF) spectroscopy and imaging is preferred^12^. First, intrinsically fluorescent metabolites allow probing redox equilibrium through reduced nicotinamide adenine dinucleotide (phosphate) [NAD(P)H] and flavin adenine dinucleotide (FAD)^13^, i.e. the oxidation-reduction ratio (ORR) based on AF ratio metric FAD/[FAD+NAD(P)H] indicative of the critical biochemical redox ratio of NAD/(NADH+NAD)^10,14^, and probing cumulative oxidation (e.g. oxidative damage related to the popular aging pigment of lipofuscin^12,15^) and/or acute oxidation through oxidation-induced red fluorescent species (ORFS)^16^, and probing *de novo* NAD synthesis in the kynurenine pathway through tryptophan^17^ (Fig. 1a). A metabolic context based on redox equilibrium, oxidative damage, acute oxidation, and *de novo* NAD synthesis might decouple them as metabolic noises from suitably AF-measured oxidative stress. Second, AF sensing of oxidative stress under unperturbed (*in vivo*) physiology eliminates the need for sample handling/preparation and thus avoid the related artifacts from measurement-associated oxidation^11^. Also, imaging specific ROS and acute oxidation by fluorescently labeled chemical targets with or without genetic modification^6,11^ is often complicated by imaging-induced ROS known as phototoxicity^18^, which may be monitored and mitigated under time-lapse AF imaging^19^. Third, in contrast to labeled fluorescence contaminated by AF unpredictably^20^, AF itself in *in vitro* and *in vivo* imaging applications (Fig. 1b) is amenable for routine calibration and rigorous quantification^21^. Despite these benefits, decades of label-free optical metabolic imaging (OMI) by a large community^22^ have not quantified single-cell oxidative stress, likely due to the inability to simultaneously excite a maximal variety of intrinsic fluorophores without phototoxicity and generate a ‘white’ AF across 340-740 nm (Fig. 1a). This inability would prevent the decoupling of measured oxidative stress from its metabolic context (noises) free of the sample motion artifacts from sequential imaging of these fluorophores^23^.

**Fig. 1.**
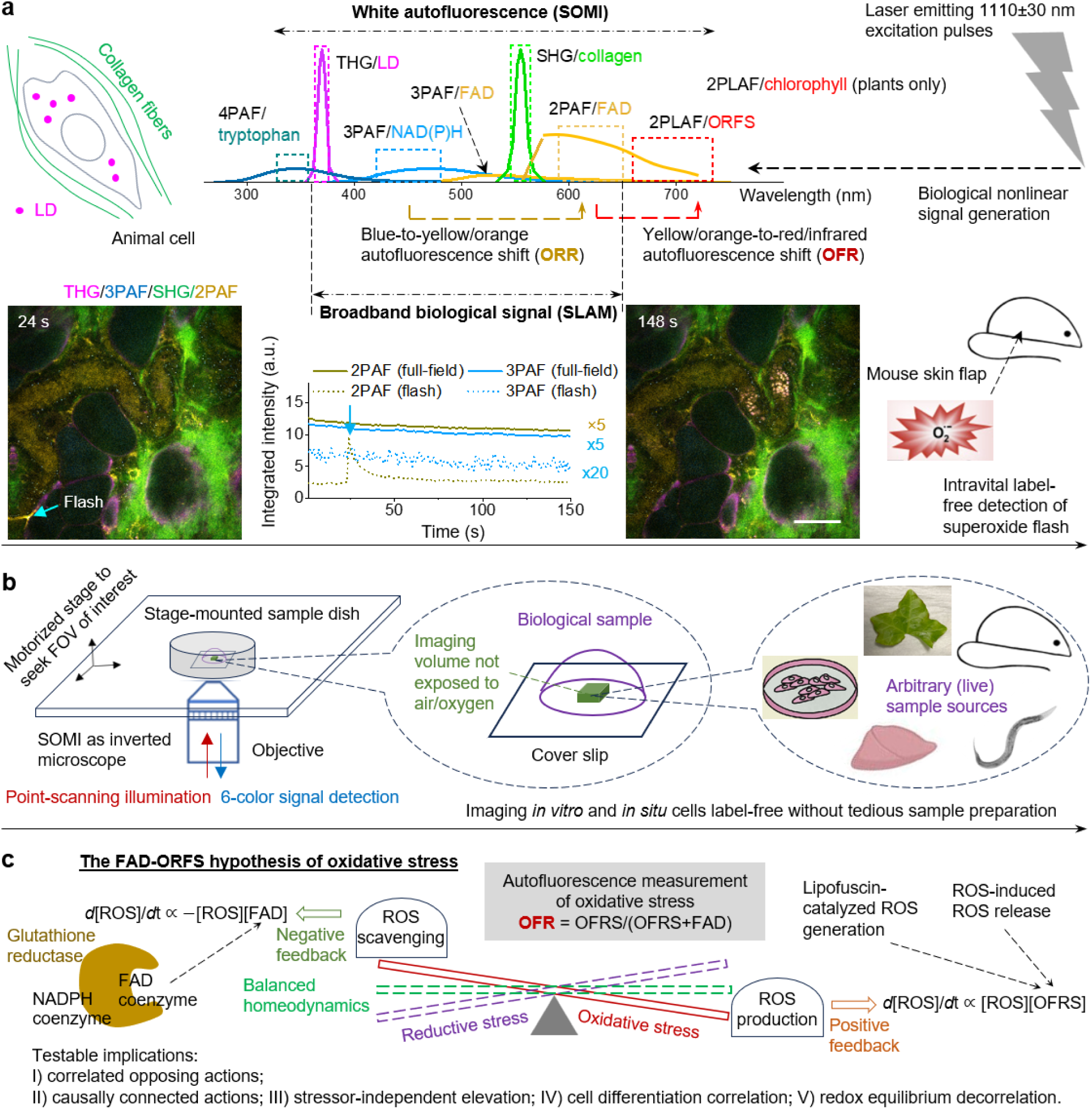
Concept of white autofluorescence generation for measuring single-cell oxidative stress. **a**, White autofluorescence generated by SOMI versus broadband biological signal generated by its precedent (SLAM) in/around an animal cell, showing optically filtered (broken boxes) nonlinear signals (colored curves) and responsible intrinsic metabolites with 4PAF/tryptophan and 2PLAF/ORFS available only from SOMI, in which dimensionless ORR (metabolic oxidation) and OFR (oxidative stress) can be simply measured and compared by two autofluorescence long-wavelength shifts. As to SLAM, a spontaneous ‘superoxide flash’ (2PAF/FAD spike) in one peripheral neuron (cyan arrows) of mouse skin flap was detected under time-lapse intravital imaging (Supplementary Movie 2). Scale bar, 50 µm. **b**, Technological features of SOMI that allow flexible access and imaging of *in vitro* and *in situ* cells without measurement/imaging-associated oxidation (middle). **c**, The FAD-ORFS hypothesis of oxidative stress and its 5 testable implications (see text), featuring FAD as antioxidant and ORFS as oxidant with an imbalance that leads to either reductive or oxidative stress.

Here, we develop a new bioimaging technique that can safely (gently) generate the white AF. This enables testing a FAD-ORFS hypothesis of oxidative stress spectroscopically with two features: (a) the specific pair of oxidant and antioxidant are selected as ORFS versus FAD to broadly reflect the rates of overall ROS production versus scavenging, in addition to their well-appreciated roles of cumulative/acute oxidation (ORFS)^15,16^ versus cellular bioenergetics (FAD)^14,22^; and (b) AF-quantified oxidative stress is defined as the ORFS-to-FAD ratio (OFR) of ORFS/(ORFS+FAD), paralleling the ORR-based metabolic oxidation of FAD/[FAD+NAD(P)H] under redox equilibrium famously defined by Britton Chance^13^ (Supplementary Table 1). The rationale for FAD as an antioxidant^24^ arises from its often ‘forgotten’ role as a coenzyme^2^ for glutathione reductase^25^ (Fig. 1c), which regenerates the master antioxidant of GSH^1,6,10^. It is thus reasonable that FAD concentration/AF is correlated with the overall ROS scavenging rate in a live cell. The rationale for ORFS concentration/AF to reflect overall ROS production rate arises from its role as lipofuscin that can catalyze ROS production^26^, and more broadly from the acute oxidation-mediated positive feedback known as ROS-induced ROS release^27^ (Fig. 1c). These rationales are motivated by a body of evidence showing either elevated red/infrared AF from ORFS or elevated yellow/orange AF from FAD after an induction period by diverse exposome stressors (Supplementary Table 2), which suggests the existence of causal relation between an oxidant cause and an antioxidant effect. In this study, we systemically test the FAD-ORFS hypothesis of oxidative stress according to the above 5 implications (Fig. 1c), which ensure high self-consistency and rigorous validation of our quantitatively defined oxidative stress. From seemingly random live cells in arbitrary biological contexts, we demonstrate that the OFR-defined single-cell oxidative stress, but not the ORR-defined metabolic oxidation, drives cell differentiation from organismal development toward aging and chronic diseases.

## Results

### Photon order-multiplexed imaging reveals dynamic antioxidant role of 2PAF/FAD

First, to generate the envisioned white AF informative of multiple cellular metabolites, we selected label-free multiphoton imaging^19^ widely adopted by OMI^22^. Because different metabolites are optimally excited at different wavelengths, a tunable-wavelength excitation is typically required for sequential imaging, which is prone to ROS-mediated phototoxicity^18^ and motion artifacts in multicolor co-registration^23^. To overcome this technical challenge, we produced multiplex 4-, 3-, and 2-photon excited AF (4PAF, 3PAF, 2PAF, and 2PLAF where ‘L’ stands for ‘long-wavelength’) and second-/third-harmonic generation (SHG/THG) by a 1110-nm-centered laser^28^, introducing 2 additional AF channels of 4PAF/tryptophan and 2PLAF/ORFS into the 4-channel simultaneous label-free autofluorescence-multiharmonic (SLAM) microscopy that has visualized lipid droplet (LD) via THG, NAD(P)H via 3PAF, extracellular collagen via SHG, and FAD via 2PAF (Fig. 1a)^19,21,28^. We thus termed this method super-multiplex OMI (SOMI), in which 6 spectrally overlapped signals across 340-740 nm were unmixed by a calibrated 6×6 photon crosstalk matrix using fluorophore solutions^21^ (Supplementary Fig. 1). Similar two-photon excited imaging of ORFS has been achieved by 1120-nm excitation^29^, while label-free high photon order imaging up to 5 by 1550-nm excitation^30^.

We then varied the incident power to detect the earliest phototoxicity during time-lapse SOMI using a fast repeated point-scanning illumination (Supplementary Table 3). Indeed, we detected at 16.5 mW the earliest phototoxicity in the stromal cells of *ex vivo* rabbit intestine (Fig. 2a, i; Supplementary Fig. 2), i.e. a reductive response of increasing 3PAF/NAD(P)H (note that NAD and NADP are not fluorescent) likely from increased NADPH coenzyme in glutathione reductase^25^ to activate antioxidation (Fig. 1c). At slightly high 17 mW, another response of increasing 2PAF/FAD emerged (Fig. 2a, ii) (note that FADH_2_ is not fluorescent) likely from increased FAD coenzyme in glutathione reductase^25^ to reinforce antioxidation (Fig. 1c). This occurred at a lower threshold of 16.5 mW in adjacent bacteria (Fig. 2a, iii) and individual erythrocytes in *ex vivo* rabbit kidney (Fig. 2a, iv; Supplementary Fig. 3). However, from FAD-containing chloroplasts^31^ in a green ivy leaf illuminated at only 7.5 mW, we detected the phototoxicity of increasing 2PAF (but not 3PAF) during normal Kautsky effect (Fig. 2b, top) in which 2PLAF was dominated by chlorophyll AF^32^ (Fig. 1a), producing two-photon photosynthesis in a ‘dark’ laboratory outside solar spectrum (Supplementary Movie 1). It mimicked regular visible single-photon photosynthesis^33^ from the perspective of two-photon vision^34^. No increasing 2PAF was observed from a yellow (non-vital) leaf, which contrasted oppositely with the green leaf in 2PLAF/2PAF composite image (Fig. 2b, bottom). Collectively, live cells or organelles are no longer passive objectives of imaging, but active participants that sense SOMI phototoxicity through FAD.

**Fig. 2.**
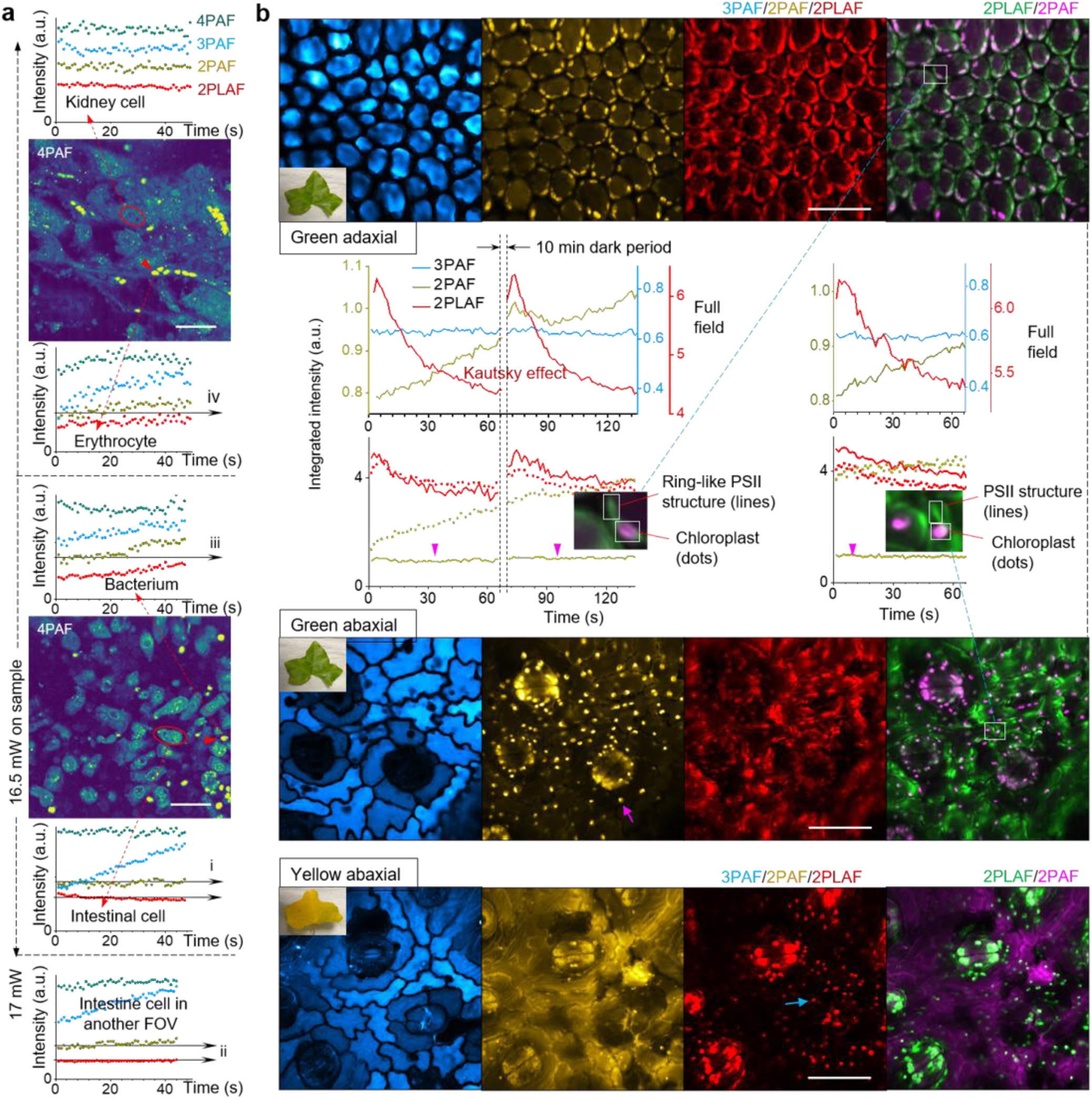
Cellular NAD(P)H and FAD responses to SOMI phototoxicity. Scale bar: 50 µm; frame averaging (1 in **a** and 20 in **b**). **a**, Time-lapse imaging of *ex vivo* mouse kidney and rabbit intestine showing autofluorescence kinetics of segmented single cells, among which erythrocytes can be identified by vessel-shaped distribution (Supplementary Fig. 3) and bacteria can be differentiated from non-living particles by increasing 3PAF under rather constant 4PAF (i.e. stable illumination). **b**, (Top) Adaxial and abaxial sides of a green ivy leaf with plausibly 3PAF/stilbene-visible vacuoles, 2PAF/FAD-visible chloroplasts (magenta arrow), and ×20-attenuated 2PLAF/chlorophyll-visible photosynthesis system II (PSII) under full-field recurrent Kautsky effect in two phases (red curves) with increasing chloroplast visibility (yellow curves). The otherwise 2PAF-invisible chloroplasts emerge with increasing FAD during time-lapse imaging (Supplementary Movie 1), a subtle effect that has been masked by intense but decreasing chlorophyll fluorescence from standard measurements (Ref. 32). The same effect is found for a segmented chloroplast (dotted curves) but not adjacent PSII (solid curves and arrowheads), while the abaxial side more clearly shows the dominance of continuous PSII over discrete chloroplasts in the Kautsky effect. (Bottom) Yellow ivy leaf with unattenuated 2PLAF/chlorophyll-visible chloroplasts (cyan arrow) not visible by 2PAF/FAD.

Because high FAD marks the chemotherapy-resistant cancer stem cells^35^ and serial passaging-stressed cells before death^36^, the increasing 2PAF observed in various photo-stressed plant/animal cells may arise from specific FAD-dependent antioxidation. Another evidence supporting this interpretation was observed during intravital SLAM imaging of a mouse, showing an otherwise ‘mysterious’ 2PAF spike in a peripheral neuron (Fig. 1a, arrows) that might be attributed to the antioxidant FAD (but not NADPH) response to a spontaneous ∼10-s ROS flash^37^ (Supplementary Movie 2). In summary, increasing FAD narrowband AF appears complementary with the well-appreciated NADPH-dependent antioxidation^5,8,10^ with increasing NAD(P)H narrowband AF, reflecting two independent conservative antioxidant responses related to glutathione reductase (Fig. 1c) that can monitor/restrict phototoxicity more sensitively than the broadband hyper-fluorescence^19^.

### White AF uncovers 2PLAF/ORFS as specific indicator for cumulative and acute oxidation

Subsequently, we lowered the incident power to 15 mW, which sustained long time-lapse imaging of live *in vitro* animal cells and vital (*ex vivo* or *in vivo*) animal tissues using 3PAF/2PAF as inline phototoxicity indicator, i.e. >200 frames at 1-3 frame/s (∼300×300 µm^2^ frame area). It was thus fixed for all data collection and quantification under diverse/arbitrary biological contexts (see Methods). The high single-frame signal-to-noise ratio (SNR) enabled real-time search for a FOV by a motorized microscope stage (Supplementary Fig. 4). The FOV was then fixed when cells were recognized. Depending on signal strength, 1-100 frame averaging was performed to compare various *in vitro* cells with diverse cells in tissues (*in situ*), which were manually segmented for quantitative comparison (Fig. 3a; Supplementary Fig. 5 and Fig. 6). We examined the 6-channel/color SOMI intensity profile across indexed cell types (Supplementary Tables 4-6) with or without the photon crosstalk matrix-based compensation, which largely cleared the SHG signals in regular collagen-free cells as expected (Fig. 3b, stars), but not *in situ* (*ex vivo* or *in vivo*) cells with co-localized extracellular collagen due to sample motion artifact^23^ (Fig. 3b, arrows). Larger heterogeneities in the SOMI profile were found among different cell types than different cells in one cell type, justifying the classification of these cell types (Supplementary Table 5). Comparable single-cell signals were obtained from ultraviolet 4PAF, blue 3PAF, yellow/orange 2PAF, and red/infrared 2PLAF, confirming the phototoxicity-free acquisition of white AF across 340-740 nm (Fig. 3b).

**Fig. 3.**
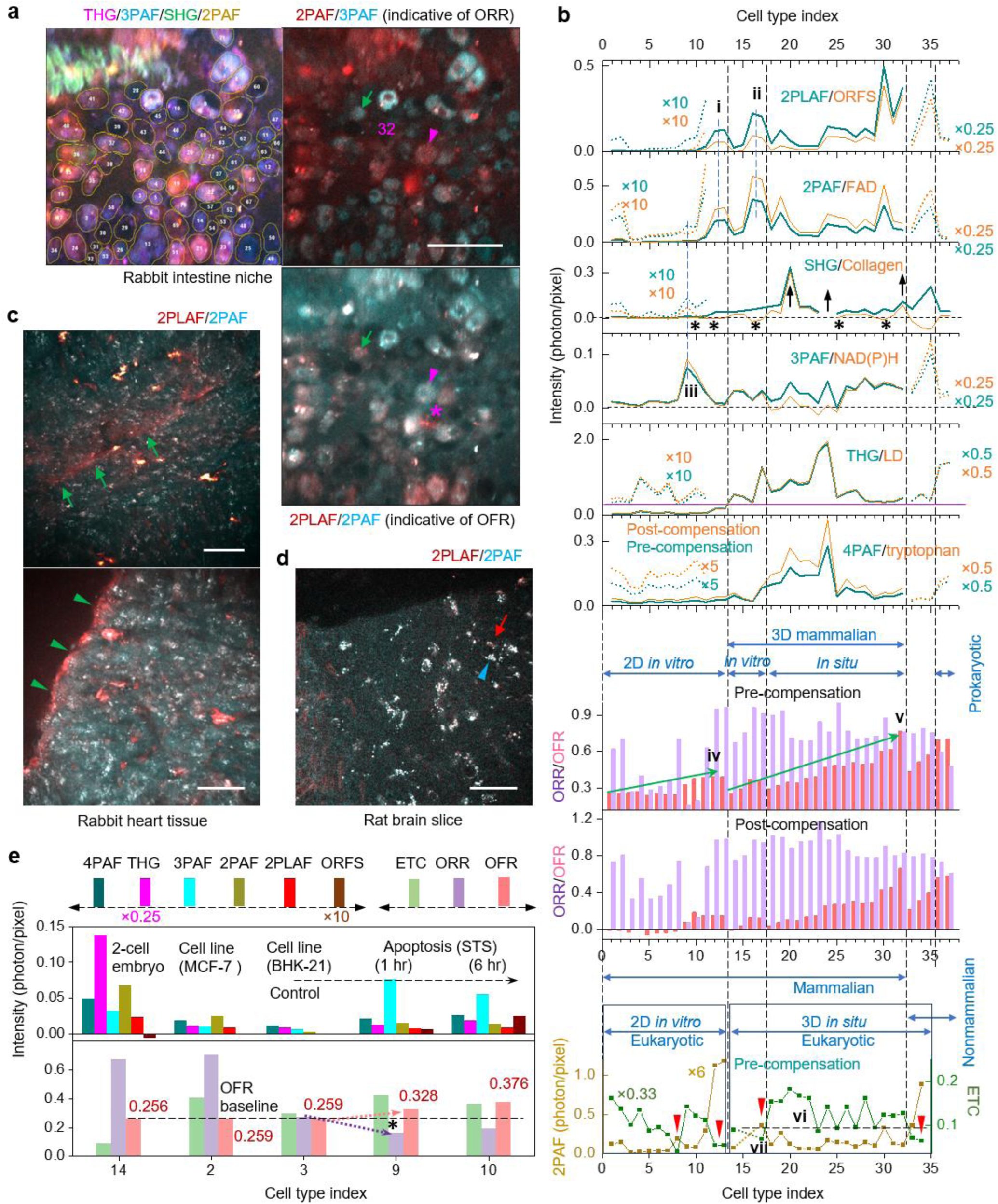
Comparison of SOMI-profiled single-cell metabolism across diverse cell types. Scale bar: 50 µm. **a**, Individually segmented stromal cells (Cell type 32) in a rabbit intestine niche (see Supplementary Table 6), in which a high-OFR low-ORR cell (arrow) contrasts sharply with a low-OFR high-ORR cell (arrowhead). **b**, Multiparameter SOMI profiles across indexed cell types from segmented live cells *in vitro* and *in situ* (see Supplementary Tables 4,5). **c**, Uniquely 2PLAF-visible extracellular structure indicative of an atherosclerotic plaque (arrows) in *ex vivo* heart tissue from a cancer-induced rabbit, and uniquely 2PLAF-visible exposed surface of this sample due to sample preparation-induced oxidation (arrowheads). **d**, Compartmentalized OFRS in lysosomes (punctuated form of lipofuscin) (arrow) and FAD in mitochondria (arrowhead) from mature *in situ* neurons, which lack a discernable shape for cell segmentation. **e**, Comparative 9-parameter SOMI profiles from 5 cell types that reveal a baseline of OFR for *in vitro* and *in situ* cells along with STS/apoptosis-induced OFR elevation (star) in an endpoint imaging assay.

For 3D *in situ* cells, narrowband (∼10 nm) THG is more efficient than the white AF to convert incident photons into signal photons with an efficiency of ∼1×10^-10^, so that the latter appeared as the plateau of a THG spectral peak with comparable integrated intensity of ∼1 photon/pixel per frame (Fig. 1a). Among 6 SOMI colors, THG unambiguously separates *in situ* versus *in vitro* live cells with an elevated efficiency (Fig. 3b, magenta line), likely due to the strong back-reflected cellular THG/LD from 3D tissues versus 2D cell culture^38^. Interestingly, this separation is invalid using 2PLAF, which shows abnormally high ORFS in some *in vitro* stem cells (Cell Type 12/13 in Fig. 3b, i). If this large ORFS was caused by a large extent of oxidation, the concurrently elevated 2PAF/FAD might have provided the necessary antioxidant protection from cell death (Fig. 3b, i). To confirm this oxidation origin of ORFS, we conducted SOMI on *ex vivo* heart tissue from a cancer-induced rabbit (see Methods) and observed uniquely 2PLAF-visible elongated extracellular structures across 652-740 nm (Fig. 3c, arrows; Supplementary Fig. 7), which might be attributed to the AF-detectable atherosclerotic plaques across 643-713 nm after cumulative oxidation^39^ due to the cancer-cardiovascular disease connection^40^. Interestingly, high ORFS was also observed at the exposed surface of this sample with routine (aerobatic) preparation (Fig. 3c, arrowheads), confirming the AF-detectable acute oxidation across 660-720 nm^16^. Our data collection avoided this measurement-associated oxidation by placing imaging plane at least 20 µm below tissue surface and excluding all FOVs at the exposed surface (Fig. 1b, middle; Supplementary Table 3). Taking together, the observed 2PLAF/ORFS functions as a specific indicator for both cumulative and acute oxidation.

### Single-cell analysis recovers FAD-ORFS correlation among 6 independent signals

Next, to test Implication I and its predictions, we recovered the striking 2PAF/FAD-2PLAF/ORFS correlation across arbitrary cell types (Fig. 3b) despite a widely varied 2PLAF/2PAF ratio from 0.35 to 3.4 (Supplementary Table 5). This variation justifies the existence of two chemical species responsible for 2PLAF and 2PAF and the ignorance of 2PAF/ORFS signal in the photon crosstalk matrix (Supplementary Fig. 1). Morphologically, the diffusive 2PLAF/ORFS distribution in all segmented cells (Supplementary Table 5) differs sharply from the punctuated form of lipofuscin granules^12,15^ in the observed neurons of a mature rat brain that lacks a discernable shape for cell segmentation (Fig. 3d). This may explain the large difference in AF spectrum between the observed ORFS (red-to-infrared)^16,39^ and reported aging pigment of lipofuscin (blue-to-red)^12,15^. However, ORFS may contain lipofuscin-like species from cumulative oxidation not in a punctuated form^29^. As an implication from this correlation, the imbalance in the definition of oxidative stress is generally small for live cells where the 2PAF-revealed FAD antioxidant largely balances the 2PLAF-revealed ORFS oxidant. In particular, the ultrahigh 2PAF/ORFS observed from early bovine embryos free of cell senescence, likely required for redox signaling/control in normal development, is balanced by an ultrahigh 2PLAF/FAD (Fig. 3b, ii).

Another striking correlation exists between 4PAF/tryptophan and THG/LD among the 6 independent SOMI colors (Fig. 3b), warranting the search for another causal relationship. To demystify this correlation, we conducted imaging on a plant sample and observed uniquely 4PAF-visible distributions not visible by other SOMI colors including THG (Supplementary Fig. 8). However, uniquely 4PAF-visible features are rarely observed in animal samples with presumably higher LD/THG than plant samples, suggesting that free tryptophan fluorescence (4PAF) is proportional to the microenvironmental hydrophobicity revealed by LD/THG level^41^. We thus define an effective tryptophan concentration (ETC) as the ratio of 4PAF/tryptophan versus THG/LD. Interestingly, post-compensated ORR (or OFR) and ETC are monotonically correlated with the blue-to-yellow/orange (or yellow/orange-to-red/infrared) AF long-wavelength shift and dimensionless 4PAF/THG of raw signals, respectively (Supplementary Fig. 9). We thus adopt pre-compensated ORR/OFR/ETC for all analysis discussed below. The combination of 3 derived dimensionless metrics (ETC, ORR, and OFR) and recovered ORFS with the raw 5-color (SHG-less) SOMI profile constitutes a 9-parameter metabolic profile to characterize a specific cell type (Fig. 3e). The lowest OFR (∼0.25) with near-zero ORFS (cumulative and acute oxidation) is convergently approached by a 2-cell stage bovine embryo (Supplementary Fig. 5) and two immortal mammalian cell lines despite their widely varied SOMI intensity profiles (Fig. 3e, top), forming a common baseline of OFR-defined oxidative stress for *in situ* and *in vitro* cells, respectively (Fig. 3b, green arrows).

### Kinetic imaging assay unveils reversible acute oxidation and causal FAD-ORFS relation

Next, to test Implication II and its predictions, we incorporated SOMI into *in vitro* kinetic imaging assay^42^ to visualize phototoxicity-free metabolic responses to a transient exposure of potent apoptosis inducer staurosporine^43^ (STS) and carbonyl cyanide 4-(trifluoromethoxy)phenylhydrazone (FCCP) versus *N*^5^,*N*^6^-Bis(2-fluorophenyl)[2,1,3]oxadiazolo[4,5-*b*]pyrazine-5,6-diamine (BAM15) (Supplementary Fig. 10). They pair as relatively toxic versus nontoxic mitochondrial uncouplers (FCCP vs. BAM15) that dissipate the proton gradient across the inner mitochondrial membrane and decouple electron transport from ATP synthesis^44^. In contrast to imaging static cells at different snapshots, this assay senses multiple cellular metabolites and their interactions within dynamically varying cells in real time (Fig. 4a). The kinetically increased ORR immediately after FCCP/BAM15 (but not STS) exposure confirmed the underlying mechanism of mitochondrial uncoupling (Fig. 4b)^44,45^. The THG spike from BAM15 (but not FCCP or STS) exposure may be attributed to lipid nanovesicle^46^ mediated endocytosis specific to BAM15 (Fig. 4a; Supplementary Movie 3). The significantly increased 3PAF from STS exposure but not the significantly increased 2PAF/FAD from BAM15 exposure (Fig. 4a), was detectable from the corresponding endpoint imaging assay (Fig. 3b) widely used in drug discovery (Supplementary Table 7). On the other hand, increased OFR and apoptosis-specific cell morphology with STS exposure were detectable from the endpoint but not kinetic assay (Fig. 3e,4c vs. Fig. 4a,4b). These results highlight the complementary benefit of using both endpoint and kinetic assays. The increased 3PAF might mark apoptotic cells *in vivo* specifically (Fig. 3b, iii).

**Fig. 4.**
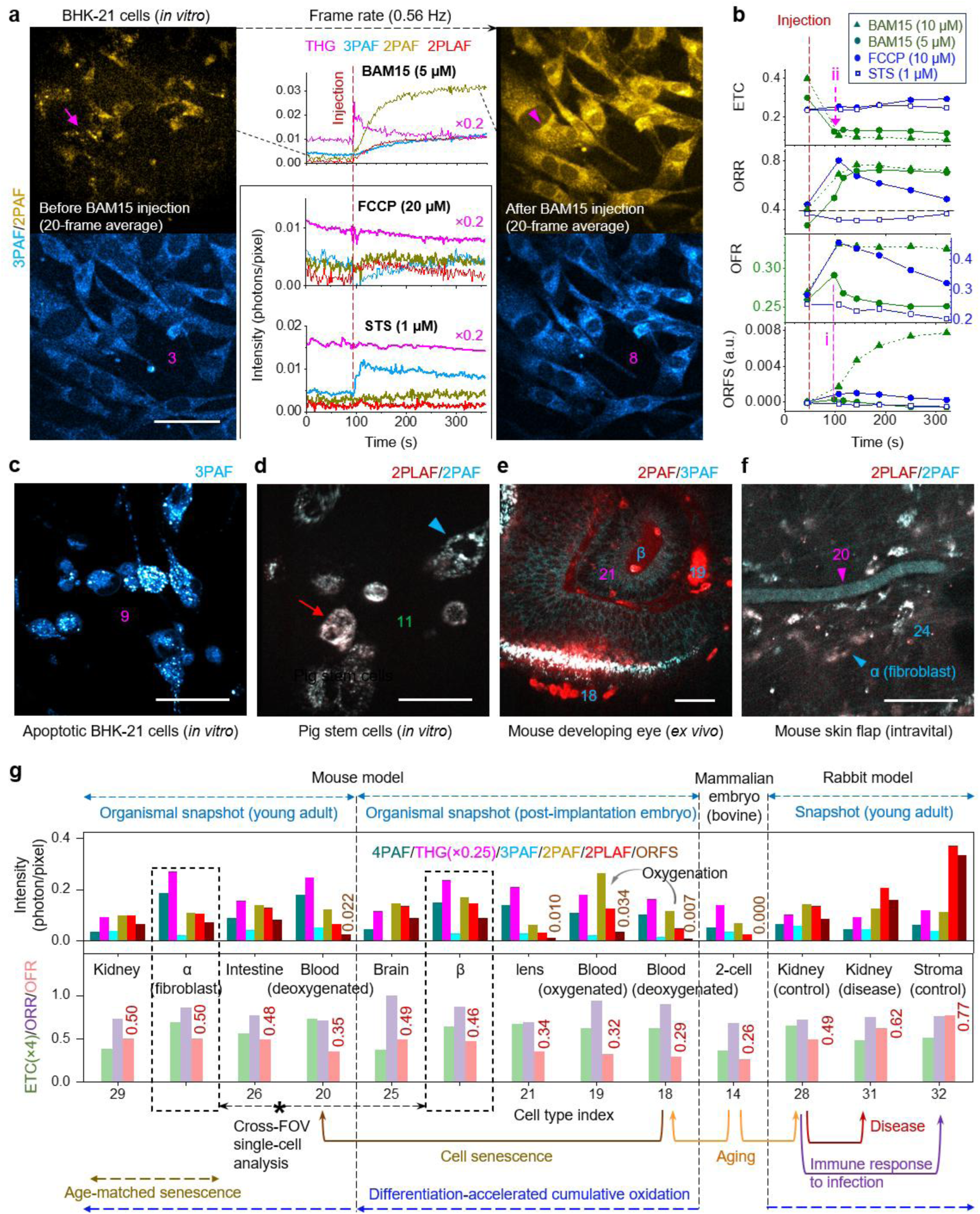
Tracking single-cell metabolic states and detecting oxidative stress. Scale bar: 50 µm; numbers in images specify cell types (cell type details in Supplementary Table 4). **a**, *In vitro* kinetic SOMI assay (Supplementary Fig. 10) after injecting a drug (BAM15, FCCP, or STS) showing dynamic changes in THG, 3PAF, 2PAF, and 2PLAF from segmented BHK-21 cells (middle), and composite 3PAF/2PAF images showing the emergence of 2PAF-visible cytoplasm (arrowhead) beyond mitochondria (arrow) after BAM15 injection (Supplementary Movie 3). **b**, The corresponding changes in ETC, ORR, LFR, and ORFS. **c**, Endpoint SOMI assay of 1-hr 2-µM STS treated BHK-21 cells with apoptosis-specific morphology. **d**, Nutritionally challenged pig stem cells showing stress in high-OFR cells with a sphere-like morphology (arrow) versus low-OFR cells with normal morphology (arrowhead). **e**, Mouse developing eye with two clusters of red blood cells (18,19), lens (21), and a ‘mysterious’ cell (β) inside lens cavity (3D details in Supplementary Movie 4). **f**, A niche of mouse skin flap showing flowing red blood cells (20) and neighboring fibroblasts (24), one of which (α) is used for cross-FOV single cell analysis. **g**, Elevated single-cell OFR (oxidative stress) due to organismal aging, cell senescence, disease, immune response to infection, and differentiation-accelerated cumulative oxidation (cell type details in Supplementary Table 4), along with the cross-FOV single-cell analysis (star).

Considering the rather universal ROS production from drug exposure^47^, we attributed the larger (>10×) increase in 2PAF/FAD from BAM15 versus FCCP exposure to a stronger antioxidation responsible for less toxic mitochondrial uncoupling^44^, and the absence of this increase from STS exposure to bypassing this antioxidation toward cell death (Fig. 4a). Similarly, we attributed the increase in 3PAF/NAD(P)H from BAM15 and STS exposures to the NADPH-dependent antioxidation with increased 3PAF lifetime^48^, which was collected along with the intensity by fluorescence lifetime imaging microscopy (FLIM)^21^ (Supplementary Fig. 10). These observations reinforce that the FAD-dependent antioxidation occurs independently from its NADPH counterpart, but additionally, suggest a larger role in resisting cell death^36^ that may lead to the survival advantage of FAD-high cancer stem cells^35^. Although a 10-µM BAM15 exposure caused irreversible oxidative damage of elevated ORFS and OFR, a 5-µM BAM15 exposure caused only a transient elevation of ORFS and OFR, i.e. reversible acute oxidation (Fig. 4b, i). This evidence strongly supports a causal relationship between the ORFS oxidant and FAD antioxidant, i.e. the rise in OFR indicates a faster rise of ORFS (acute ROS increase as cause) over FAD (antioxidant response as effect). The corresponding FAD-dependent antioxidation occurred mainly in cytoplasm rather than mitochondria^49^ (Fig. 4a), defying the common knowledge of compartmentalized FAD in mitochondria^45^. Interestingly, the ORFS-revealed oxidation from a 10-µM FCCP exposure lay between those from 5-µM and 10-µM BAM15 exposures, whereas no acute oxidation was detected from a 2-µM STS exposure (Fig. 4b) despite the emergence of cumulative oxidation (elevated ORFS and OFR) at a longer timescale of hours (Fig. 3e). The comparative kinetic and endpoint assays enable complementary interpretation of drug mode of action (Supplementary Table 8).

### Exposome, aging, and disease broadly elevate OFR but not necessarily ORFS

Next, to test Implication III and its predictions, we explored how a nutritional challenge affected primary pig stem cells derived from adipose (see Methods). Because culture media was not optimized, the cells exhibited heterogeneities in 2PLAF/2PAF composite image in which a high OFR coincided with a sphere-like morphology indicative of cell stress (Fig. 4d vs. Fig. 4a,4c). This nutritional challenge, along with the stressor of chemical exposure (Fig. 4b) that may cause apoptosis (Fig. 3e, Fig. 4c), confirms the predicted OFR elevation independent of the exogeneous stressors of exposome. To examine if cellular oxygenation^50^ could function as an endogenous stressor, we compared mouse red blood cells (erythrocytes) with elevated 2PAF and 2PLAF (but not 4PAF and THG) from embryonic oxygenated to deoxygenated capillaries (Cell Types 18 and 19), with those from a mature deoxygenated (low ORR) blood vessel (Cell Type 20, Fig. 4e-4g). From the baseline of 2-cell stage mammalian embryo with no cumulative and acute oxidation (OFRS 0.000), the deoxygenated embryonic erythrocytes attained a detectable cumulative oxidation from organismal development (ORFS 0.007) whereas the oxygenated embryonic erythrocytes (or deoxygenated mature erythrocytes) exhibited a larger ORFS of 0.034 (or 0.022) due to additional oxygenation-induced acute oxidation (or senescence-induced cumulative oxidation) (Fig. 4g). The larger effect of cellular oxygenation over cell senescence disappears when ORFS is replaced by OFR for analysis, showing a monotonous OFR elevation from the 2-cell embryo (0.26) to the deoxygenated/oxygenated embryonic erythrocytes (0.29/0.32) and finally to the deoxygenated mature erythrocytes (0.35) (Fig. 4g). Because the high ORFS oxidant of the oxygenated embryonic erythrocytes is balanced by a high FAD antioxidant, the effect from cellular oxygenation to shift OFR is small in comparison to that from cell senescence, which elevates OFR (from 0.32 to 0.35) but not OFRS (from 0.034 to 0.022) (Fig. 4g).

Besides organismal development and cell senescence (combined into organismal aging), other endogenous stressors also elevated OFR across different cell types (Fig. 4g, Supplementary Fig. 5 and Fig. 6). At one organismal snapshot of a post-implantation mouse embryo, cell differentiation-accelerated cumulative oxidation was found from deoxygenated erythrocytes (OFR 0.29) to ocular lens cells (OFR 0.34) and further to brain neurons (OFR 0.49), reflecting cell type-dependent senescence. At another snapshot of a mature mouse after birth, the same accelerated cumulative oxidation was found from deoxygenated erythrocytes (OFR 0.35) to epithelial intestine cells (OFR 0.48) and further to epithelial kidney cells (OFR 0.50). Thus, the neurons experienced high senescence versus the intestine/kidney cells to reach a similar OFR prematurely. Beyond the mouse model, organismal aging was observed from a rabbit model showing elevated OFR from the 2-cell mammalian embryo baseline (OFR 0.26) to normal (control) epithelial kidney cells (OFR 0.49). These cells formed the reference for superimposed stressor of induced chronic disease (OFR 0.62) to the kidney cells (Fig. 5a) or the differentiation-accelerated cumulative oxidation (OFR 0.77) of intestine stromal cells likely from immune response to chronic bacterial infection (Fig. 3a, Supplementary Figs. 11-13). The latter is known for producing high ROS^51^. Collectively, rigorous tests using diverse endogenous stressors confirm the predictions from Implication III.

**Fig. 5.**
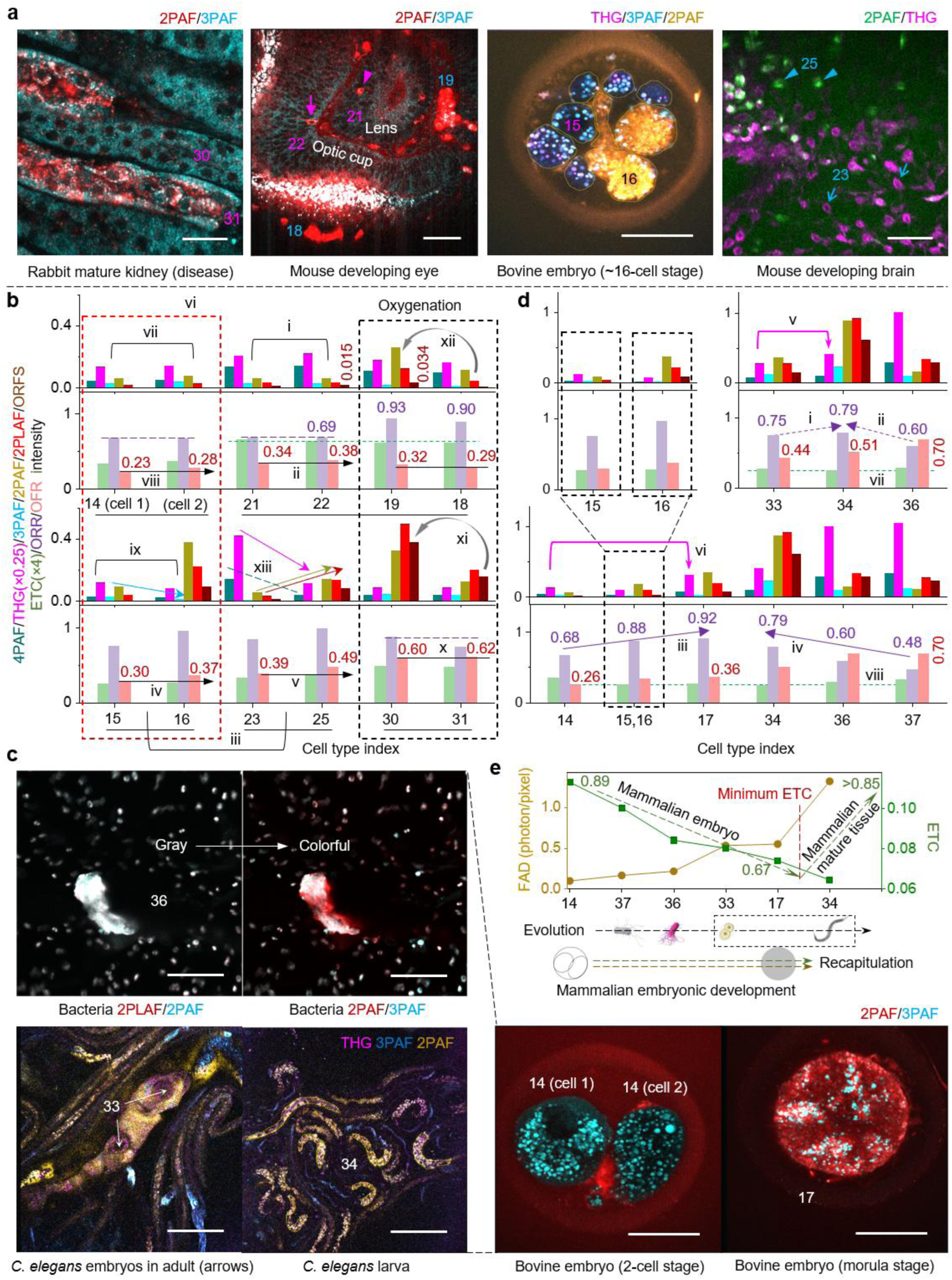
Single-cell oxidative stress related to cell differentiation and embryonic development. Scale bar, 50 µm; numbers in images specify cell types (cell type details in Supplementary Table 4). **a**, Samples with multiple cell types in one FOV under cell differentiation (15 vs 16 and 23 vs. 25) or after terminal differentiation (18 vs. 19 and 30 vs. 31). **b**, 9-parameter SOMI profiles showing limited differentiation potential of low-OFR versus high-OFR cell types (15 vs. 16, 23 vs. 25, and 21 vs. 22) and relatively constant ETC for different cell types in one FOV (underline of 2-4 indexed cell types) despite plausibly large differences in other parameters (colored arrows). **c**, Images that link mammalian embryonic development to non-mammalian cell types. Single-frame images from moving *C. elegans* worms are amenable for quantitative analysis without frame averaging (Supplementary Movie 7). **d**, Molecular recapitulation by both non-mammalian and mammalian embryonic development through ORR-revealed metabolic oxidation (i vs. ii and iii vs. iv). **e**, Molecular recapitulation by mammalian embryonic development through ETC-revealed tryptophan metabolism and FAD/NAD-dependent antioxidation in whole organisms.

The comparison of metabolic profile can be performed not only among cell types (Supplementary Table 5) but also among individual cells across arbitrary FOVs. One stromal cell (or fibroblast) in a mouse skin flap (Fig. 4f, Supplementary Fig. 14) at the same organismal snapshot of the kidney cells attained an identical OFR of 0.50, leading to age-matched senescence between cell types (Fig. 4g). Volumetric imaging of the developing eye containing the ocular lens cells revealed a few ‘mysterious’ cells inside the cavity of the ocular lens (Fig. 4e, Supplementary Movie 4), one of which attained a remarkably similar metabolic profile to the stromal cell (Fig. 4g, star). It is thus reasonable to assume that these prematurely aged cells (OFR ∼0.46), which would be difficult to visualize using traditional (2D) histology^52^, play a transient signaling role in early lens development in the context of ‘younger’ constituent cells of the ocular lens (OFR 0.34, Fig. 4g). In summary, our inter-FOV single-cell analysis supports the reported age mosaicism across various cell types in adult tissues^53^.

### Low OFR but not ORFS/ORR limits cell differentiation in embryonic development

Next, to test Implication IV and its predictions, we compared the constituent cells of the lens and hosting optic cup (Fig. 5a) with nearly identical 5-color SOMI profiles (Fig. 5b, i). However, the slightly lower OFR (but not ORR) of the former (0.34 vs. 0.38 in Fig. 5b, ii) limited its subsequent differentiation (into lens epithelial and fibre cells) versus the latter (into more diverse cell types including retina, iris, and ciliary body)^52^. Also, the differentiation into two sister cell types^54^ was strikingly similar in OFR-ORR-ETC profile between pre-implantation ∼16-cell stage (Supplementary Movie 5) and a post-implantation stage of mammalian embryonic development (Fig. 5a; Fig. 5b, iii). The latter revealed migratory oligodendrocyte progenitor cells along the vasculature of a developing mouse brain^55^ and myelination of adjacent neurons by a process of ‘phase change’ (Supplementary Fig. 15 and Movie 6). Just like the sister cell types giving rise to trophectoderm versus inner cell mass (Cell type 15 vs. 16, Fig. 5b), i.e. more abundant low-ORR versus less abundant high-ORR cells (6 vs 3 in Fig. 5a)^56^, a similar molecular machinery might produce the sister cell types of oligodendrocyte progenitor cells versus neurons from the progenitor of polydendrocytes^57^. As expected, the low OFR of trophectoderm (Fig. 5b, iv) limited its subsequent differentiation (into placenta) versus inner cell mass (into more diverse cell types of the fetus/body), and the low OFR of the oligodendrocyte progenitor cells (Fig. 5b, v) limited its subsequent differentiation (into oligodendrocytes) versus the neurons (into diverse cell types of brain neurons^58^). Moreover, the low OFR of the oxygenated embryonic erythrocytes versus optic cup cells (0.32 vs. 0.38 in Fig. 5b) limited cell differentiation of the former (with terminal differentiation) versus the latter. In contrast, the low ORFS or ORR of the optic cup cells versus oxygenated embryonic erythrocytes (0.015 vs. 0.034 or 0.69 vs. 0.93 in Fig. 5b) did not limit cell differentiation of the former versus the latter. These four independent scenarios echo the notion that cell differentiation is a response to oxidative stress^9,59^, providing that it is quantified by OFR rather than ORFS or ORR.

Beyond the above *in situ* embryonic scenarios, the same notion was supported by *in vitro* scenarios. For the four cell lines under study, the low OFR of two terminally differentiated immortal cell lines (0.25-0.26) limited their cell differentiation by reductive stress^2,8^, whereas the higher OFR of two stem cell lines (0.38-0.39) permitted further differentiation^9,59^ (Fig. 3b, iv; Supplementary Table 5). In contrast to the embryonic tissues and cell cultures, the role of OFR became more complicated in mature tissues. On one hand, the ultrahigh OFR (0.77) of the intestine stromal cells from a normal/control rabbit (Fig. 3b, v) supported the coexistence of at least four cell subtypes with distinct morphologies in one FOV (Supplementary Fig. 12), suggesting active cell differentiation under normal immune response. On the other hand, the high OFR (0.62) of terminally differentiated epithelial kidney cells from a disease-induced rabbit (Fig. 5a) would not drive further differentiation. Instead, it arose from combined organismal aging and chronic disease, highlighting the elevated OFR as a double-edged sword.

These observations raise a critical question why the baseline of the totipotent 2-cell embryo (OFR 0.23/0.28, Cell type 14) does not limit cell differentiation to generate the bifurcated lineages of trophectoderm (OFR 0.30, Cell type 15) versus inner cell mass (OFR 0.37, Cell type 16) at the subsequent ∼16-cell stage (Fig. 5b, vi). Despite a nearly identical 5-color SOMI profile between two totipotent cells (Fig. 5b, vii), a small heterogeneity in OFR (Fig. 5b, viii) but not ORR led to an amplified heterogeneity between trophectoderm and inner cell mass (Fig. 5b, iv) with highly different SOMI profiles (Fig. 5b, ix). Apparently, a mammal begins its life after the emergence of inner cell mass with high potential of cell differentiation (OFR) from the low-OFR totipotent cell type (Cell type 14), even though its sister cell type of trophectoderm largely inherits the SOMI profile and low OFR of the totipotent cell type to remain limited in cell differentiation (Fig. 5b, vi). It is thus reasonable that subtle and random fluctuations in gene expression among single (embryonic) stem cells in a multicellular microenvironment drive the differentiation and evolution of cell types^54^ through the elevated OFR that defines *oxidative stress*, in analogy with Darwin’s concept of small heritable variations among individual organisms of a population that drive the evolution of species through the environmental natural selection that defines *struggle for existence*^60^.

### Measured OFR and ORR are generally decorrelated across diverse metabolic contexts

Next, to test Implication V and its predictions, we plotted OFR versus ORR for all measured cell types across diverse metabolic contexts and obtained a completely decorrelated relation (Supplementary Fig. 9). This decorrelation is highly unusual because the yellow/orange-to-red/infrared AF long-wavelength shift (i.e. OFR) is expected to be somewhat correlated with the blue-to yellow/orange AF long-wavelength shift (i.e. ORR) (Fig. 1a). In comparison, OFR is weakly correlated with 2PAF/FAD and more strongly with 2PLAF/OFRS (Supplementary Fig. 9), consistent with the reported stress induction experiments (Supplementary Table 2). The general OFR-ORR decorrelation is supported by the coexistence of high-OFR low-ORR and low-OFR high-ORR cells in the same FOV (Fig. 3a, Supplementary Fig. 12). Also, the STS-induced apoptosis encounters an increased OFR but a decreased ORR (Fig. 3e, star). Moreover, the high OFR of intestinal bacteria (0.70) may be attributed to an adaptation to host intestine stromal/immune cells (OFR 0.77), despite a highly anaerobic metabolism at low ORR (Cell type 37 in Fig. 5b, Supplementary Fig. 5). This high-OFR (0.70) low-ORR (0.48) extreme contrasted sharply with the low-OFR (0.29) high-ORR (0.90) extreme of the deoxygenated embryonic erythrocytes (Cell type 18 in Fig. 5b).

The decorrelated OFR and ORR might decouple oxidative stress (OFR) from metabolic oxidation (ORR) and thus enable cells to vary ORR (for achieving specific metabolic functions) at constant OFR (without compromising antioxidant ability). Indeed, an elevated ORR in rabbit kidney cells from distal to proximal tubules^61^ (Fig. 5a, Supplementary Fig. 13) was observed at near constant OFR (Fig. 5b, x), which was due to increased 2PAF and 2PLAF at near constant 4PAF, THG, and 3PAF (Fig. 5b, xi). This effect was indicative of the cellular oxygenation^50^ because it was also observed from oxygenated versus deoxygenated embryonic erythrocytes (Fig. 5b, xii). The observed cellular oxygenation may explain why low-intensity physical exercise would not accelerate oxidative damage cumulation^62^. Specifically, the 5-µM BAM15 exposure (or low-intensity physical exercise) would persistently elevate ORR through heightened cellular respiration or oxygenation and thus suppress the OFR/ORFS spike (reverse acute oxidative damage) through persistently elevated FAD antioxidant, whereas the 10-µM BAM15 exposure (or high-intensity physical exercise) would cause irreversible acute oxidative damage (Fig. 4a,4b). Strikingly, single isolated constituent cells of developmental mouse lens and optic-cup were similarly ‘oxygenated’ (Fig. 5a, arrow and arrowhead; Supplementary Fig. 16). They were not apoptotic cells (Fig. 4c) or dividing cells (which would attain a lower ORR than neighboring cells)^63^ but might be residential stem cells that mimicked the cancer stem cells with high FAD antioxidant^35^. This ability to vary single-cell ORR at a near constant OFR appeared as a conservative trait observable also in the rabbit intestinal bacteria (Fig. 5c, arrow; Supplementary Fig. 13).

The OFR-ORR decorrelation was systemically observed in different whole organisms within one FOV. Because the metabolic rate of *C. elegans* would be insensitive to the oxygen level of culturing/imaging conditions^64^, its embryo-to-larva development revealed a robust developmental trend of increasing ORR (Fig. 5c; Fig. 5d, i). Individual *C. elegans* embryos (Cell type 33 in Fig. 5d) in the germline part of a freely moving adult (Supplementary Movie 7) can be segmented and analyzed (Supplementary Fig. 5). Assuming extant *C. elegans* mimicked the anaerobic metabolism of their triploblastic ancestors, extant intestinal bacteria under chemically maintained hypoxia^65^ should represent their prokaryotic ancestors under more anaerobic metabolism. Interestingly, the prokaryote-to-eukaryote evolution revealed an evolutionary trend of increasing ORR that mirrored the developmental trend (Fig. 5d, i and ii). Recurrently, this development-evolution parallel remained valid when three sequential stages of bovine embryonic development^66^ (Fig. 5a,5c) *recapitulated* the increasing organismal metabolic oxidation from two bacterial types to the *C. elegans* larva (Fig. 5d, iii and iv). Also, LD accumulation (elevated THG) occurred between the 2-cell stage and morula stage^66^, paralleling the development of *C. elegans* (Fig. 5d, v and vi). While the developmental trend of increasing OFR (Fig. 5d, i and iii) could be simply attributed to the organismal aging (and culturing-related nutritional challenge), a billion years of increasing geohistorical oxygenation and related biological adaption might result in the overall decorrelated ORR-OFR trends at a rather constant ETC (Fig. 5d, vii and viii).

### Active tryptophan metabolism and FAD-dependent antioxidation occur concurrently in whole organisms

Finally, we examined the role of ETC in the context of FAD-dependent antioxidation. For a given FOV with two different cell types, the inter-cell-type differences could be large for 3PAF, THG, 2PAF, and 2PLAF (e.g. colored arrows in Fig. 5b), indicating rather unequilibrated concentrations of NAD(P)H, LD, FAD, and ORFS. Remarkably, the inter-cell-type difference of ETC (but not necessarily 4PAF, see Fig. 5b, xiii) was small in one FOV (with underlined cell types, Fig. 5b) across diverse metabolic contexts, suggesting that ETC originated from free (rather than protein-bound) tryptophan equilibrated among cells and surrounding extracellular matrix. Thus, the early drop in ECT due to BAM15 exposure (Fig. 4b, ii) may be attributed to activated tryptophan metabolism in the kynurenine pathway for *de novo* NAD synthesis^17^, i.e. activated NAD-dependent antioxidation^67^. The concurrent ∼10-fold rise in 2PAF/FAD (Fig. 4a) indicated a plausible coupling between the NAD– and FAD-dependent antioxidation, likely due to the proportionality between FAD and NAD concentrations^14^. Consistently, the small (or negligible) elevation of 2PAF/FAD due to FCCP (or STS) exposure (Fig. 4a) was not accompanied by a drop in ETC (Fig. 4b, ii). As a result, the unusual coincidence of high 2PAF/FAD with low ETC (in Cell types 8, 12/13, 17, and 34) suggested a low level of tryptophan from *de novo* NAD biosynthesis to strengthen the FAD/NAD-dependent antioxidation (Fig. 3b, arrowheads). The extraordinary bypass of this antioxidation by STS would induce apoptosis despite the alterative NADPH-dependent antioxidation (Fig. 3b, iii), validating the potency of STS-related drugs in cancer therapy^43^. In contrast, the upregulated and expanded FAD/NAD-dependent antioxidation beyond mitochondria into the whole cytoplasm might explain why BAM15 is less toxic than FCCP in mitochondrial uncoupling^44^. In this sense, the FAD spikes widely observed by fluorometry from electrically stimulated neurons^68^ may function more as an antioxidative response to the electrical stimuli than a passive response of redox equilibrium.

In view of the dietary supplements that support both NAD– and FAD-dependent antioxidation (Supplementary Table 9), we revisited the organismal ORR evolution of non-mammalian primitive animals (bacteria and *C. elegans*) recapitulated by bovine embryonic development (Fig. 5d). Strikingly, the low organismal ETC of primitive animals (<0.082) was inherited by a mammalian embryo (0.067-0.089), which would develop into various mature tissues with a markedly higher cellular ETC (0.085-0.182; Fig. 3b, vi). The mammalian embryo began with a relatively high ETC at the 2-cell stage (0.089) and attained a minimum at the morula stage (0.067; Fig. 3b, vii) before reaching the high ETC of the mature tissues. To further understand this unusual minimum, we plotted cellular ETC and FAD against different whole organisms, which revealed the concurrence of monotonously increasing FAD with decreasing ETC (Fig. 5e). This result not only further validated the coupled NAD– and FAD-dependent antioxidation but also independently confirmed the observed molecular recapitulation from redox equilibrium (Fig. 5d) to tryptophan metabolism (Fig. 5e). The tryptophan metabolism of mammalian preimplantation embryos and primitive animals may emphasize the production of NAD for antioxidation, in contrast to that of mammalian mature tissues the synthesis of tryptophan-containing proteins^41^. In summary, the short-wavelength end of white AF connects tryptophan metabolism with the well-established NAD metabolism in organismal aging^67^, producing additional support for the antioxidant role of FAD (Fig. 1c).

## Discussions

Measuring oxidative stress by OFR may benefit the broad field of redox biology and medicine^1,5^. In comparison to specific ROSs and oxidative damages^11^, the oxidative stress of single organisms over different trajectories cannot be quantified by a snapshot under homeostasis^3^. It has thus been challenging to discriminate oxidative stress against the abundant noises of normal metabolisms that support redox equilibrium-signaling, bioenergetics, and biosynthesis^4,10^. The long-standing ambiguity to differentiate oxidative stress (elevated OFR) from metabolic oxidation (elevated ORR) may contribute to many failed antioxidant therapies (i.e. antioxidant paradox^51^) that targeted the latter rather than the former. With new capability to acquire the white AF, the concept of oxidative stress attains surprising clarity once its definition (OFR) is decoupled from the seemingly equivalent but quantitatively uncorrelated concept of metabolic oxidation (ORR), and other weakly correlated concepts of oxidative damage (2PLAF/ORFS) and 2PAF/FAD-dependent antioxidation (Supplementary Fig. 9) present in many homeodynamics-shifting stress experiments (Supplementary Table 2). Decoupled OFR-ORR-ORFS analysis demonstrates great potential to interpret otherwise intriguing oxidative phenomena across diverse stressors, species, cell types, and timescales. Evolutionarily, cell type is dictated more by OFR than ORR at one given instant and during sister differentiation^54^, offering cells the capability to vary ORR-visible metabolic functions without heightening various OFR-visible stresses. Due to the observed decorrelation between ORR and pregnancy^69^, limiting the OFR-defined oxidative stress for *in vitro* embryo production emerges as an attractive alternative to improve livestock or human assisted reproductive technology. Fundamentally, the rigorous testing of our FAD-ORFS hypothesis supports a general shift of redox biology and related aging research from homeostasis and equilibrium to homeodynamics and hormesis^8^, which demands different antioxidant strategies (Supplementary Tables 10, 11).

The evidence from this study suggests a path from acute oxidative stress to cumulative oxidative damage in the lifespan of a mammal. Pairing an ORFS level (ROS production for redox signaling) with a proportional FAD/NAD-dependent antioxidation (ROS scavenging) is harnessed by its constituent cells to mitigate the OFR-defined oxidative stress. In contrast to the more passive role of redox equilibrium and tryptophan metabolism in early embryonic development (i.e. recapitulation), an elevated OFR (oxidative stress) drives cell differentiation to generate diverse cell types and thus gain diverse functions. Although tryptophan metabolism supports the FAD/NAD-dependent antioxidation in preimplantation embryos, it switches from this antioxidation to the biosynthesis of tryptophan-containing proteins after implantation. For a young adult, an acute but small increase in OFRS does not necessarily accumulate oxidative damage (irreversible increase in OFR) if countered by an elevated FAD/NAD, even though a somewhat delayed response may cause a spike in OFRS, i.e. the harmlessness of small acute oxidative stress (e.g. from physical exercise). However, the FAD/NAD-dependent antioxidation deteriorates with aging^67^ to allow relentlessly elevated OFR for all differentiated cell types. This can cause intracellular precipitation of otherwise soluble ORFS to enrich in lysosomes^15^, leading to compartmentalized OFRS and FAD (Fig. 3d). Under cell type-dependent senescence, oxidative damages from insoluble ORFS emerge preferably in aged neurons and other vulnerable high-OFR cells, such as the stromal cells of plausible immune origin accumulated under chronic infection (Fig. 3a). The insoluble OFRS aggregates in these cells can be further converted into uniquely 2PLAF-visible *extracellular* deposits (Fig. 3a, star) and ultimately into large-scale disordered plaques (Fig. 3c, arrows) or ordered fibrils (Supplementary Fig. 17) responsible for heart failure and other chronic diseases^1^. Throughout this lifespan, the OFR-defined oxidative stress plays a double-edged role of driving cell differentiation for organismal development while accelerating cell senescence toward organismal aging and chronic diseases.

One major limitation of this study is the absence of independent biological validation and lack of statistical analysis to support the redefined oxidative stress by OFR and the underlining FAD-ORFS hypothesis (Fig. 1c). This limitation is associated with the unmet need for measuring oxidative stress^2^, which lacks a gold standard for validation^3^. Whether a ‘general oxidative status’ can be quantified independent of specific biomarkers and whether the concept of oxidative stress could be clinically useful have remained unknown^4,5^. We have strived to ease this limitation through rigorous methodologies. First, we limit the scope at the single cell level to avoid the complexities at the population level, e.g. the overall lack of equilibration and the spatial scale-dependent oxidative imbalance^10^, so that intercellular heterogeneities and cell subpopulations would not be obscured by grinding up samples. These heterogeneities and subpopulations are widely observed in ∼0.3-mm-sized FOVs (Fig. 5a) and indispensable for major analyses and conclusions. Second, our comprehensive testing of 5 established implications and related predictions from the classical definition of oxidative stress guarantees a high self-consistency for the OFR-based definition. The underlining FAD-ORFS hypothesis has been strongly validated by multiple independent lines of evidence. Third, even though large data collection and statistical analysis are absent, the samples have been selected to broadly represent embryogenesis, stem cell biology, development, aging, chronic diseases, neuroscience, and immune interaction involving gut microbes. Also, despite the proof-of-concept nature of this study, all image data have been acquired with routine calibration^21^ and analyzed with no biased exclusion, while replications have been frequently conducted to ensure reproducibility (Supplementary Tables 4,5). We have also refrained from complex postprocessing of raw data to ensure reliable interpretations, e.g. the most important metric of this study (OFR) is a dimensionless long-wavelength shift of raw white AF. Fourth, we have studied oxidative stress in intact samples under unperturbed physiology by noninvasive (nondestructive) real-time remote sensing, which not only avoids the sample preparation-induced oxidation or artifact under an oxygen-rich atmosphere but also tracks single-cell metabolism continuously. The temporal information from this sensing is critical to confirm the hypothesized causality between ORFS oxidant and FAD antioxidant (Fig. 4b, i), which would be difficult using a snapshot of spatial omics^6^.

To conclude, our measurement of oxidative stress reflects a rare attempt to address one long unmet need at biology-technology interface. Although the early biological findings from this measurement require independent validation and further refinement, the developed technology (SOMI) should readily empower the label-free OMI widely used by a community of investigators but largely limited to NAD(P)H and FAD imaging^22^. It becomes obvious from this study that the missed metabolic context of tryptophan, ORFS, and LD for single-cell ORR analysis would hinder a deep understanding of redox biology. Also, the typically slow FLIM (>10 s/frame)^14,17,29,48,69^ often incorporated in OMI has sacrificed an intrinsic ability of life itself, i.e. the antioxidant responses from living cells to sense oxidative stress via time-lapse phototoxicity. This ability has been recovered by SOMI at 0.33 s/frame (frame size: 1024×1024 pixels) without compromising FLIM (Supplementary Fig. 10). Although FLIM was underused in this study, preliminary imaging positions FLIM-incorporated SOMI as a leading technology in time-lapse label-free multiplex microscopy to fingerprint single-cell metabolism (Supplementary Fig. 18), complementing the time-lapse labeled multiplex microscopy that is prone to labeling-related artifacts and snapshot spatial omics that lacks temporal information (Supplementary Table 12). Within time-lapse label-free multiplex microscopy, our technology using AF contrast can rival alternative technologies using molecular vibration or absorption contrasts in molecular multiplexing but gain new capability to avoid imaging-induced artifact (i.e. phototoxicity) by the inline indicators of NAD(P)H and FAD (Fig. 2). These antioxidation-related coenzymes are more sensitive than the bulk biomolecules from molecular vibration/absorption imaging to sense and restrict phototoxicity in real time. Practically, the white AF informative of multiple molecular targets is acquired using a simple fixed-wavelength illumination, as opposed to imaging molecular vibration/absorption that often employs a tunable-wavelength illumination to visualize one molecular target at a time (which is prone to color co-registration artifact for dynamic samples^23^). By mitigating the critical tradeoff between multiplexing molecular signal content and inducing ROS with illumination, SOMI guarantees the authenticity of longitudinally tracked single-cell metabolic fingerprint dynamics without various known artifacts from sample preparation, labeling, illumination, and motion. It may therefore gain applicability in not only redox biology and medicine but also aging research, drug discovery, assisted reproductive technology, and real-time histology during surgery.

## Author contributions

H.T. conceived the idea. G.W., X.L., S.W., L.L., W.W., J.C., and H.T. designed the materials and methods. G.W., L.L., J.M., R.A.C.R., E.A., C.A.R., E.J.C., and D.J.M. prepared the samples for observational and experimental imaging. W.G. and H.T. built the microscope. W.G. and R.R.I. developed the data acquisition system for the microscope. X.L., S.W., S.L., J.S., J.E.S., A.S., W.W., and J.C. developed software and/or performed image processing. G.W., X.L., S.W., L.L., M.B.W., M.U.G., J.C., W.W., and H.T. analysed the results. H.T., G.W., and X.L. drafted the manuscript. S.W., L.L., J.C., W.W., and H.T. edited the manuscript with input from all authors.

## Acknowledgments

We thank Sixian You for collecting the imaging data of Fig. 1a and Stephen A. Boppart for his general assistance in this study. This work was supported by grants from the National Institutes of Health, U.S. Department of Health and Human Services (R01 HD116881, R01 CA241618), the National Natural Science Foundation of China (Grant No. 82572282), and the Natural Science Foundation of Fujian Province (Grant Nos. 2024J02013). J.E.S. was supported in part by NIH/NIBIB (T32EB019944).

## Data and materials availability

All data are available in the main text or the supplementary materials.

## Supplementary materials

Supplementary Text

Materials and Methods

Supplementary Tables 1-12

Supplementary Figures 1-18

Supplementary Movies 1-7

## Supplementary Text

### Single-cell molecular quantification by photon counts and optional multicolor crosstalk compensation

Our imaging system with biological white autofluorescence generation faces a challenge to quantify the fluorophores in the minimum model of animal cell with highly overlapped emission spectra (Fig. 1a). To overcome this challenge, we calibrated 4PAF detection using 50 mM tryptophan solution in HEPES, 3PAF detection using 10 mM NADH solution in HEPES, and 2PAF detection using 50 mM FAD solution in HEPES. These solutions were prepared using tryptophan (≥98.0% HPLC, Sigma), NADH (Grade I, Sigma) and FAD (94% dry wt., Thermo Scientific) dissolved in a 1 M HEPES buffer with stabilized pH. To calibrate SHG detection with no spectral overlapping with other colors, any solution of an arbitrary fluorophore could be used if sufficient signal would be generated in the detection color (channel) of SHG. We prepared acridine orange dissolved in sterile water at 1 mg/mL for this purpose. Also, to calibrate THG detection with no spectral overlapping with other colors, we used the interface of a coverslip^21^. Finally, to calibrate 2PLAF detection, we prepared titanyl phthalocyanine dissolved in DMSO at 0.01 mg/mL to mimic an ORFS solution because ORFS remains poorly characterized and commercially unavailable.

Using previously reported procedure^21^, we conducted power-dependent ‘imaging’ experiments on the prepared solutions and coverslip across the six colors by an excitation that would be standardized for biological imaging. These experiments not only established the linear relation between the arbitrary intensity value of a pixel and the effectively detected photons in that pixel within each color but also revealed the crosstalk across colors by a 6×6 photon crosstalk matrix (Supplementary Fig. 1, bottom). For the 6-color SOMI images (1024×1024 pixels) collected from a biological sample, the raw intensity image of each color was converted into a photon-count image (unit: photon/pulse) using the established (calibrated) relation for that color at the same photomultiplier gain (Supplementary Fig. 1, middle). Then, some (2-72) discernable single cells or cell clusters were manually segmented in the 6-color photon-count images. Finally, the SOMI intensity profiles of segmented single cells (or cell clusters) averaged over the corresponding pixels were obtained after a background subtraction (Supplementary Table 5). Specifically, the background of the culture medium in the empty space among the segmented cells was subtracted for 2D cell culture samples while the background with blocked illumination was subtracted for all 3D (tissue) samples. We note that the demonstrated photon-resolved analog detection has a much higher dynamic range (4 photons/pulse in Supplementary Table 5) than the photon counting of SLAM microscopy often used in fluorescence lifetime imaging microscopy (FLIM), which is typically limited to <0.2 photon/pulse to avoid detection artifacts.

As to the crosstalk compensation, the photon crosstalk matrix (Fig. S1) was normalized by the total applied load in each color to derive the transfer matrix K:

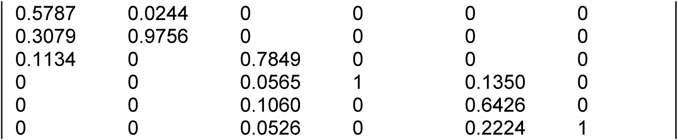

Applying the inverse of K (K^-1^) to the 6-color SOMI photon-count profile of each cell type from the corresponding segmented cells (Supplementary Table 5), we obtained the crosstalk-compensated 6-color SOMI photon profiles for all cell types (Fig. 3b). It should be noted that this crosstalk compensation is imperfect due to the oversimplification of the 6-metabolite minimum model of animal cell and the uncertainty of ORFS as a single chemical species. However, the robustness of dimensionless metrics (ORR, OFR, and ETC) against this compensation can be demonstrated (Fig. 3b, Supplementary Fig. 9).

### Fluorescence lifetime imaging microscopy compatible with gentle white autofluorescence generation

The lack of FLIM capability critical for general fluorescence imaging presents another challenge that may have contributed to the low popularity of simultaneous label-free multi-biomolecule imaging. Due to the high dynamic range of SOMI in gentle biological imaging, conventional photon counting of FLIM with low dynamic range (<0.2 photon/pulse, typically) cannot be used. To recover this capability, time-resolved photon counts were determined using computational photon counting, which provides single-photon accuracy for signals with high dynamic range^21^. The output of three analog output photomultipliers for 4PAF, 3PAF, and 2PAF was optionally amplified with a high-speed transimpedance amplifier (C5594, Hamamatsu) and digitized at 2 GS/s with a high-speed digitizer (ATS9373, AlazarTech). Digitized values were saved, and photon-counting and lifetime information was computed in post-processing using custom Matlab scripts (Mathworks). FLIM for the 2PAF and 3PAF colors were previously validated using NADH, FAD, and other standard dyes^21^. To calibrate computational photon counting for 4PAF, tryptophan solutions from 0 to 50 mM were examined and a single-photon peak threshold was determined based on the peak height histogram to ensure a linear relationship between intensity and concentration over this range. After computational photon counting, mean fluorescence lifetime and phasor components *g* and *s* were determined by phasor analysis (Supplementary Fig. 18). For single-cell quantification, all fluorescence decays within a segmented cell were summed together, and one mean fluorescence lifetime was estimated from the total decay, along with one *g* and one *s* value.

## Materials and Methods

### Cell culture

Adherent Syrian golden hamster kidney fibroblast cells BHK-21 (clone 13, ATCC CCL-10) were cultured in phenol red-free Eagle’s Minimum Essential Medium (EMEM) supplemented with 10% FBS, 1% penicillin-streptomycin-amphotericin B (PSA), and 2.5 mM L-Glutamine at 37°C under 5% CO_2_, and atmospheric O_2_ conditions. Before imaging, 1 mL of trypsinized cells was resuspended in 1 mL of 1× TrypLE™ Select Enzyme cell dissociation reagent (TFS, Cat #12563029). The cells were plated on poly-D-lysine coated 35-mm diameter glass-bottom imaging dishes and maintained inside a humidified incubator with 5% CO_2_ and 21% O_2_ conditions at 37°C. The incubation time varied between 1-6 hours while the culture media might be supplemented with specific drugs at µM-level concentrations (Supplementary Table 4). The cells were imaged within 10 min of being taken out of the incubator.

Secondary cultures of NE-4C mouse neural stem cells (ATCC CRL-2925) were grown on treated BioLite T75 cell culture flasks (ThermoFisher; 12-556-010) in EMEM supplemented with 10% fetal bovine serum (FBS, 16140071, Thermo Fisher Scientific, Waltham, MA, USA), 1 % Penicillin/Streptomycin (10378016, Thermo Fisher Scientific) and a final concentration of 4 µM L-Glutamine (10009CV, Corning, Corning, NY, USA). Once 70 % confluent, cells were trypsanized, replated at a 1:10 ratio on the T75 flasks for continued growth, and a subset were plated on a 35-mm glass-bottom imaging dish coated with poly-L-lysine, and grown in supplemented EMEM for 30 hours in an incubator at 37 °C with 95% air and 5% CO_2_. Differentiated cultures were incubated with 1 µM retinoic acid for 7 days to promote differentiation into neurons. Media was replaced every 2-3 days. Imaging was performed after 7 days of incubation in differentiated cultures at room temperature within 10 min of being taken out of the incubator.

Human breast cancer cells MCF7 (ATCC HTB-22) were maintained in EMEM (Sigma-Aldrich) supplemented with 10% FBS (Corning), 5 μg/mL insulin and 1% penicillin streptomycin antibiotic, and grown in an incubator at 37 °C with 5% CO_2_. One day prior to imaging, cells were plated on poly-D-lysine coated 35-mm diameter glass-bottom imaging dishes and incubated overnight in 2 mL of supplemented EMEM media to adhere to the glass-bottom imaging dishes. The cells were imaged at room temperature within 10 min of being taken out of the incubator. Pig adipose-derived stem cells were isolated and cultured according to a special protocol. Subcutaneous back fat and bone marrow were acquired from castrated Yorkshire crossbred male pigs, at approximately 6 months of age, under protocols approved by the University of Illinois Institutional Animal Care and Use Committee (IACUC #04296). Pigs were euthanized at the University of Illinois Meat Science Laboratory abattoir. The skin overlying the loin area was shaved to remove the hair and scrubbed three times using Betadine® solution (Povidoneiodine, 10% – Purdue Products L.P., Cranbury, NJ), and three times with 70% ethanol to avoid contamination of the sample. A square of subcutaneous back fat (∼100 cm^2^) was then excised from the sanitized area from each pig, placed in a sterile plastic bag, transported to the laboratory on ice and placed at 4°C until cell harvest (<1 hr). The subcutaneous fat was dissected from the skin with a sterile scalpel. All the surfaces of the fat that were originally exposed at tissue harvest were also trimmed off with a sterile scalpel blade, so the only sterile fat was processed for cell isolation. Strips of sterile fat were washed twice in Dulbecco’s Phosphate Buffer Saline (DPBS, Sigma Aldrich D5773, St. Louis, MO) containing 1% Penicillin G-Streptomycin (Sigma P3539) and 5.0 mg/L of Amphotericin B (Sigma A9528). After washing, tissue was minced with scalpel blades and then digested with 0.075% collagenase type I-A (Sigma C2674) in DPBS, in a 50 ml conical tube (Corning, NY) (v/v – tissue/collagenase), in the incubator at 37°C for 90 min. The conical tubes, containing fat and collagenase, were vigorously shaken every 10 to 15 min to ensure a uniform digestion. After digestion, tubes were centrifuged at 200×g for 10 min at room temperature. The buoyant cell fraction and supernatant were discarded, and 2 mL of red blood cell lysis buffer (Sigma R7757) was added to the pellet and gently mixed for 2 min. Subsequently, 20 mL of DPBS were added to the tubes and were centrifuged at 200×g for 5 min at room temperature, to obtain a cell pellet that was then re-suspended in culture medium. The culture medium used was high glucose Dulbecco’s Modified Eagle’s Medium (DMEM, Sigma D5648), supplemented with 10% Fetal Bovine Serum (FBS, BenchMark™, Gemini Bio –Products, West Sacramento, CA), plus 1% Penicillin G-Streptomycin and 5.0 mg/L of Amphotericin B. Cells were counted using an hemocytometer, plated in 75 cm^2^ Corning cell culture flasks at 7.5×10^5^ cells in 15 mL of culture medium, and incubated at 39°C and 5% CO_2_ in 100% humidified air. Medium was changed every other day until the initial cell culture passage. Passage-0 cells reached confluence at approximately day 10 of culture. To keep the cells at a sufficiently low density to stimulate further growth, the initial cell cultures were washed using DPBS and harvested by digestion with 0.25% Trypsin (Sigma T4799) – 0.04% EDTA (Sigma E6753) for 3 min. Trypsin was then inactivated by adding an equivalent volume of culture medium and the cells were centrifuged at 200×g for 5 min at room temperature. Cells were resuspended in culture medium for plating in 75 cm^2^ cell culture flasks at a density of approximately 7.5×10^5^ cells/75 cm^2^. These passage-1 cells were 80% confluent after 4 days. Cells were trypsinized, as described above, and frozen at 3×10^6^ cells per 1.2 mL in cryogenic vials (Nalgene® Labware, Rochester, NY). Freezing medium consisted of 75% DMEM supplemented with 15% FBS and 10% dimethyl sulfoxide (DMSO, Sigma D2650). Vials were placed in Nalgene Cryo 1°C Freezing containers (Nalgene® Labware) and placed in a –80°C freezer. On the following day, cells were transferred to liquid nitrogen and stored. Finally, cells were resuspended in culture medium for plating in 75 cm^2^ cell culture flasks at a density of approximately 7.5×10^5^ cells/75 cm^2^, plated on poly-D-lysine coated 35 mm diameter glass-bottom imaging dishes in 2 mL of media, and incubated at 39°C and 5% CO_2_ in 100% humidified air. The cells were imaged at room temperature within 10 min of being taken out of the incubator.

### Whole organism

All reagents of media for bovine preimplantation embryos were purchased from Sigma-Aldrich (St. Louis, MO, USA) to obtain the *in vitro* maturation (IVM) medium H-IVM (Cat# 1.04.020, StrobechMedia, Copenhagen, Denmark), the *in vitro* fertilization (IVF) medium (Cat# 1.06.020, StrobechMedia, Copenhagen, Denmark), and the *in vitro* culture (IVC) medium (Cat# 1.07.020, StrobechMedia, Copenhagen, Denmark). The mineral oil was Stroebech Oil (Cat# 2.08.050, peroxide tested, pre-washed oil, StrobechMedia, Copenhagen, Denmark,). The wash solution was Wash Medium containing HEPES (Cat# 1.02.020, StrobechMedia, Copenhagen, Denmark). The immature oocytes were aspirated from bovine ovaries obtained from a local abattoir (JBS Beef Production Facility, Green Bay, WI). Oocytes were placed into 750µl H-IVM medium and allowed to mature for 21-24 hours at 38.8 °C. Embryos were produced in multiple steps. First, *in vitro* matured COCs were washed, transferred into 500 µl drops of IVF medium and placed in the incubator at 38.8°C in 5% CO_2_ in air. The sperm samples were then processed via Bovipure discontinuous gradient (45–90%) (Nidacon Laboratories AB, Göthenborg, Sweden). After processing, the sperm pellets were diluted with IVF medium and added to the fertilization drops at the concentration of 2 × 10^6^ sperm/mL (final volume 40µl). Gametes were co-incubated for 18–20 h at 38.8 °C in 5% CO_2_ in air, after which presumptive zygotes were vortexed to remove cumulus cells in Wash medium and then washed once in the same medium and once in the IVC medium. Presumptive zygotes were placed in 500 µl drops of IVC covered with 400µl of mineral oil, where they were incubated in a humidified mixture of 5% CO_2_, 6% O_2_, and 89% N_2_, at 38.8 °C (Day 1). At Day 2 of culture (48 hours from the beginning of the culture), zygotes were evaluated for cleavage and cleavage rate was calculated. The embryos were placed in a freshly equilibrated IVC for an additional 7 days of culture. On different days of culture, embryos at 2.5-cell, ∼16-cell, and morula stage were removed for imaging. The embryos were maintained under the conditions of 5% CO_2_, 6% O_2_, and 89% N_2_, at 38.8 °C. At the end of imaging, the embryos were returned to the IVF laboratory, washed in fresh, equilibrated IVC medium and returned to the incubator to culture.

In addition to the bovine embryos, whole-organism imaging was conducted on vital young and matured worms of *C. elegans* obtained from Carolina Biological Supply Company. After additional growth of 2–4 days for the obtained worms growing on agar plate seeded with *E. coli*, a small portion of agar plate was cut and placed in a 35-mm dish for imaging at the room temperature.

### Animal tissue

All animal procedures were conducted in compliance with the Guide for Care and Use of Laboratory Animals of the National Institutes of Health and approved by the Institutional Animal Care and Use Committee at the University of Illinois at Urbana-Champaign.

Organotypic rat brain tissue slice culture was selected for imaging. Brains of 4-week Long-Evans rats from our inbred colony (LE/BluGill) were removed and immersed in ice-cold slicing media (93 mM N-Methyl-D-glucamine, 2.5 mM KCl, 1.2 mM NaH_2_PO_4_, 30 mM NaHCO_3_, 20 mM HEPES, 25 mM glucose, 2 mM Thiourea, 3 mM Sodium pyruvate, 10 mM MgSO_4_, 0.5 mM CalCl_2_, pH 7.4) bubbled with CO_2_. Coronal slices (400 mm) containing the medial suprachiasmatic nucleus (SCN) were sectioned by vibrotome (Leica VT1000S). The slices were blocked to reduce the slice to the SCN and minor surrounding hypothalamic tissue. Slices were transferred to tissue culture inserts (0.4 µm; Millicell-CM, Millipore) contained within 35-mm tissue culture dishes. The dishes were immersed in 1 ml of organotypic media (DMEM without sodium pyruvate supplemented with 10 mM HEPES, GS21 (1:50, GlobalStem), Penicillin-Streptomycin (1:100, ThermoFisher Scientific) and 1 mM L-glutamine). Cultures were kept at 37 °C in 5 % CO_2_ and media were exchanged every other day. Brain slices were kept in culture for <1 week. The brain slices were removed from the incubator for imaging at room temperature.

*Ex vivo* rabbit tissue samples of heart, kidney, and intestine were obtained from one ∼3-month-old 2.8 kg laboratory female New Zealand white albino rabbit (Oryctolagus cuniculus, Charles River Laboratories, Wilmington, MA) bearing subcutaneous rabbit mammary tumors within 15 minutes post-mortem. Another rabbit without the mammary tumors was used as normal control. All animals were donated for organ harvest without prior knowledge about metastatic tumor progression. The excised samples were immediately submerged in sterile Ca^2^+/Mg^2^+-free 0.1 μm filter-sterilized PBS (pH 7.0 – 7.2) and underwent three PBS changes to remove blood. Axial and sagittal slices of each organ were manually prepared in sterile tissue culture dishes placed on ice. The slices were then transferred onto uncoated 35 mm imaging dishes with No. 0 coverslips and a glass diameter of 20 mm (MatTek, #P35G0-20-C), and incubated in 500 μL of FluoroBrightTM DMEM (TFS, #A1896701) supplemented with 10% FBS, 1% PSA, and 4 mM L-Glutamine solutions. The imaging was conducted at room temperature. Bacteria were found along with stromal/immune cells in some intestine samples (Fig. 2a, Supplementary Fig. 2 and Fig. 11).

*Ex vivo* mouse tissue samples of kidney and intestine were obtained from ∼8-week-old mice (C57BL/6J, Jackson Laboratory). Healthy mice were euthanized with CO_2_ asphyxiation. Tissue samples were then surgically resected and placed in an imaging dish with a clear cover-glass bottom containing approximately 100 µL of freshly prepared phosphate-buffered saline. The dishes were placed on ice and the tissues were imaged at room temperature within 2 hours of extraction. Bacteria were found by imaging along with extracellular matrix in an intestine sample (Supplementary Fig. 5).

*Ex vivo* embryonic mouse samples of brain, eye, and yolk sac were obtained from post-implantation mouse embryos. Female and male mice were group housed throughout a breeding experiment. A male and a female mouse were placed together in a cage for breeding towards the end of the day. The next morning the female was checked for the presence of a vaginal plug indicative of the occurrence of mating. If a plug was present, the female was assumed pregnant while the next day was denoted as E1. If no vaginal plug was seen, the female was checked again the next morning and every morning after until a plug was seen. All pregnancies were terminated after E8 but before E18. Under anesthesia, the females were first euthanized by CO_2_ inhalation followed by cervical dislocation and confirmed by thoracotomy. The embryos were then harvested and placed on 35-mm diameter glass-bottom dishes to image intact developing eye and yolk sac. One E13 embryo (13 days post-conception) was cut in the head area to expose a brain section for imaging (Fig. 5a). All embryonic samples were imaged at room temperature within 2 hours of extraction.

*In vivo* (or intravital) imaging was conducted on the skin flap of an 8-week-old C57BL/6J mouse (Fig. 4f) and the mammary tissue of a female Wistar-Furth rat (Fig. 1a, bottom). First, under 3% isoflurane anesthesia, hair was removed in a 1-cm^2^ region in the dorsal caudal region of the mouse along the midline (or in a leg area of the rat near the mammary tissue). Then, incision was performed to externalize a skin flap (or the mammary tissue), which was subsequently placed on a large coverslip for imaging. During the imaging, the mouse (or rat) was under anesthesia via nosecone delivery of 1% isoflurane-O_2_ gas mixture at a flow rate of 1 L/min. Also, a heating blanket was placed on the mouse (or the rat) to maintain the physiological temperature. Respiration rate was monitored throughout the imaging session by observing the imaging artefacts from breathing. Finally, the mouse (or rat) was euthanized under deep sedation after the imaging, which was limited to 2 hours from the onset of anesthesia.

### Plant tissue

A leaf stalk portion of mimosa pudica was collected in natural environments adjacent to our laboratory. An area approximately 1-cm in diameter was cut and placed in a 35-mm diameter glass-bottom imaging dish and pressed lightly to prevent movement. Imaging was conducted at room temperature within 2 hours of sample collection.

### Imaging system

Our SOMI synergistically integrated three advanced features despite the apparent similarity to the reported SLAM microscopy in hardware, software, and operation (Supplementary Table 3). First, a fiber supercontinuum laser with long-term (>2000 hours) stability was employed as the high-peak-power excitation source^28^. Second, a laser scanning method of one pulse per diffraction-limited spot (pixel) at a high pixel rate (5 MHz) was adopted to relax linear absorption-mediated triplet and thus avoid the earliest onset of phototoxicity^19^. Third, a daily calibration method, i.e. pixelation with concentration-encoded effective photons, was employed for standardized and reproducible imaging over 1 year to collect reliable data^21^.

Optically, the pulses from the supercontinuum laser were first filtered by a pulse shaper, then raster scanned by a resonant mirror (10×10 mm^2^ in size) and an orthogonally oriented galvanometer mirror in a telecentric 4f lens configuration and finally focused by a microscope objective with up to ∼30 mW average power on sample. The incident power might be adjusted beyond the standard condition (15 mW at constant imaging depth of 10-50 µm to collect Supplementary Table 5) by a neutral density filter to accommodate the needs for animal and plant samples at different imaging depths (Supplementary Table 3), while the incident pulse width was compressed to near-transform-limited value (∼60 fs, FWHM) by the pulse shaper. Average incident power at the sample plane was measured by a microscope slide power meter (S175C, Thorlabs).

### Data acquisition and processing

All colors were synchronized to the laser clock to ensure exactly one-pulse-per-pixel on sample and for accurate detection in FLIM. This was achieved by clock synchronization to high-speed digitizers^21^. The data for the 4PAF, THG, SHG, and 2PLAF colors were acquired at 125 MHz using a 4-channel digitizer (ATS9440, AlazarTech Inc). The data for the 3PAF and 2PAF colors were acquired at 2 GHz using a 2-channel digitizer (ATS9373, AlazarTech). The two digitizers and the data acquisition unit (DAQ: PCIe 6353, NI) could be synchronized via phase-locked loop to an external 10-MHz signal. This was derived by dividing the clock of the source laser (Satsuma, Amplitude Systemes) at 40 MHz to 10 MHz using a frequency divider (PRL-260BNT, Pulse Research Lab) and distributed by a fanout line driver (PRL-414B, Pulse Research Lab). The DAQ was used to generate the synchronization signal to the resonant galvo mirror at its peak, the amplitude and phase signals for the resonant galvo control, the frame clocks, the line clocks, shutter control, and analog output signals for the slow-axis galvanometer mirror; each of which were synchronized to the laser. The line clocks and frame clocks were also used to time and trigger the acquisition and buffering of the two digitizers.

Each pixel consisted of the period for a single laser pulse, which corresponded to 25 samples for the 4 channels at 125 MHz and 400 samples for the 2 channels at 2 GHz. Rather than saving all these points, a phase-locked window in time, corresponding to –10 to 30 ns with respect to the instant excitation, was implemented. To build the resulting images, the area under this window was extracted as the sum of the photocurrents in this region. This enabled noise reduction by rejecting photons with low probability of originating from the excitation laser (outside the window). For the 2 channels sampled at 2-GHz, the trace across these 40-ns were also saved for FLIM. All these processing steps were performed on a graphical processing unit (GPU: GeForce RTX 2080, NVIDIA Corp) using custom C++-based programs written using the CUDA libraries. A custom LabVIEW program with C-based wrappers for digitizer acquisition and GPU-processing included as dynamic linked libraries were used in an interactive interface capable for real-time searching of a region of interest. Our design supported a maximal frame (1024×1024 pixels) rate of 3 Hz by bidirectional resonant scanning but was limited to ∼1.7 Hz for sustained long-term imaging due to the large amount of data and limits of PCIe transfer speeds.

### Imaging operation

Volumetric SOMI was enabled by a motorized sample stage (Supplementary Movies 4,5). Without moving the stage, time-lapse imaging of dynamic phenomenon or frame-averaged imaging of static samples were conducted in a constant field-of-view. Kinetic *in vitro* imaging assay was performed under time-lapse SOMI of 200-frame period at the center of a 35-mm diameter glass-bottom imaging culture dish with 2 mL culture media of live BHK-21 cells (Supplementary Movie 3). During imaging near the 50-frame timepoint, 0.1 mL of preprepared concentrated solution of a drug (BAM15/FCCP/STS) was injected in ∼1 s by a mounted pipette into the center of the dish, attaining an ending or equilibrium concentration of 1-20 µM (Supplementary Fig. 10 and Table 7).

### Cell segmentation

Manual single-cell segmentation was performed based on composite THG/3PAF/SHG/2PAF images using ImageJ, while rather arbitrary colorizations were customized for different observers to better visualize the cells (Supplementary Fig. 5 and Fig. 6). The additional colors of 4PAF and 2PLAF were not used due to their correlation with THG and 2PAF, respectively (Fig. 3b). For *in situ* cells or whole *C. elegans* organisms with unidentifiable cell boundaries, cell clusters rather than single cells were segmented (Supplementary Table 5). The same segmentation mask was applied to each color of 6-color SOMI images to quantify cellular metabolism.

**Supplementary Table 1.** Paralleled definition of two cellular metabolic metrics.

|  | **Oxidation-reduction ratio (ORR)** | **ORFS-to-FAD ratio (OFR)** |
|---|---|---|
| Single-cell metabolic target | Metabolic oxidation (under redox equilibrium) | Oxidative stress |
| Normalized autofluorescence measurement | FAD/[FAD+NAD(P)H] | ORFS/(ORFS+FAD) |
| Simplification under single band two-photon excitation without crosstalk compensation | Blue-to-green autofluorescence long-wavelength shift at ~780 nm excitation | Green-to-red autofluorescence long-wavelength shift at ~920 nm excitation |
| Further simplification with one common multiphoton excitation (this study) | Blue-to-yellow autofluorescence long-wavelength shift at ~1110 nm excitation | Yellow-to-red autofluorescence long-wavelength shift at ~1110 nm excitation |
| Dual roles of FAD | Oxidized element of FAD/FADH<sub>2</sub> redox couple in cellular bioenergetics | Surrogate metric to reflect overall ROS scavenging rate |
| Distinct aspect | NAD(P)H as reduced element of NAD(P)/NAD(P)H redox couple in bioenergetics | ORFS as surrogate metric to reflect overall ROS production rate |
| Physiological features | Homeostasis (surrogate of [NAD]/[NADH]), homeodynamics (surrogate of oxygenation rate) | Homeodynamics (ROS production and scavenging rates), hormesis (labile oxidative damage) |

**Supplementary Table 2.** Independently increased ORFS and FAD fluorescence in homeodynamics-shifting experiments.

| **Increased ORFS autofluorescence as an apparent biomarker of oxidative stress\*** |  |  |
| [Reference]<br>Detection and excitation (nm) | Sample (stressor, timescale) | Key observation |
|---|---|---|
| [*Aging* 8:889-98, 2016]<br>610/70@540/35 | *C. elegans* (aging, days) | Red autofluorescence, not blue/green autofluorescence, is a biomarker of aging |
| [Ref. 16]<br>660–720@640 | Human keratinocytes (UV irradiation 1-20 s; H<sub>2</sub>O<sub>2</sub> 1-mM, 19-hr) | Oxidation products of peptide aggregates can cause increased red autofluorescence |
| [*Antioxidants* 12:1011, 2023]<br>>671@671 | Human forearm skin (cigarette smoke 5-min) | Cigarette smoke induces red and near infrared autofluorescence by oxidizing skin surface lipids |
| [Ref. 29]<br>604–679@1120 | Human breast cancer cells (H<sub>2</sub>O<sub>2</sub>, cisplatin, thapsigargin, 2-72h) | Red autofluorescence in lysosome indicative of necrosis and apoptosis, and cell senescence |
| [*Nat Biomed Eng* 4:801, 2020]<br>>850@808 | Cells/**macrophages** of mice (CCl4-induced liver fibrosis and high-fat diet-induced non-alcoholic fatty liver disease, weeks) | Chronic liver disease is associated with increased near-infrared autofluorescence of lipofuscin or ceroid, and can be monitored non-invasively |
| [Ref. 39]<br>643-713@638 | Human coronary artery (atherosclerosis, years), human **macrophages** *in vitro* (oxidized low-density lipoprotein, days) | Increased red autofluorescence from ceroid (lipofuscin) under oxidized lipid-induced oxidative stress can be suppressed by antioxidants |
| [*Nat Commun*. 14:7060, 2023]<br>629/62@561 | Mouse **macrophages**/microglia (active immune response and/or aging, 2-60 days) | Red autofluorescence begins to increase within (lysosome) or outside microglia in 8-week-old mice |
| [*Theranostics* 13:3550, 2023]<br>604–679@1040 | Mouse **macrophages** (high-fat diet, months) | Bright red autofluorescence marks the location of macrophages |
| **Increased FAD autofluorescence as an apparent biomarker of oxidative stress\*** |  |  |
| [Reference]<br>Detection @ excitation (nm) | Sample (stressor, timescale) | Key observation |
| [*PLoS One*. 7:e32062, 2012]<br>515-545@488nm | Mouse blood cells and mitochondria-free cell lines (X-ray ionizing radiation, ~2-min) | Simultaneously increased FAD and NAD(P)H fluorescence intensities after the radiation |
| [Ref. 35]<br>530/40@488nm | Diverse epithelial cancer stem cells (chemotherapy by gemcitabine, 12-day; 2,4-dinitrophenol, oligomycin, rotenone, 72-hr) | Intracellular FAD autofluorescence from cytoplasmic vesicles increases after a stress period despite a decrease in FAD autofluorescence within this period, and is a biomarker for epithelial cancer stem cells |
| [*Pflugers Arch*. 469:1631, 2017]<br>>515@470-490 | Mouse brain slices (a lower temperature than physiological temperature of 37°C, 30-min) | Increased FAD fluorescence (with decreased NAD(P)H fluorescence showing metabolic oxidation) |
| [*Sci Rep*. 8:12088, 2018]<br>530/30@488nm | *E. coli* (ampicillin, 2-hr), yeast and human cells (sodium hypochlorite, 1-hr) | Increased expression of genes encoding flavoproteins for bioenergetics and ROS detoxification |
| [*Sci Rep*. 10:19084, 2020]<br>525/50@488nm | Human mesenchymal stromal cells (number of passages in culturing, days) | FAD fluorescence links to multiple senescence-related markers but not telomere length (aging) |
| [*Sci Rep*. 11:22171, 2021]<br>550/49@880nm | Keratinocytes in reconstructed human skin (radiation UVA1 40J/cm<sup>2</sup>, 2-hr) | FAD fluorescence lifetime and intensity indicative of long UVA–induced metabolic stress |
| [Ref. 36]<br>505-550@454 | Primary co-culture of neurons and astrocytes, and human skin fibroblasts (senescence from cell divisions, days) | High FAD autofluorescence indicates pathology preceding cell death but is not directly associated with apoptosis and necrosis |
| [*Proc Natl Acad Sci USA*. 121:e2315043121, 2024]<br>511-651@780 | *In vitro* produced mouse embryos (nutrient deficiency of pyruvate/lactate/glucose, days); collected oocytes (aging, days) | Increased FAD fluorescence for *in vitro* embryos cultured in nutrient-deficient media and for *in vitro* oocytes with natural and induced aging |
| **Increased ORFS/FAD autofluorescence as an apparent biomarker of oxidative stress\*** |  |  |
| [Reference]<br>Detection @ excitation (nm) | Sample (stressor, timescale) | Key observation |
| [*Biosci Rep*. 2:561, 1982]<br>>480@351nm | Human diploid fibroblasts (cell culture serial passage, days) | Autofluorescence increases exponentially with serial passage number |

\*We have not found in literature a homeodynamics-shifting stress experiment showing a disease in ORFS or FAD fluorescence.

**Supplementary Table 3.** Hardware and imaging conditions in two multiphoton microscopy setups (300 × 300 μm^2^).

|  | **Simultaneous label-free autofluorescence multi-harmonic (SLAM) microscopy** (Fig. 1a) (*Nat Commun.* 9:2125, 2018) | **Super-multiplex optical metabolic imaging (SOMI)** (all other figures and videos) |
|---|---|---|
| Frame size in pixels | Flexible up to 1024x1024 | 1024x1024 fixed |
| Pulses per diffraction limited spot | 10-50 (typically) | 1 |
| Pixel dwell time | 1-5 µs (typically) | 0.2 µs |
| Frame acquisition time | >1 s (typically) | 0.33 s |
| Time-lapse imaging frame rate | <0.5 Hz for one-way scanning | Up to 1 Hz for unidirectional scanning (up to ~3 Hz using bidirectional scanning) |
| Average power on sample (imaging depth) | ~15 mW fixed (5-200 µm) | 15 mW (10-20 µm) for *in vitro* samples, up to 30 mW in 3D tissue imaging (20-300 µm) |
| Duty cycle of imaging | 100% | 33% |
| Sustain time-lapse imaging | Unpredictable ‘hot spot’ phototoxicity may occur as early as the 20th frame | No phototoxicity in at least 3-min (200 frames) of time-lapse imaging |
| Fluorescence lifetime imaging | No | Yes |
| Detection color 3PAF | Dichroic mirror: FF506-Di03 (Semrock)<br>Bandpass filter: FF02-447/60 (Semrock) | Dichroic mirror: FF484-FDi01 (Semrock)<br>Bandpass filter: FF02-447/60 (Semrock) |
| Detection color SHG | Dichroic mirror: FF570-Di01 (Semrock)<br>Bandpass filter: FF01-559/34 (Semrock) | Dichroic mirror: FF580-FDI01 (Semrock)<br>Bandpass filter: FF01-554/23 (Semrock) |
| Detection color 2PAF | Dichroic mirror: FF750-SDi02 (Semrock)<br>Bandpass filter: FF01-609/62 (Semrock) | Dichroic mirror: FF652-Di01 (Semrock)<br>Bandpass filter: FF01-618/50 (Semrock) |
| Detection color 4PAF | Absent | Dichroic mirror: FF355-Di01 (Semrock)<br>Bandpass filter: 12-095 (Edmund) |
| Detection color 2PLAF | Absent | Dichroic mirror: FF652-Di01 (Semrock)<br>Shortpass filter: 86-104 (Edmund) |

**Supplementary Table 4.** Comparative imaging of 4 major categories of live samples.

| **Cell type index** | **Description** | ***In vitro* 2D mammalian cell line** | **Comments and/or observations** |
|---|---|---|---|
| 1 | Human breast cancer cells | MCF-7 – ATCC HTB-22 | Reproducible quantification of two different FOVs in the same day |
| 2 | Human breast cancer cells |  |  |
| 3 | Hamster kidney cells | BHK-21 [C-13] – ATCC CCL-10 | Reproducible quantification of two different FOVs in different days |
| 4 | Hamster kidney cells |  |  |
| 5 | Hamster kidney cells (10 µM FCCP, 6-hr) |  | Quantified FCCP-treated cells with little dependence on treatment times |
| 6 | Hamster kidney cells (10 µM FCCP, 6-hr) |  |  |
| 7 | Hamster kidney cells (10 µM BAM15, 6-hr) |  | Quantified BAM15-treated cells with large dependence on endpoint vs. kinetic assay |
| 8 | Hamster kidney cells (5 µM BAM15, kinetic) |  |  |
| 9 | Hamster kidney cells (2 µM STS, 1-hr) |  | Quantified STS-treated cells with detectable dependence on treatment times |
| 10 | Hamster kidney cells (2 µM STS, 6-hr) |  |  |
| 11 | Pig adipose-derived stem cells | Custom prepared | Non-standard (unoptimized) culturing |
| 12 | Mouse neural stem cells | NE-4C – ATCC CRL-2925 | Reproducible quantification of two different FOVs in the same imaging session within one day |
| 13 | Mouse neural stem cells |  |  |
| **Cell type index** | **Description** | ***In vitro* 3D mammalian** | **Comments and/or observations** |
| 14 | 2-cell stage bovine embryo | Cells without fate commitment | Individually resolvable cells |
| 15 | ~16-cell stage bovine embryo | Cells with trophectoderm fate | Individually resolvable cells from the same FOV |
| 16 | ~16-cell stage bovine embryo | Cells with inner cell mass fate |  |
| 17 | Morula stage bovine embryo | Cells after compaction | Individually unresolvable cells |
| **Cell type index** | **Description** | ***In situ* 3D mammalian** | **Comments and/or observations** |
| 18 | Mouse developing eye (E13 embryo) | Erythrocytes (deoxygenated) | Multiple cell types in one FOV and rare isolated cells inside the lens |
| 19 | Mouse developing eye (E13 embryo) | Erythrocytes (oxygenated) |  |
| 21 | Mouse developing eye (E13 embryo) | Elongated cells of ocular lens |  |
| 22 | Mouse developing eye (E13 embryo) | Elongated cells of optic cup |  |
| 20 | Mouse skin flap (2-month-old) | Flowing erythrocytes *in vivo* | Multiple cell types in one FOV |
| 24 | Mouse skin flap (2-month-old) | Fibroblasts *in vivo* |  |
| 23 | Mouse developing brain (E13 embryo) | Oligodendrocyte progenitor cells | Multiple cell types in one FOV |
| 25 | Mouse developing brain (E13 embryo) | Neurons |  |
| 26 | Mouse small intestine (2-month-old) | Epithelial cells (longitudinal) | From the mouse generating Cell type 20 |
| 27 | Mouse small intestine (2-month-old) | Epithelial cells (cross section) |  |
| 28 | Rabbit kidney (3-month-old control) | Epithelial cells (longitudinal) | From a control rabbit without breast cancer |
| 29 | Mouse kidney (2-month-old) | Epithelial cells (cross section) | From the mouse generating Cell type 20/26 |
| 30 | Rabbit kidney (3-month-old disease) | Epithelial cells of proximal tubules | From proximal/oxygenated and distal/deoxygenated tubules in a tumor-bearing rabbit with induced breast cancer |
| 31 | Rabbit kidney (3-month-old disease) | Epithelial cells of distal tubules |  |
| 32 | Rabbit intestine (3-month-old control) | Stromal/immune cells | >4 subtypes from the same rabbit generating Cell type 28 |
| **Cell type index** | **Description** | ***In situ* 3D non-mammalian** | **Comments and/or observations** |
| 33 | *C. elegans* embryo | Cells in the germline part | Multiple cell types in one FOV from the same mature worm |
| 35 | *C. elegans* mature worm | Cells in the soma part |  |
| 34 | *C. elegans* larvae | Whole organism | Multiple organisms in one FOV |
| 36 | Rabbit (3-month-old) intestinal bacteria | Absence of extracellular matrix | From the same control rabbit generating Cell type 28/32 |
| 37 | Mouse (2-month-old) intestinal bacteria | Presence of extracellular matrix | From the same mouse generating Cell type 20/26/29 |

**Note:** FOV – field of view; BAM15 – *N*<sup>5</sup>,*N*<sup>6</sup>-Bis(2-fluorophenyl)[2,1,3]oxadiazolo[4,5-*b*]pyrazine-5,6-diamine; FCCP – carbonyl cyanide 4-(trifluoromethoxy)phenylhydrazone. The cell type index is sorted by OFR for each of the four categories, while the apparent asynchrony from *in situ* 3D mammalian samples indicates that different cells experience cell-type-dependent senescence over time.

**Supplementary Table 5.** Multicolor SOMI profiles of segmented single cells (or cell cluster) in live samples (15 mW incident power at near constant imaging depth of 10-50 µm).

| **Cell type Index (# of cells)** | **4PAF (STD)** | **THG (STD)** | **3PAF (STD)** | **SHG (STD)** | **2PAF (STD)** | **2PLAF (STD)** | **Trp** | **LD** | **NADH, NADPH** | residual | **FAD** | **ORFS** | **OFR** |
|---|---|---|---|---|---|---|---|---|---|---|---|---|---|
| 1 (n = 12) | 0.0210 (26%) | 0.0436 (52%) | 0.0119 (42%) | 0.0093 (46%) | 0.0196 (60%) | 0.0067 (62%) | 0.0348 | 0.0337 | 0.0102 | 0.0049 | 0.0288 | -0.0002 | 0.256 |
| 2 (n = 12) | 0.0183 (30%) | 0.0449 (41%) | 0.0101 (28%) | 0.0099 (45%) | 0.0240 (34%) | 0.0084 (60%) | 0.0302 | 0.0365 | 0.0085 | 0.0046 | 0.0360 | -0.0001 | 0.259 |
| 3 (n = 10) | 0.0109 (21%) | 0.0363 (26%) | 0.0059 (32%) | 0.0007 (60%) | 0.0022 (42%) | 0.0008 (84%) | 0.0174 | 0.0317 | 0.0049 | 0.0001 | 0.0026 | -0.0001 | 0.259 |
| 4 (n = 9) | 0.0118 (15%) | 0.0296 (38%) | 0.0051 (25%) | 0.0013 (39%) | 0.0035 (25%) | 0.0013 (40%) | 0.0195 | 0.0242 | 0.0037 | 0.0004 | 0.0048 | 0.0000 | 0.269 |
| 5 (n = 10) | 0.0202 (19%) | 0.0781 (74%) | 0.0131 (25%) | 0.0047 (59%) | 0.0052 (66%) | 0.0017 (100%) | 0.0320 | 0.0699 | 0.0120 | 0.0032 | 0.0061 | -0.0003 | 0.244 |
| 6 (n = 9) | 0.0164 (33%) | 0.0578 (118%) | 0.0121 (30%) | 0.0018 (64%) | 0.0055 (65%) | 0.0019 (71%) | 0.0262 | 0.0510 | 0.0116 | 0.0002 | 0.0067 | -0.0002 | 0.255 |
| 7 (n = 7) | 0.0198 (22%) | 0.0857 (63%) | 0.0097 (40%) | 0.0010 (366%) | 0.0057 (80%) | 0.0019 (76%) | 0.0310 | 0.0781 | 0.0079 | -0.0005 | 0.0076 | -0.0002 | 0.247 |
| 8 (n = 10) | 0.0064 (24%) | 0.0554 (53%) | 0.0131 (38%) | 0.0062 (44%) | 0.0310 (36%) | 0.0104 (41%) | 0.0087 | 0.0540 | 0.0154 | -0.0008 | 0.0456 | -0.0006 | 0.252 |
| 9 (n = 8) | 0.0206 (17%) | 0.0485 (53%) | 0.0757 (48%) | 0.0133 (71%) | 0.0146 (43%) | 0.0071 (46%) | 0.0339 | 0.0390 | 0.0916 | 0.0071 | 0.0076 | 0.0006 | 0.328 |
| 10 (n = 16) | 0.0261 (22%) | 0.0718 (96%) | 0.0560 (22%) | 0.0067 (38%) | 0.0135 (51%) | 0.0081 (171%) | 0.0425 | 0.0602 | 0.0652 | 0.0017 | 0.0102 | 0.0024 | 0.376 |
| 11 (n = 9) | 0.0169 (21%) | 0.0508 (132%) | 0.0285 (53%) | 0.0121 (76%) | 0.0486 (60%) | 0.0301 (93%) | 0.0274 | 0.0434 | 0.0323 | 0.0008 | 0.0702 | 0.0128 | 0.383 |
| 12 (n = 10) | 0.0272 (34%) | 0.1687 (32%) | 0.0101 (47%) | 0.0393 (42%) | 0.1874 (36%) | 0.1196 (36%) | 0.0403 | 0.1602 | 0.0071 | -0.0003 | 0.2905 | 0.0546 | 0.389 |
| 13 (n = 20) | 0.0273 (50%) | 0.1704 (36%) | 0.0081 (58%) | 0.0412 (38%) | 0.1971 (41%) | 0.1267 (33%) | 0.0404 | 0.1619 | 0.0045 | -0.0004 | 0.3060 | 0.0584 | 0.391 |
| 14 (n = 2) | 0.0490 (7%) | 0.5524 (1%) | 0.0326 (17%) | 0.0418 (7%) | 0.0678 (15%) | 0.0234 (34%) | 0.0618 | 0.5466 | 0.0326 | 0.0265 | 0.1002 | -0.0006 | 0.256 |
| 15 (n = 6) | 0.0319 (29%) | 0.4851 (39%) | 0.0309 (28%) | 0.0498 (9%) | 0.0945 (10%) | 0.0396 (17%) | 0.0348 | 0.4861 | 0.0343 | 0.0287 | 0.1414 | 0.0063 | 0.295 |
| 16 (n = 3) | 0.0225 (29%) | 0.3265 (32%) | 0.0150 (58%) | 0.0570 (14%) | 0.3773 (35%) | 0.2229 (45%) | 0.0253 | 0.3266 | 0.0155 | -0.0228 | 0.5846 | 0.0921 | 0.371 |
| 17 (cell cluster) | 0.0845 | 1.2581 | 0.0328 | 0.0676 | 0.3576 | 0.2030 | 0.0934 | 1.2598 | 0.0283 | -0.0085 | 0.5518 | 0.0789 | 0.362 |
| 18 (cell cluster) | 0.0987 | 0.6454 | 0.0131 | 0.0785 | 0.1135 | 0.0465 | 0.1449 | 0.6157 | -0.0042 | 0.0548 | 0.1774 | 0.0073 | 0.291 |
| 19 (cell cluster) | 0.1085 | 0.7071 | 0.0183 | 0.0884 | 0.2616 | 0.1247 | 0.1594 | 0.6743 | 0.0003 | 0.0335 | 0.4070 | 0.0342 | 0.323 |
| 20 (cell cluster) | 0.1774 | 0.9763 | 0.0485 | 0.3360 | 0.1192 | 0.0631 | 0.2683 | 0.9158 | 0.0230 | 0.3102 | 0.1817 | 0.0215 | 0.346 |
| 21 (cell cluster) | 0.1381 | 0.8328 | 0.0269 | 0.0779 | 0.0589 | 0.0309 | 0.2058 | 0.7885 | 0.0045 | 0.0654 | 0.0909 | 0.0104 | 0.344 |
| 22 (cell cluster) | 0.1417 | 0.8829 | 0.0266 | 0.0792 | 0.0585 | 0.0357 | 0.2098 | 0.8386 | 0.0036 | 0.0668 | 0.0904 | 0.0154 | 0.379 |
| 23 (n = 12) | 0.1437 (20%) | 1.6881 (24%) | 0.0099 (33%) | 0.0411 (15%) | 0.0549 (16%) | 0.0352 (18%) | 0.1784 | 1.6736 | -0.0131 | 0.0300 | 0.0877 | 0.0164 | 0.390 |
| 24 (n = 7) | 0.2771 | 1.9658 | 0.0501 | 1.1042 | 0.1616 | 0.1454 | 0.4000 | 1.8882 | 0.0060 | 1.0701 | 0.2504 | 0.0894 | 0.474 |
| 25 (n =8) | 0.0426 (38%) | 0.4623 (33%) | 0.0002 | 0.0314 (24%) | 0.1438 (21%) | 0.1358 (23%) | 0.0545 | 0.4566 | -0.0076 | 0.0015 | 0.2251 | 0.0862 | 0.486 |
| 26 (cell cluster) | 0.0856 | 0.6113 | 0.0408 | 0.0511 | 0.1364 | 0.1269 | 0.1234 | 0.5875 | 0.0342 | 0.0213 | 0.2066 | 0.0792 | 0.482 |
| 27 (n = 9) | 0.0635 (19%) | 0.6727 (19%) | 0.0348 (20%) | 0.0392 (16%) | 0.0827 (17%) | 0.0845 (26%) | 0.0821 | 0.6635 | 0.0325 | 0.0207 | 0.1233 | 0.0554 | 0.505 |
| 28 (cell cluster) | 0.0641 | 0.3999 | 0.0565 | 0.0577 | 0.1392 | 0.1341 | 0.0950 | 0.3799 | 0.0583 | 0.0265 | 0.2070 | 0.0850 | 0.491 |
| 29 (cell cluster) | 0.0334 | 0.3573 | 0.0359 | 0.0263 | 0.0962 | 0.0963 | 0.0429 | 0.3526 | 0.0396 | 0.0047 | 0.1432 | 0.0624 | 0.500 |
| 30 (cell cluster) | 0.0437 | 0.3546 | 0.0455 | 0.0602 | 0.3267 | 0.4950 | 0.0611 | 0.3442 | 0.0492 | -0.0101 | 0.5002 | 0.3811 | 0.602 |
| 31 (cell cluster) | 0.0435 | 0.3621 | 0.0419 | 0.0452 | 0.1254 | 0.2034 | 0.0605 | 0.3520 | 0.0447 | 0.0173 | 0.1878 | 0.1593 | 0.619 |
| 32 (n = 72) | 0.0585 (33%) | 0.4628 (32%) | 0.0352 (37%) | 0.1111 (66%) | 0.1103 (30%) | 0.3714 (48%) | 0.0823 | 0.4484 | 0.0329 | 0.0869 | 0.1661 | 0.3327 | 0.771 |
| 33 (cell cluster) | 0.0792 | 1.1207 | 0.1192 | 0.0598 | 0.3573 | 0.2776 | 0.0900 | 1.1201 | 0.1390 | -0.0199 | 0.5330 | 0.1518 | 0.437 |
| 34 (cell cluster) | 0.1056 | 1.6647 | 0.2332 | 0.1347 | 0.8810 | 0.9264 | 0.1081 | 1.6740 | 0.2841 | -0.0621 | 1.3220 | 0.6108 | 0.513 |
| 35 (cell cluster) | 0.0793 | 1.0983 | 0.4068 | 0.2085 | 1.2615 | 1.6988 | 0.0913 | 1.0967 | 0.5052 | -0.0737 | 1.8794 | 1.2543 | 0.574 |
| 36 (n = 30) | 0.2927 (66%) | 4.0183 (54%) | 0.1003 (67%) | 0.0496 (40%) | 0.1490 (43%) | 0.3406 (43%) | 0.3381 | 4.0112 | 0.0789 | 0.0157 | 0.2188 | 0.2878 | 0.696 |
| 37 (n = 20) | 0.3431 (52%) | 4.1983 (45%) | 0.1286 (68%) | 0.0463 (55%) | 0.1185 (49%) | 0.2797 (55%) | 0.4185 | 4.1703 | 0.1034 | 0.0179 | 0.1672 | 0.2371 | 0.702 |

**Note:** Standard deviation of signal intensity for a given cell type is small (30-100%, typically) despite a high dynamic range (up to 3 orders of magnitude) across samples, so that the variation of single-cell multi-parameter metabolic profiles within one cell type is much smaller than that among different cell types.

**Supplementary Table 6.** Quantification of segmented stromal cells in a rabbit intestine niche by SOMI 6-color intensity profiles (unit: effective photons per excitation pulse) and fluorescence lifetimes (unit: ns).

| **Single cell label** | **4PAF** | **THG** | **3PAF** | **SHG** | **2PAF** | **2PLAF** | **3PAF lifetime** | **2PAF lifetime** |
|---|---|---|---|---|---|---|---|---|
| 1 | 0.110 | 0.829 | 0.080 | 0.096 | 0.177 | 0.479 | 1.58 | 1.33 |
| 2 | 0.060 | 0.468 | 0.038 | 0.063 | 0.110 | 0.390 | 1.51 | 1.33 |
| 3 | 0.085 | 0.647 | 0.051 | 0.110 | 0.112 | 0.426 | 1.58 | 1.32 |
| 4 | 0.072 | 0.561 | 0.049 | 0.168 | 0.135 | 0.487 | 1.54 | 1.31 |
| 5 | 0.086 | 0.702 | 0.044 | 0.109 | 0.107 | 0.397 | 1.61 | 1.36 |
| 6 | 0.090 | 0.706 | 0.048 | 0.073 | 0.119 | 0.495 | 1.64 | 1.31 |
| 7 | 0.096 | 0.719 | 0.083 | 0.088 | 0.176 | 0.483 | 1.64 | 1.29 |
| 8 | 0.095 | 0.697 | 0.073 | 0.108 | 0.170 | 0.523 | 1.73 | 1.33 |
| 9 | 0.067 | 0.519 | 0.049 | 0.084 | 0.127 | 0.393 | 1.58 | 1.35 |
| 10 | 0.065 | 0.555 | 0.034 | 0.075 | 0.087 | 0.198 | 1.59 | 1.36 |
| 11 | 0.067 | 0.480 | 0.041 | 0.083 | 0.097 | 0.213 | 1.53 | 1.33 |
| 12 | 0.091 | 0.721 | 0.035 | 0.211 | 0.094 | 0.226 | 1.59 | 1.35 |
| 13 | 0.064 | 0.511 | 0.036 | 0.062 | 0.091 | 0.268 | 1.64 | 1.33 |
| 14 | 0.077 | 0.570 | 0.037 | 0.065 | 0.086 | 0.203 | 1.64 | 1.34 |
| 15 | 0.049 | 0.444 | 0.027 | 0.130 | 0.162 | 0.760 | 1.44 | 1.35 |
| 16 | 0.050 | 0.444 | 0.028 | 0.079 | 0.141 | 0.563 | 1.43 | 1.32 |
| 17 | 0.057 | 0.499 | 0.032 | 0.068 | 0.180 | 0.757 | 1.35 | 1.33 |
| 18 | 0.068 | 0.598 | 0.037 | 0.181 | 0.164 | 0.644 | 1.54 | 1.35 |
| 19 | 0.059 | 0.535 | 0.025 | 0.194 | 0.204 | 0.928 | 1.58 | 1.34 |
| 20 | 0.088 | 0.770 | 0.040 | 0.316 | 0.177 | 0.577 | 1.46 | 1.37 |
| 21 | 0.064 | 0.493 | 0.039 | 0.066 | 0.129 | 0.726 | 1.60 | 1.43 |
| 22 | 0.070 | 0.503 | 0.048 | 0.107 | 0.150 | 0.577 | 1.61 | 1.32 |
| 23 | 0.088 | 0.626 | 0.050 | 0.067 | 0.119 | 0.569 | 1.60 | 1.38 |
| 24 | 0.058 | 0.495 | 0.031 | 0.061 | 0.099 | 0.480 | 1.53 | 1.34 |
| 25 | 0.040 | 0.285 | 0.033 | 0.056 | 0.062 | 0.165 | 1.92 | 1.30 |
| 26 | 0.039 | 0.289 | 0.036 | 0.062 | 0.082 | 0.346 | 1.93 | 1.34 |
| 27 | 0.037 | 0.271 | 0.031 | 0.239 | 0.083 | 0.217 | 1.89 | 1.35 |
| 28 | 0.033 | 0.263 | 0.031 | 0.132 | 0.091 | 0.191 | 1.95 | 1.34 |
| 29 | 0.038 | 0.304 | 0.021 | 0.061 | 0.074 | 0.193 | 1.62 | 1.32 |
| 30 | 0.034 | 0.274 | 0.019 | 0.057 | 0.073 | 0.205 | 1.78 | 1.33 |
| 31 | 0.036 | 0.297 | 0.021 | 0.056 | 0.071 | 0.218 | 1.80 | 1.35 |
| 32 | 0.038 | 0.324 | 0.017 | 0.053 | 0.070 | 0.213 | 1.50 | 1.28 |
| 33 | 0.075 | 0.575 | 0.042 | 0.060 | 0.088 | 0.326 | 1.58 | 1.33 |
| 34 | 0.046 | 0.375 | 0.029 | 0.055 | 0.084 | 0.348 | 1.67 | 1.31 |
| 35 | 0.048 | 0.409 | 0.028 | 0.085 | 0.128 | 0.452 | 1.45 | 1.33 |
| 36 | 0.044 | 0.479 | 0.022 | 0.514 | 0.142 | 0.531 | 1.52 | 1.32 |
| 37 | 0.052 | 0.427 | 0.034 | 0.158 | 0.119 | 0.438 | 1.65 | 1.32 |
| 38 | 0.038 | 0.325 | 0.024 | 0.138 | 0.100 | 0.355 | 1.77 | 1.32 |
| 39 | 0.033 | 0.276 | 0.023 | 0.074 | 0.078 | 0.207 | 1.77 | 1.34 |
| 40 | 0.049 | 0.476 | 0.028 | 0.115 | 0.145 | 0.596 | 1.47 | 1.34 |
| 41 | 0.044 | 0.410 | 0.026 | 0.143 | 0.122 | 0.384 | 1.50 | 1.34 |
| 42 | 0.056 | 0.434 | 0.047 | 0.072 | 0.119 | 0.539 | 1.56 | 1.35 |
| 43 | 0.037 | 0.319 | 0.024 | 0.097 | 0.094 | 0.271 | 1.70 | 1.35 |
| 44 | 0.048 | 0.389 | 0.027 | 0.176 | 0.099 | 0.240 | 1.72 | 1.32 |
| 45 | 0.045 | 0.388 | 0.033 | 0.062 | 0.084 | 0.228 | 1.70 | 1.38 |
| 46 | 0.061 | 0.491 | 0.035 | 0.087 | 0.098 | 0.266 | 1.66 | 1.37 |
| 47 | 0.086 | 0.648 | 0.042 | 0.065 | 0.093 | 0.246 | 1.63 | 1.34 |
| 48 | 0.085 | 0.641 | 0.038 | 0.068 | 0.087 | 0.249 | 1.53 | 1.38 |
| 49 | 0.079 | 0.537 | 0.046 | 0.057 | 0.081 | 0.193 | 1.51 | 1.29 |
| 50 | 0.044 | 0.287 | 0.027 | 0.060 | 0.068 | 0.149 | 1.70 | 1.34 |
| 51 | 0.075 | 0.572 | 0.046 | 0.065 | 0.129 | 0.733 | 1.59 | 1.38 |
| 52 | 0.051 | 0.351 | 0.032 | 0.078 | 0.095 | 0.247 | 1.81 | 1.32 |
| 53 | 0.040 | 0.315 | 0.024 | 0.068 | 0.085 | 0.259 | 1.68 | 1.32 |
| 54 | 0.040 | 0.302 | 0.022 | 0.061 | 0.077 | 0.210 | 1.83 | 1.36 |
| 55 | 0.066 | 0.520 | 0.036 | 0.215 | 0.143 | 0.524 | 1.62 | 1.31 |
| 56 | 0.040 | 0.303 | 0.024 | 0.235 | 0.094 | 0.251 | 1.88 | 1.28 |
| 57 | 0.030 | 0.202 | 0.024 | 0.070 | 0.075 | 0.164 | 2.05 | 1.28 |
| 58 | 0.062 | 0.505 | 0.032 | 0.074 | 0.083 | 0.278 | 1.59 | 1.32 |
| 59 | 0.056 | 0.409 | 0.039 | 0.076 | 0.137 | 0.533 | 1.68 | 1.35 |
| 60 | 0.043 | 0.334 | 0.025 | 0.100 | 0.085 | 0.198 | 1.70 | 1.33 |
| 61 | 0.047 | 0.331 | 0.034 | 0.152 | 0.093 | 0.260 | 1.95 | 1.33 |
| 62 | 0.046 | 0.329 | 0.032 | 0.135 | 0.095 | 0.238 | 1.92 | 1.31 |
| 63 | 0.056 | 0.434 | 0.032 | 0.160 | 0.100 | 0.253 | 1.75 | 1.38 |
| 64 | 0.051 | 0.409 | 0.029 | 0.071 | 0.090 | 0.267 | 1.69 | 1.40 |
| 65 | 0.041 | 0.318 | 0.022 | 0.153 | 0.085 | 0.200 | 1.50 | 1.30 |
| 66 | 0.043 | 0.303 | 0.026 | 0.110 | 0.087 | 0.201 | 1.75 | 1.35 |
| 67 | 0.041 | 0.318 | 0.022 | 0.079 | 0.089 | 0.243 | 1.78 | 1.30 |
| 68 | 0.085 | 0.733 | 0.031 | 0.161 | 0.124 | 0.302 | 1.61 | 1.33 |
| 69 | 0.047 | 0.354 | 0.025 | 0.063 | 0.106 | 0.438 | 1.76 | 1.32 |
| 70 | 0.070 | 0.531 | 0.036 | 0.074 | 0.127 | 0.415 | 1.60 | 1.32 |
| 71 | 0.082 | 0.705 | 0.057 | 0.115 | 0.155 | 0.414 | 1.63 | 1.32 |
| 72 | 0.058 | 0.464 | 0.041 | 0.224 | 0.139 | 0.587 | 1.73 | 1.34 |
| Mean (STD in %) | 0.058 (33%) | 0.463 (32%) | 0.035 (37%) | 0.111 (66%) | 0.110 (30%) | 0.371 (48%) | 1.65 (8%) | 1.33 (2%) |

**Note:** STD – standard deviation.

**Supplementary Table 7.** *In vitro* endpoint versus kinetic SOMI assays to test drugs.

|  | **Endpoint imaging assay** | **Kinetic imaging assay\*** |
|---|---|---|
| Introduction of drug/agent | By incubation in a 35-mm culture dish to stay at a constant concentration | By injection to generate a transient concentration profile (0.1 mL into 2 ml in a 35-mm culture dish) |
| Practical operation | Simple and straightforward (50-frame average after 6 hours of incubation) | Relatively complex (200 frames of time-lapse imaging in 6 min under well-controlled experiments) |
| Reproducibility | Ensured with minimum training | Ensured with established protocol after more extensive training |
| Field-of-view (live cell morphology) | Different at different imaging endpoints (often with change) | Fixed throughout imaging (no change during a longitudinal experiment) |
| Pharmacology | Absence of temporal information due to the endpoint nature of measurements | Presence of temporal information because the cells function as the “sensors” of drug/agent |
| Data analysis | High reliance on many measurements to derive statistically important conclusions | Low reliance on statistics due to the ability to track single-cell kinetics |
| Mitigation of low signal | By averaging over multiple imaging frames | Through transiently high concentration that increases the signal in each frame (effect from drug/agent) |
| Effect of low signal-to-noise ratio | May affect conclusions due to the use of different fields-of-view | May not affect conclusions due to a fixed field-of-view and the relative nature of measurements |
| Detection of unexpected artifact | Complex due to the endpoint nature of measurements from different fields-of-view | Simple due to the kinetic and relative nature of measurements in a fixed field-of-view |
| Utility of SOMI | Low (higher throughput and lower cost can be gained by alternative single-photon methods) | High due to synergistic integration of intrinsic multi-parametric metabolic signals not available alternately |

\*Single-cell kinetics was examined in time-lapse imaging of 200-frame (360-s) period at the center of a 35-mm diameter glass-bottom culture dish with 2 mL culture media of live BHK-21 cells. During the imaging near the 50-frame timepoint, 0.1 mL of preprepared concentrated solution of a drug was injected in ~1 s by a mounted pipette into the center of the dish, attaining an ending/equilibrium concentration of 1-20 µM. The fluorescence from a dye solution (AP3) in a segmented empty space among the cells was used to detect the transient concentration profile of injected drugs during time-lapse imaging.

**Supplementary Table 8.** Effects of FCCP, BAM15, and STS on *in vitro* BHK-21 cells from kinetic SOMI assays.

|  | **FCCP** (ending concentration 20 µM) | **BAM15** (ending concentration 5 µM) | **STS** (ending concentration 1 µM) |
|---|---|---|---|
| Interpretation from THG | Absence of a transient spike of THG signal indicative of non-vesicle cellular uptake | Presence of a transient spike of THG signal indicative of lipid vesicle-mediated cellular uptake | Absence of a transient spike of THG signal indicative of non-vesicle cellular uptake |
| Interpretation from 4PAF and ETC | No effect | Decreased ETC that suggests up-regulated NAD for antioxidation | No effect |
| Interpretation from 3PAF intensity (and lifetime) | Expected effect of metabolic oxidation [fast decrease in NAD(P)H] followed by recovery | Delayed NADPH-based antioxidant response [slow increase in NAD(P)H] | Expected effect of metabolic reduction [fast increase in NAD(P)H likely due to antioxidation] |
| Interpretation from 2PAF intensity | Expected effect of metabolic oxidation (fast increase in FAD) followed by recovery | Increasing cytoplasmic FAD as an antioxidative response | No effect |
| Interpretation from 2PAF lifetime | (signal too weak for quantification) | Increased quantum yield from free cytoplasmic FAD with lengthened lifetime | No effect |
| Interpretation from 2PLAF | Faster rise of ORFS-revealed ROS production than subsequent FAD-revealed antioxidant response (causal relationship) | Faster rise of ORFS-revealed cytoplasmic ROS production than subsequent FAD-revealed antioxidant response (causal relationship) | No effect |
| Interpretation from ORR | Undergo a spike in metabolic oxidation with subsequent recovery | Shift to a state of higher metabolic oxidation and stabilize thereafter | Undergo a shit to metabolic reduction with subsequent recovery |
| Interpretation from OFR | Attain a state of higher oxidative stress and recover slowly | Undergo a spike of oxidative stress with fast recovery via antioxidation | No effect (or plausible reductive stress with decreasing OFR) |
| Plausible mode of (toxic) action | Initial increase of metabolic oxidation expected for mitochondrial uncoupling, and subsequent slow recovery due to an antioxidant response | Cytoplasm-based antioxidative recovery from a spike of oxidative stress by shifting to a state of higher metabolic oxidation (respiration), which appears as mitochondrial uncoupling | Sudden increase of NAD(P)H and metabolic reduction without subsequent recovery indicative of the irreversible process of apoptosis |

**Supplementary Table 9.** Anti-aging studies on NAD– and FAD-related dietary supplements.

| **Dietary supplements**\* | **Classification [reference]** | **Review studies** |
|---|---|---|
| Nicotinamide riboside, nicotinamide mononucleotide | NAD-related<br>[*Nat Rev Mol Cell Biol*. 22:119, 2021] | Summary of many preclinical studies in mouse models on anti-aging in Table 1 |
| Riboflavin (vitamin B2) | FAD-related<br>[*Br J Nutr*. 128:1887, 2022] | Summary of many *in vitro*, animal and human studies on anti-aging in Table 1 |

\*Considered more as redox signaling modulators than direct antioxidants.

**Supplementary Table 10.**
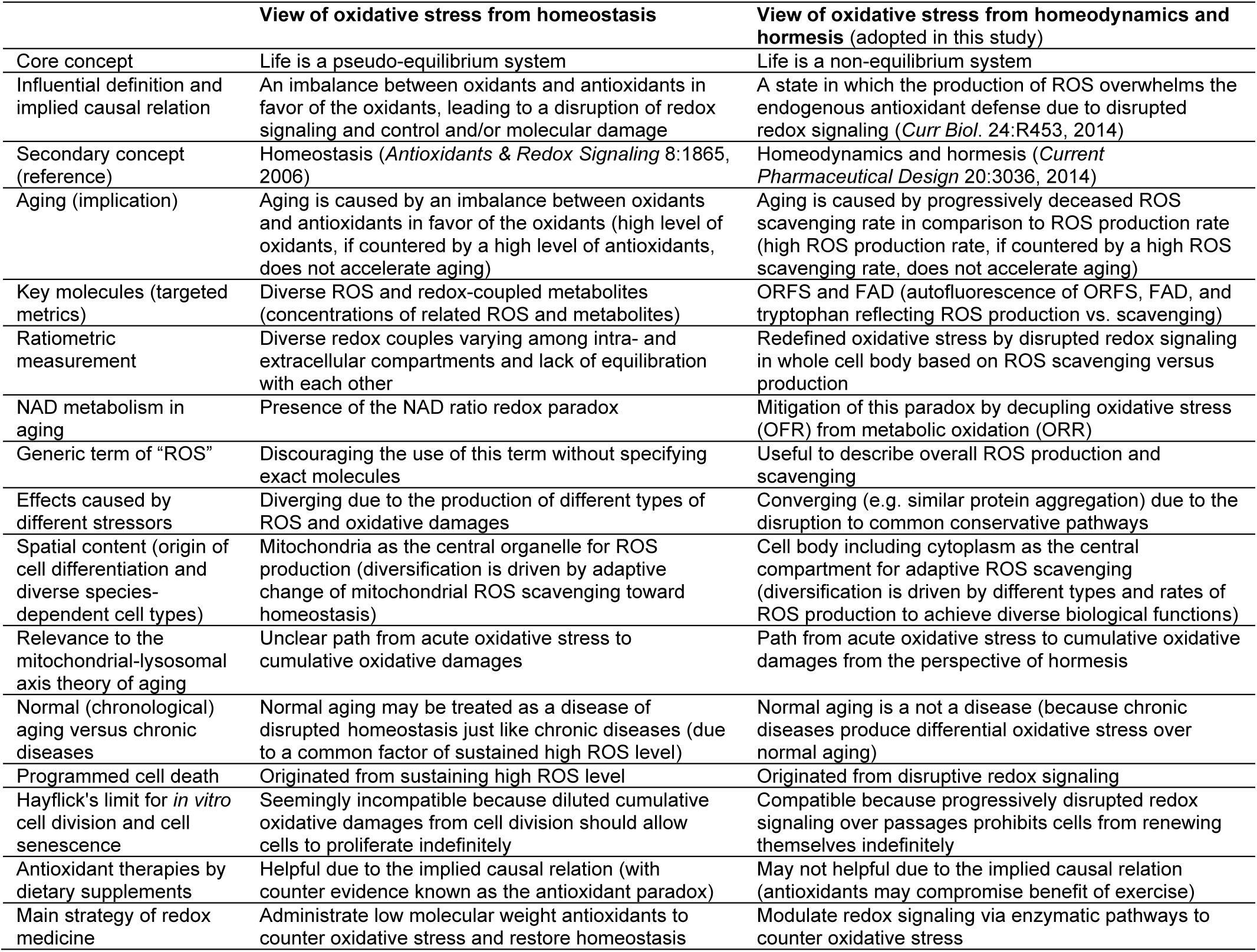
Relating oxidative stress to homeostasis, homeodynamics, and hormesis.

|  | **View of oxidative stress from homeostasis** | **View of oxidative stress from homeodynamics and hormesis** (adopted in this study) |
|---|---|---|
| Core concept | Life is a pseudo-equilibrium system | Life is a non-equilibrium system |
| Influential definition and implied causal relation | An imbalance between oxidants and antioxidants in favor of the oxidants, leading to a disruption of redox signaling and control and/or molecular damage | A state in which the production of ROS overwhelms the endogenous antioxidant defense due to disrupted redox signaling (*Curr Biol*. 24:R453, 2014) |
| Secondary concept (reference) | Homeostasis (*Antioxidants & Redox Signaling* 8:1865, 2006) | Homeodynamics and hormesis (*Current Pharmaceutical Design* 20:3036, 2014) |
| Aging (implication) | Aging is caused by an imbalance between oxidants and antioxidants in favor of the oxidants (high level of oxidants, if countered by a high level of antioxidants, does not accelerate aging) | Aging is caused by progressively deceased ROS scavenging rate in comparison to ROS production rate (high ROS production rate, if countered by a high ROS scavenging rate, does not accelerate aging) |
| Key molecules (targeted metrics) | Diverse ROS and redox-coupled metabolites (concentrations of related ROS and metabolites) | ORFS and FAD (autofluorescence of ORFS, FAD, and tryptophan reflecting ROS production vs. scavenging) |
| Ratiometric measurement | Diverse redox couples varying among intra- and extracellular compartments and lack of equilibration with each other | Redefined oxidative stress by disrupted redox signaling in whole cell body based on ROS scavenging versus production |
| NAD metabolism in aging | Presence of the NAD ratio redox paradox | Mitigation of this paradox by decupling oxidative stress (OFR) from metabolic oxidation (ORR) |
| Generic term of “ROS” | Discouraging the use of this term without specifying exact molecules | Useful to describe overall ROS production and scavenging |
| Effects caused by different stressors | Diverging due to the production of different types of ROS and oxidative damages | Converging (e.g. similar protein aggregation) due to the disruption to common conservative pathways |
| Spatial content (origin of cell differentiation and diverse species-dependent cell types) | Mitochondria as the central organelle for ROS production (diversification is driven by adaptive change of mitochondrial ROS scavenging toward homeostasis) | Cell body including cytoplasm as the central compartment for adaptive ROS scavenging (diversification is driven by different types and rates of ROS production to achieve diverse biological functions) |
| Relevance to the mitochondrial-lysosomal axis theory of aging | Unclear path from acute oxidative stress to cumulative oxidative damages | Path from acute oxidative stress to cumulative oxidative damages from the perspective of hormesis |
| Normal (chronological) aging versus chronic diseases | Normal aging may be treated as a disease of disrupted homeostasis just like chronic diseases (due to a common factor of sustained high ROS level) | Normal aging is a not a disease (because chronic diseases produce differential oxidative stress over normal aging) |
| Programmed cell death | Originated from sustaining high ROS level | Originated from disruptive redox signaling |
| Hayflick's limit for *in vitro* cell division and cell senescence | Seemingly incompatible because diluted cumulative oxidative damages from cell division should allow cells to proliferate indefinitely | Compatible because progressively disrupted redox signaling over passages prohibits cells from renewing themselves indefinitely |
| Antioxidant therapies by dietary supplements | Helpful due to the implied causal relation (with counter evidence known as the antioxidant paradox) | May not helpful due to the implied causal relation (antioxidants may compromise benefit of exercise) |
| Main strategy of redox medicine | Administrate low molecular weight antioxidants to counter oxidative stress and restore homeostasis | Modulate redox signaling via enzymatic pathways to counter oxidative stress |

**Supplementary Table 11.** The homeodynamics-hormesis hypothesis in the context of some popular theories of aging.

|  | **Free radical theory of aging** | **Redox equilibrium theory of aging** | **Mitochondrial-lysosomal axis theory of aging** | **Rate-of-living theory of aging** | **Homeodynamics-hormesis hypothesis** |
|---|---|---|---|---|---|
| Key reference | *Science of Aging Knowledge Environment* 2002:298 (2002) | *Antioxidants & Redox Signaling* 8:1865 (2006) | *European Journal of Biochemistry* 269:1996 (2002) | R. Pearl (University of London Press,1928) | This study |
| Focused aging biomarkers | Concentrations of ROS | Redox couples | Oxidative damages | Metabolic rates | Redefined oxidative stress |
| Representative biomarkers | H<sub>2</sub>O<sub>2</sub>, superoxide radical anion, singlet oxygen, nitrogen dioxide radical, carbonate radical anion, hypochlorous acid | [GSH]/[GSSG], [Cys]/[CySS], [NADH]/[NAD], [NADPH]/[NADP], [FADH<sub>2</sub>]/[FAD] | Lipofuscin, lipid peroxidation, protein aggregation, nucleic acid damage | Oxygen consumption rate, extracellular acidification rate, mitochondrial respiration, glycolysis | OFR (see text) |
| View of oxidative stress | Homeostasis | Homeostasis | Hormesis | Homeodynamics | Homeodynamics and hormesis |
| Key spatial content of measurement | Mitochondria | Both intracellular and extracellular | Mitochondria and lysosome | Mitochondria, whole cell, or organism | Whole cell |
| Optimal range (Goldilocks zone) | Present | Absent | Absent | Possible | Possible |
| Acute oxidative stress | Compatible | Often neglected | Often neglected | Highly relevant | Compatible |
| Major challenge | To differentiate ROS that produce oxidative stress from that maintain redox signaling | To define the balance of pro-oxidants and antioxidants by a single entity | Unclear path from acute oxidative stress to cumulative oxidative damages | Intriguingly different dependence of lifespan on metabolic rate for birds versus mammals | A hypothesis from empirical observations that requires further validation |
| Common limitation | Arbitrary selections of diverse ROSs, redox couples, oxidative damages, and metabolic rates |  |  |  |  |

**Note:** [GSH]/[GSSG] - reduced/oxidized glutathione ratio, [Cys]/[CySS] – reduced/oxidized cystine ratio.

**Supplementary Table 12.** Major forms of molecularly multiplexed optical microscopy to study single-cell metabolism.

|  | **Snapshot spatial omics** | **Time-lapse labeled multiplex** | **Time-lapse label-free multiplex** |
|---|---|---|---|
| Popular contrasts | Genomics, epigenomics, transcriptomics, proteomics, metabolomics, super-multiplex immunohistochemistry | Exogeneous labeling by fluorescent agents and Raman tags; endogenous labeling by fluorescent proteins | Stimulated Raman scattering imaging (*Sci Adv*. 9:eadg6061, 2023); autofluorescence from single-photon (*Redox Biol.* 34:101561, 2020) and multiphoton imaging (this study) |
| Applicability to living systems (monitoring of phototoxicity) | Not applicable due to destructive sample treatments | Limited by perturbed physiology after multiplexed labeling (difficult due to the lack of a general phototoxicity indicator) | Tracking single-cell dynamics when phototoxicity is avoided (Increasing NAD(P)H/FAD autofluorescence as a metabolic phototoxicity indicator) |
| Image quantification | Complicated by multiple steps of sample treatments | Complicated by the need for multiplexed labeling | Benefited by the absence of sample treatment and labeling |
| Challenge in reproducible quantitative imaging | To compare samples visualized by different contrasts and to integrate different datasets | Intrinsic challenge to differentiate labeling signals from interfering intrinsic noises such as autofluorescence | To differentiate intrinsic fluorophores with spectrally overlapping emission (overcome in this study by careful calibration and ratio-metric imaging) |
| Perspective synergistic integration | Time-lapse label-free multiplexing can enable a “free view” of living systems before snapshot omics to attain more complete information from the sample. Also, introducing near-infrared fluorescence labeling into time-lapse label-free multiplexing allows visualizing a labeled biomolecule of interest in a comprehensive context of cellular metabolism. |  |  |

**Supplementary Fig. 1.**
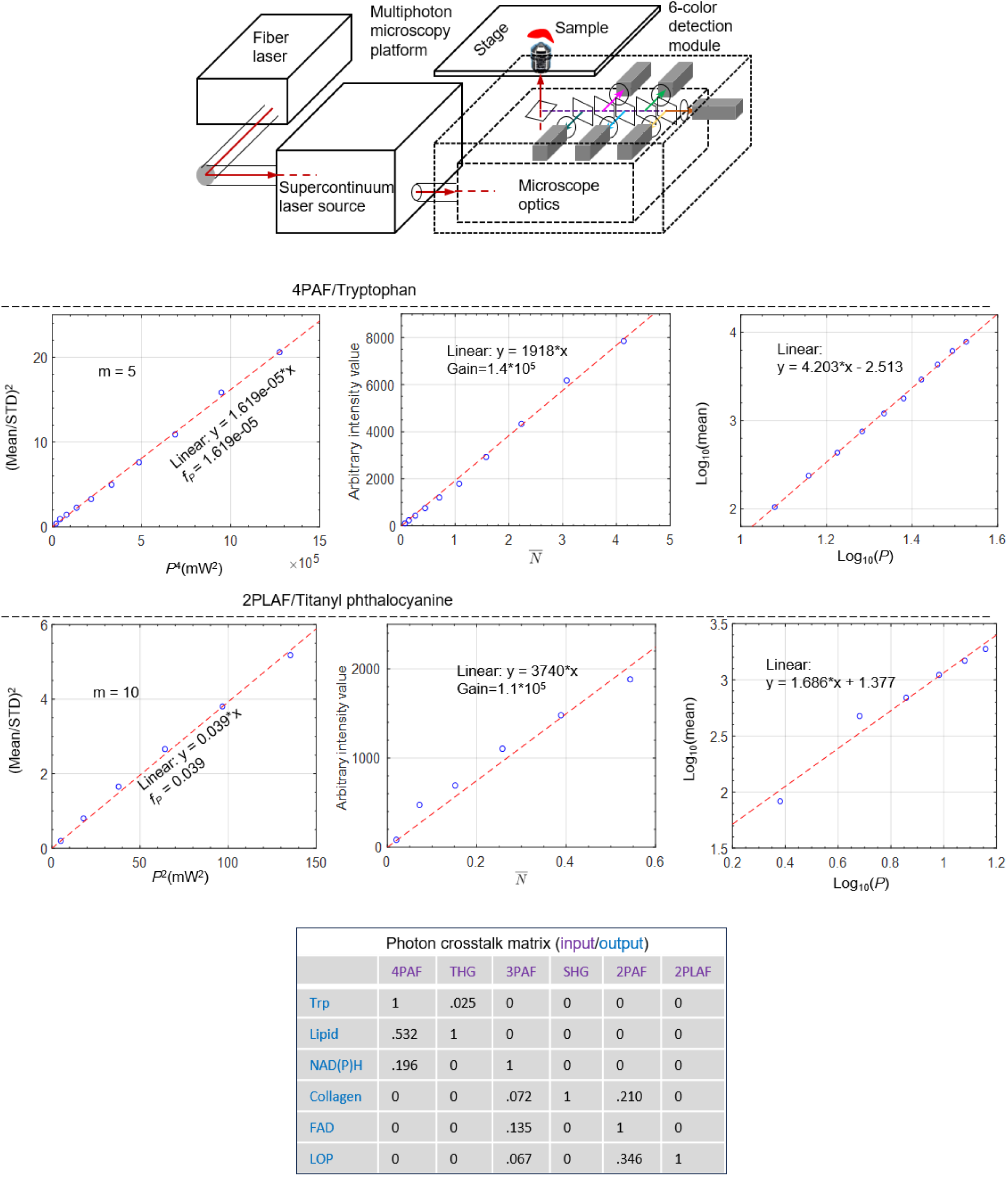
Optical features of SOMI. (Top) Simple optical setup like a commercial inverted multiphoton microscope with multiple detectors. (Middle) Calibrated quantification of 4PAF and 2PLAF signals from 50-mM tryptophan solution and titanyl phthalocyanine solution (0.01mg/mL), respectively (see Ref. 21 for similar calibration of THG, 3PAF, SHG, and 2PAF signals). (Bottom) Calibrated 6×6 photon crosstalk matrix assuming fluorescence from ORFS occurs exclusively in 2PLAF (referred to Ref. 21 on how photon crosstalk matrix is calibrated). It should be noted that the low crosstalk among colors often leads to reliable conclusions without crosstalk compensation.

**Supplementary Fig. 2.**
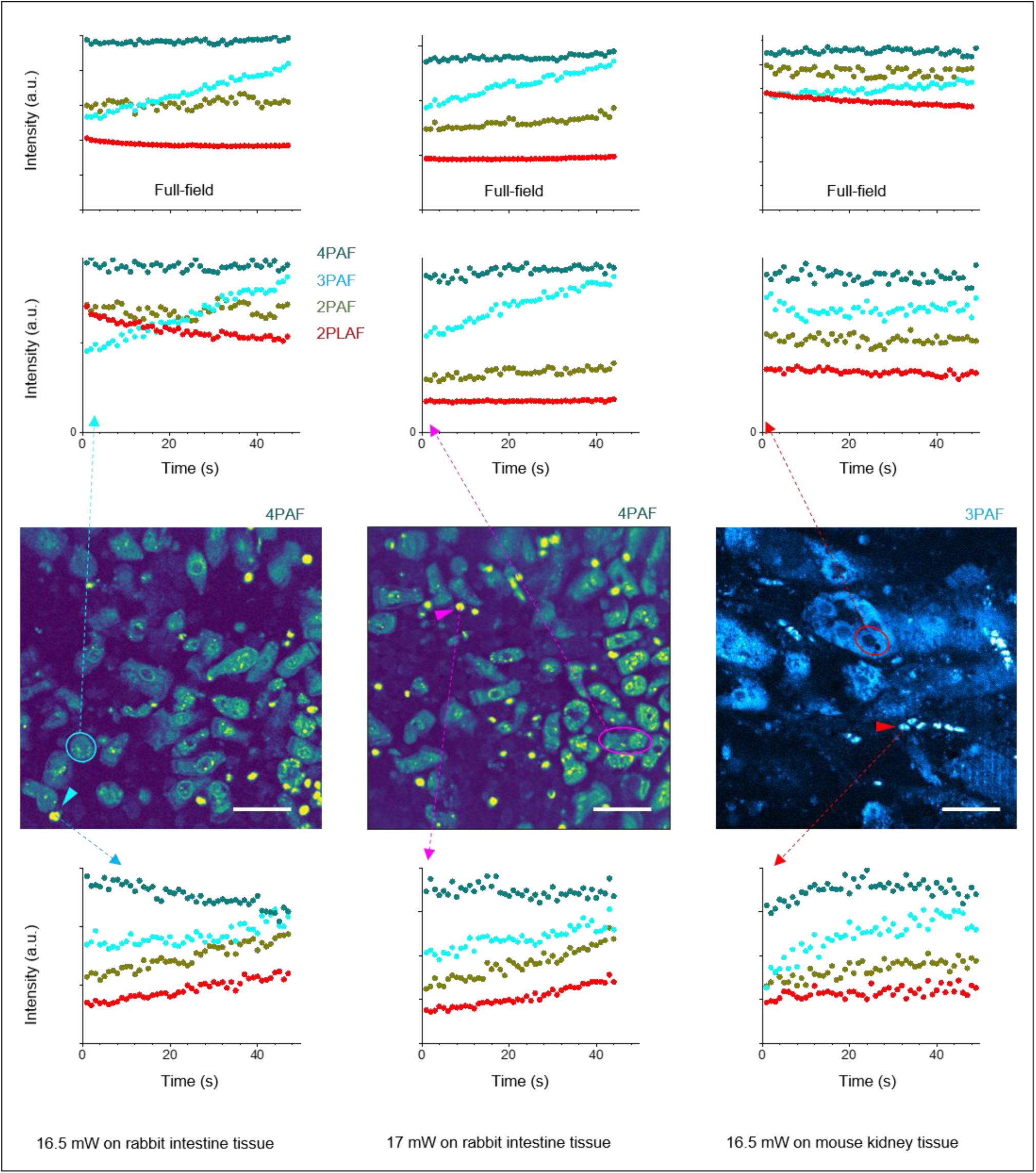
Phototoxicity of *in situ* intestinal cells under time-lapse SOMI. With rather constant 4PAF, a synchronized increase in 2PAF and 2PLAF is detected at 16.5 mW for a segmented bacterium (cyan arrowhead) and erythrocyte (red arrowhead) but not epithelial cell (red oval), and at 17 mW for a segmented immune cell (magenta oval). Also, a lower threshold phototoxicity with increase in 3PAF but not 2PAF and 2PLAF is detected at 16.5 mW for another segmented stromal cell (cyan oval). These phototoxicities can also be detected in full-field kinetics without single-cell resolution, while the observed kinetics of FAD, OFRS, and NAD(P)H are highly reproducible among different single cells within the same cell type in the same FOV. Scale bar, 50 µm.

**Supplementary Fig. 3.**
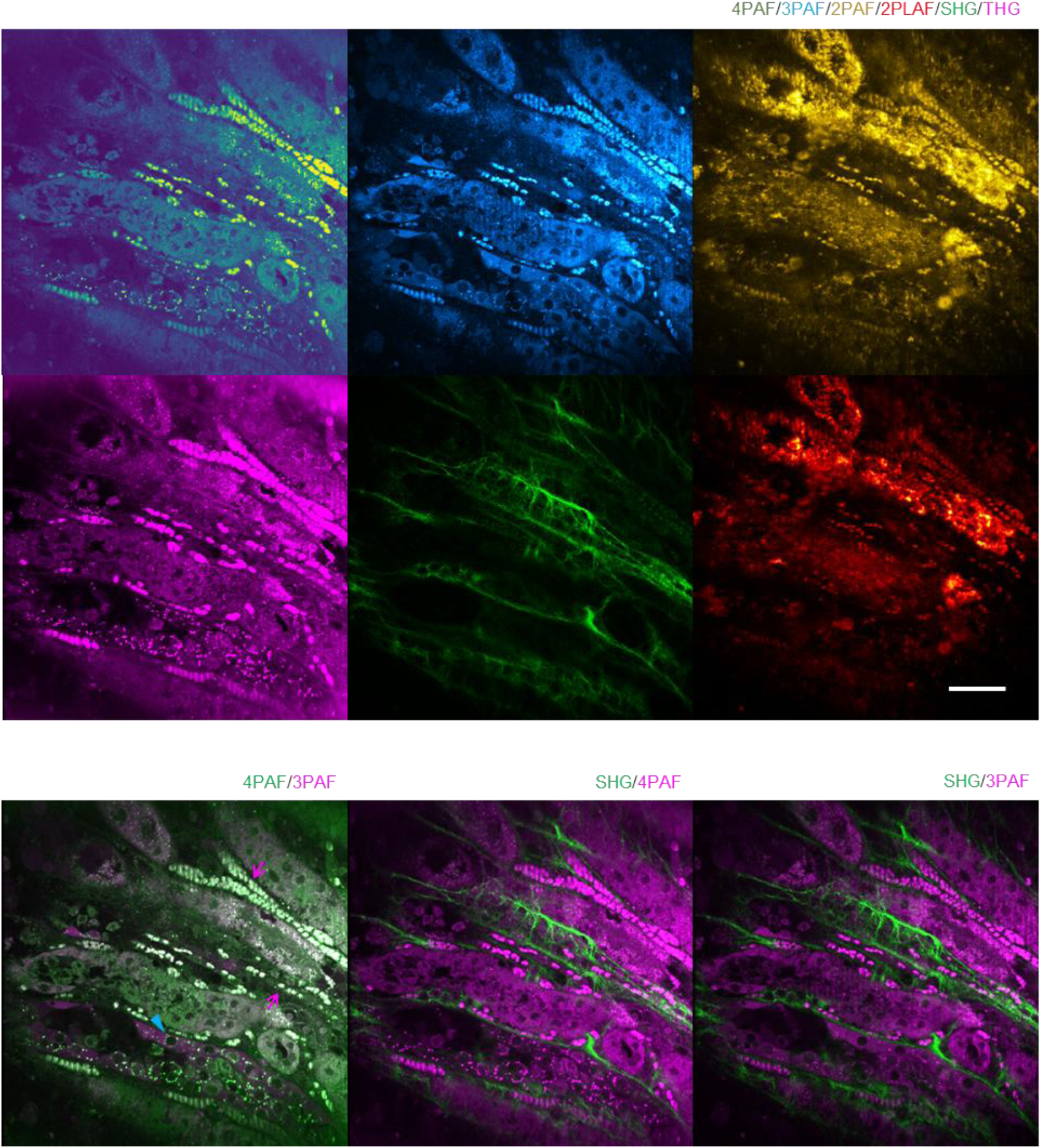
SHG imaging of extracellular collagen within SOMI. (Top) co-registered 6-color SOMI images from a niche of *ex vivo* rabbit kidney; (Bottom) dual-color 4PAF/3PAF composite image reveals non-random distributed erythrocytes (arrows) and intracellular vesicles (arrowhead) with overlapping contrast of epithelial cells (gray color), while dual-color SHG/4PAF or SHG/3PAF composite image indicates no intrinsic fluorescence from SHG-visible collagen fibers (lack of gray contrast). Note: dual-color green/magenta visualization is a widely used visualization strategy suitable for regular and color-blind viewers. Scale bar, 50 µm.

**Supplementary Fig. 4.**
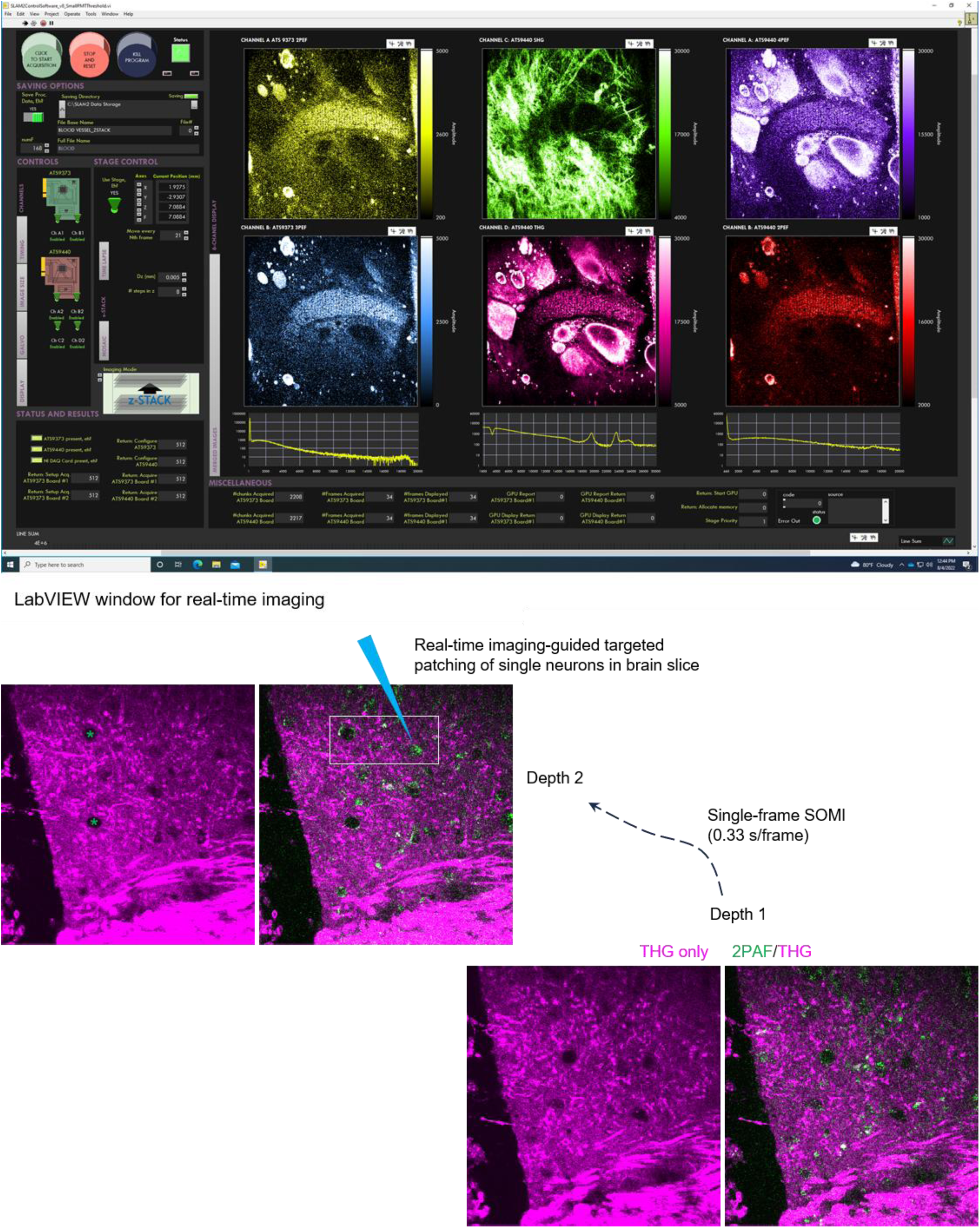
Real-time display of 6-color SOMI images. (Top) Using a computer interface with frame (1024×1024 pixels) update rate up to ∼3 Hz to search for an area of interest; (Bottom) targeted patching of a 2PAF-visible neuron (arrowhead) not obvious in the related single-frame THG imaging where the somata appears as dark shadow (stars) surrounded by a continuous phase of myelin (see *PNAS* 108:5970, 2011).

**Supplementary Fig. 5.**
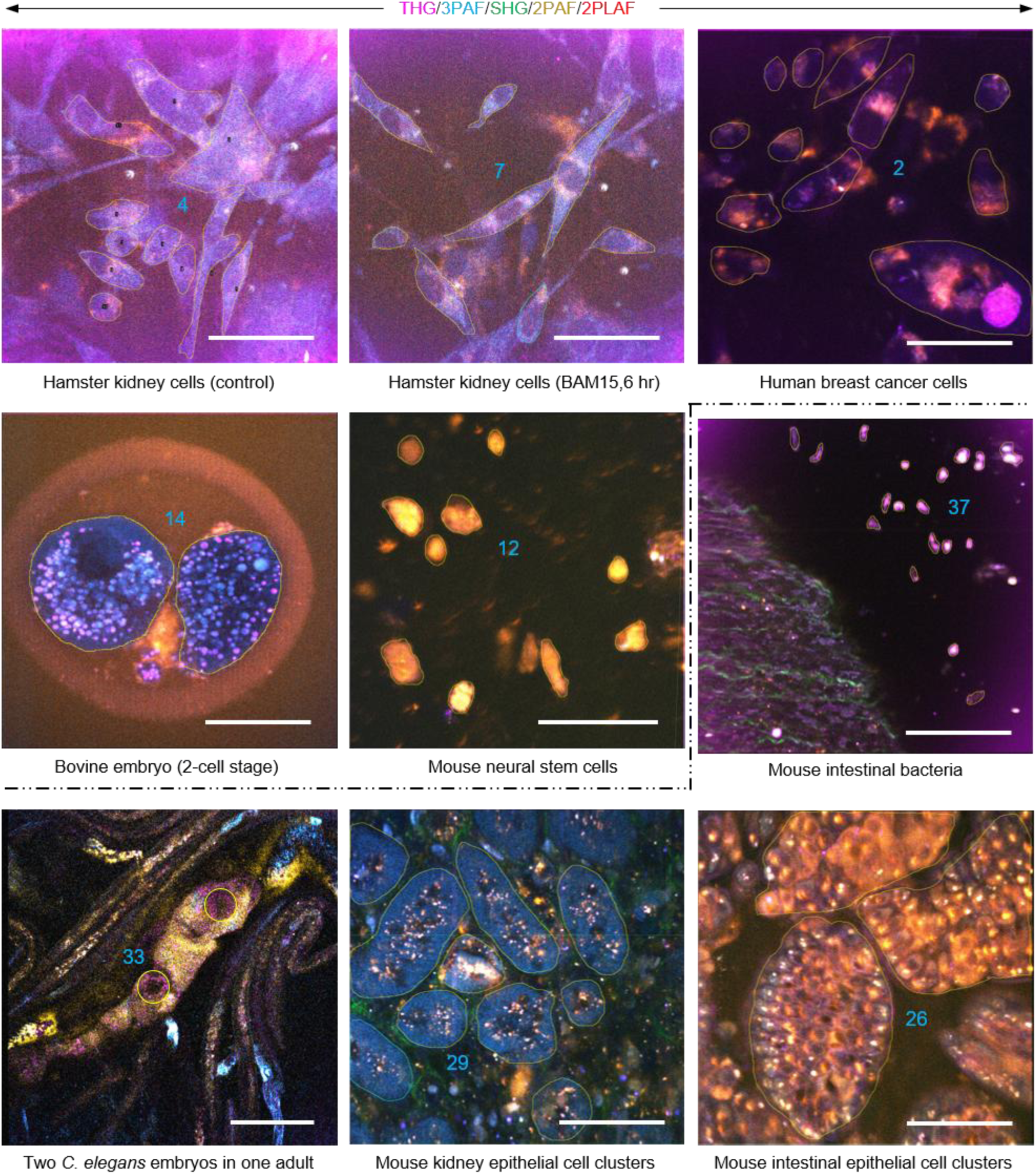
Exemplary segmentation for single-cell SOMI profiling with investigator-customized colorization. Scale bar, 50 µm; numbers (cyan) in images specify cell types. (Top): manual segmentation of various *in vitro* cells (yellow curved enclosures); (Bottom): manual segmentation of various *in situ* cells (yellow curved enclosures).

**Supplementary Fig. 6.**
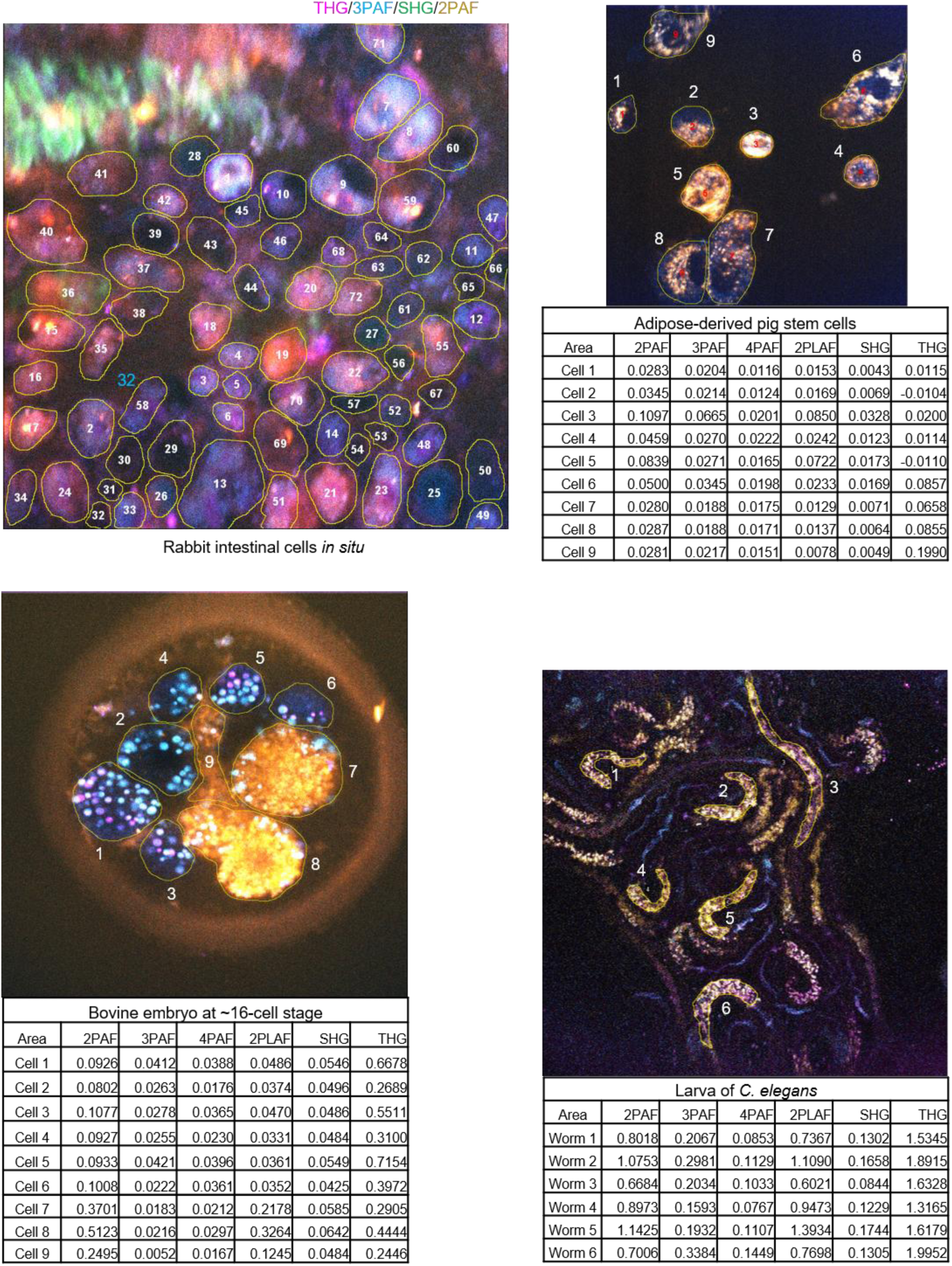
Exemplary single-cell segmentation with investigator-customized colorization for tabulated SOMI profiling. Details for segmenting and indexing 72 stromal/immune cells in a niche of rabbit intestine (upper left) are shown in Supplementary Table 6. Single-frame images from moving *C. elegans* larva are amenable for quantitative analysis without frame averaging (lower right).

**Supplementary Fig. 7.**
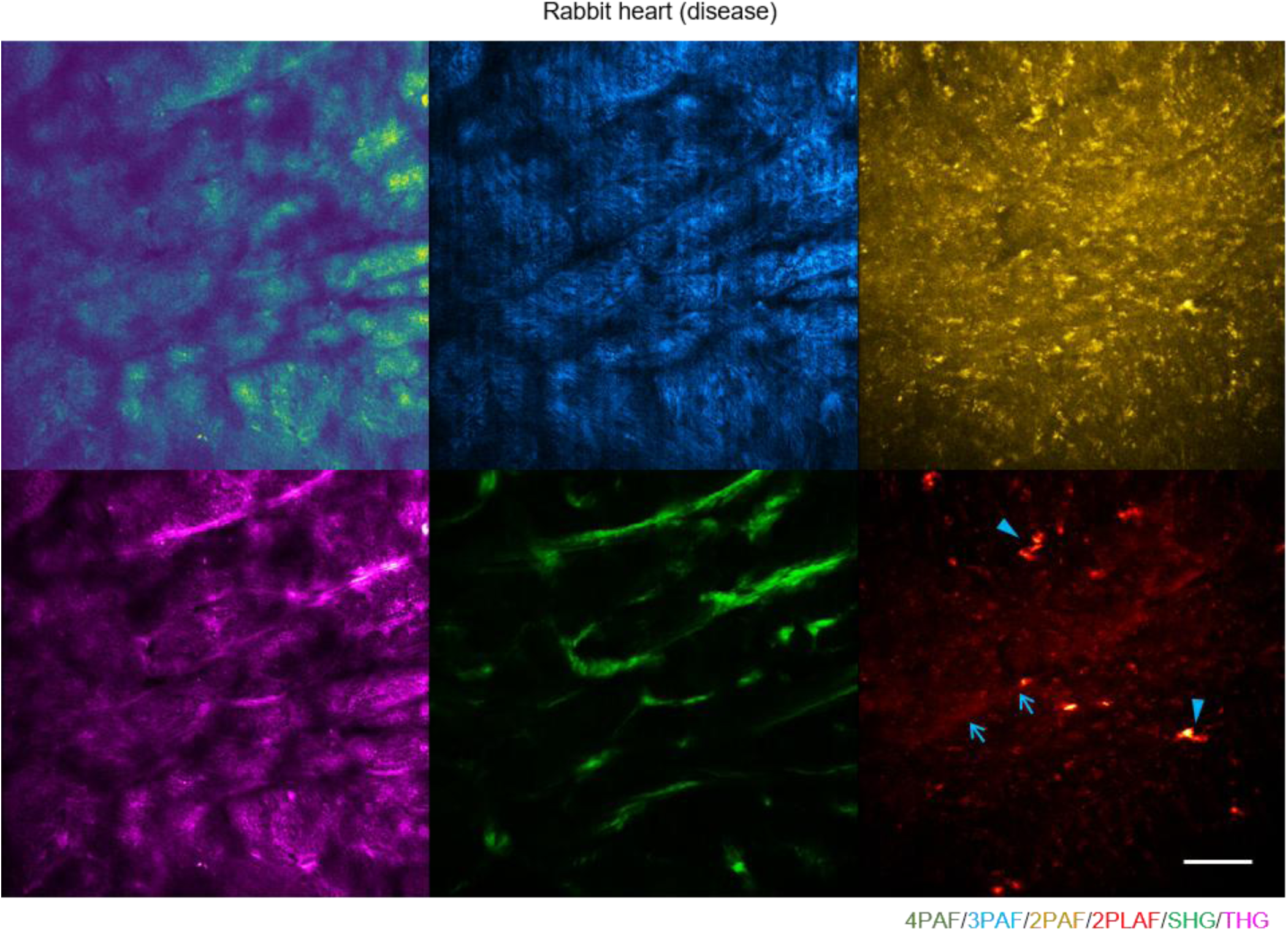
Comparation of 6-color SOMI images from heart tissue of a cancer-induced rabbit. Uniquely 2PLAF-visible elongated plaque-like (atherosclerotic) structures (arrows) under the stress of disease progression may originate from adjacent high-2PLAF cells (arrowheads) with a plausible immune origin. Scale bar, 50 µm.

**Supplementary Fig. 8.**
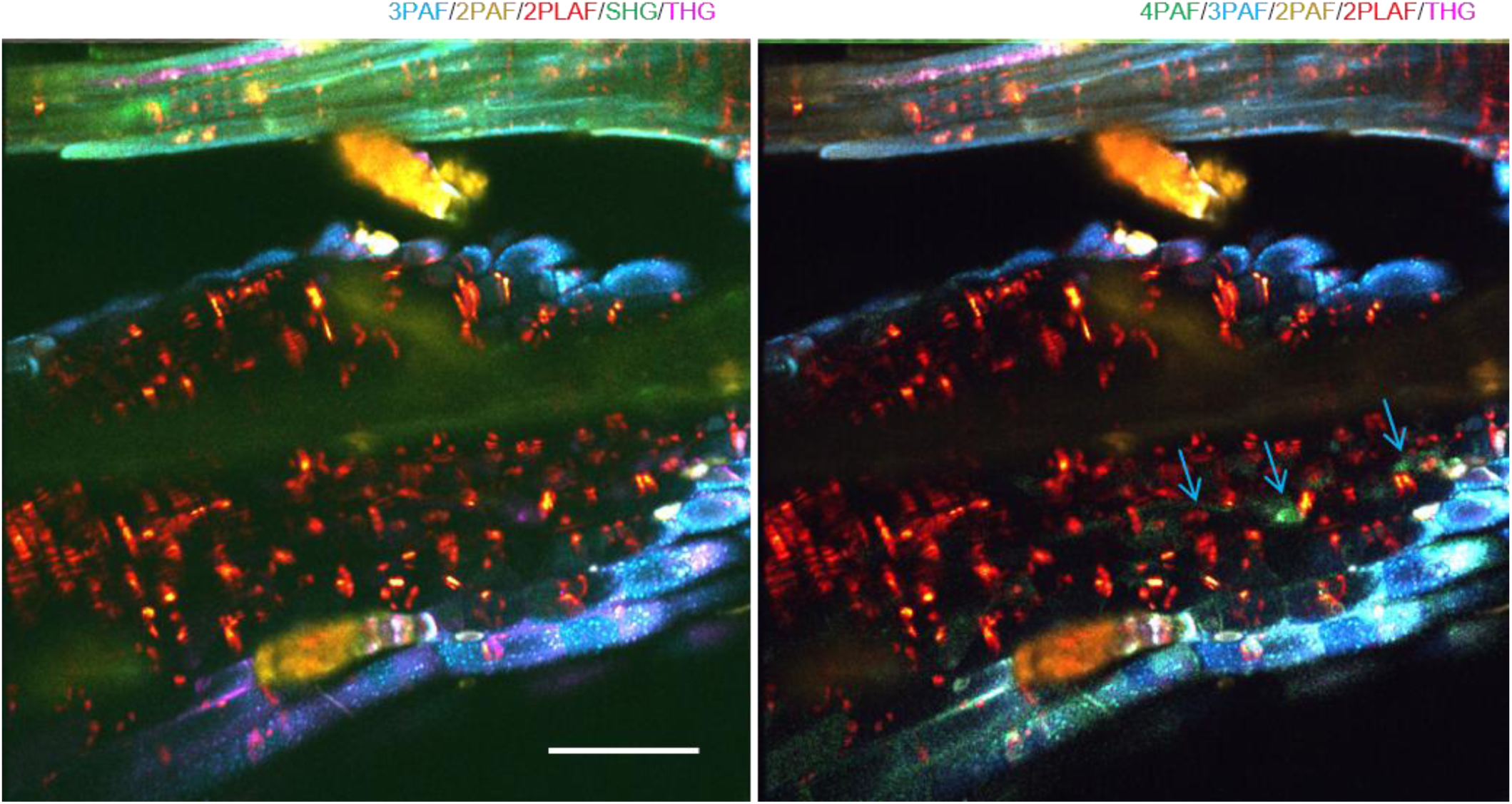
Visualization of plant samples by SOMI. The leaf stalk of mimosa pudica shows unique 4PAF/green visible structures not observable from other colors (arrows). The biomolecules responsible for various colors are under further investigation. Scale bar, 50 µm.

**Supplementary Fig. 9.**
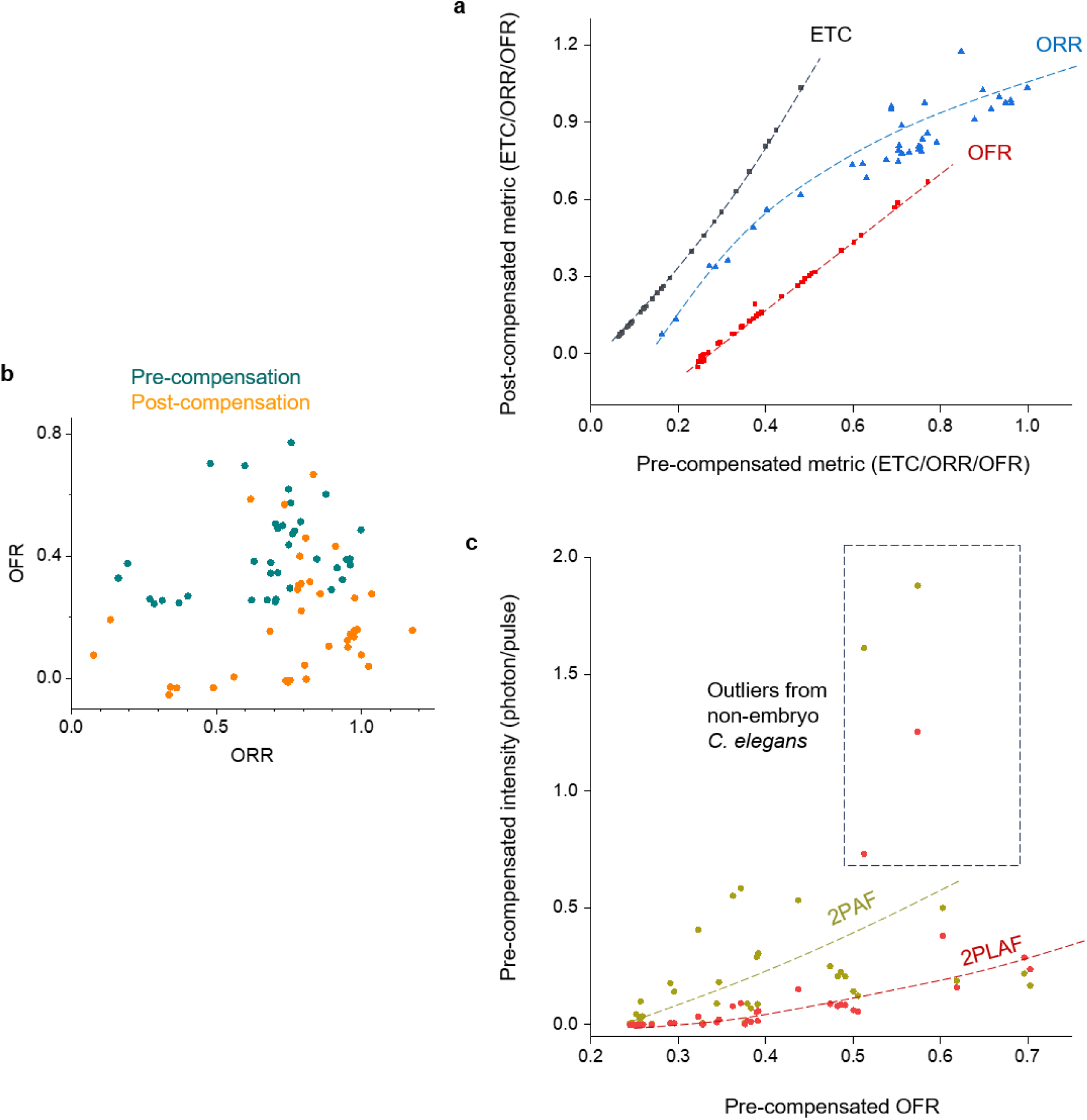
Quantitative relations among 37 cell types under study (dots). **a**, Monotonic relations between pre– and post-compensated ETC, ORR, or OFR. **b**, Decorrelation between OFR and ORR independent of color crosstalk compensation. **c**, Weak correlations between pre-compensated 2PLAF (OFRS-based oxidative damage) or 2PAF (hypothesized FAD-dependent antioxidation) intensity and OFR (hypothesized indicator of oxidative stress).

**Supplementary Fig. 10.**
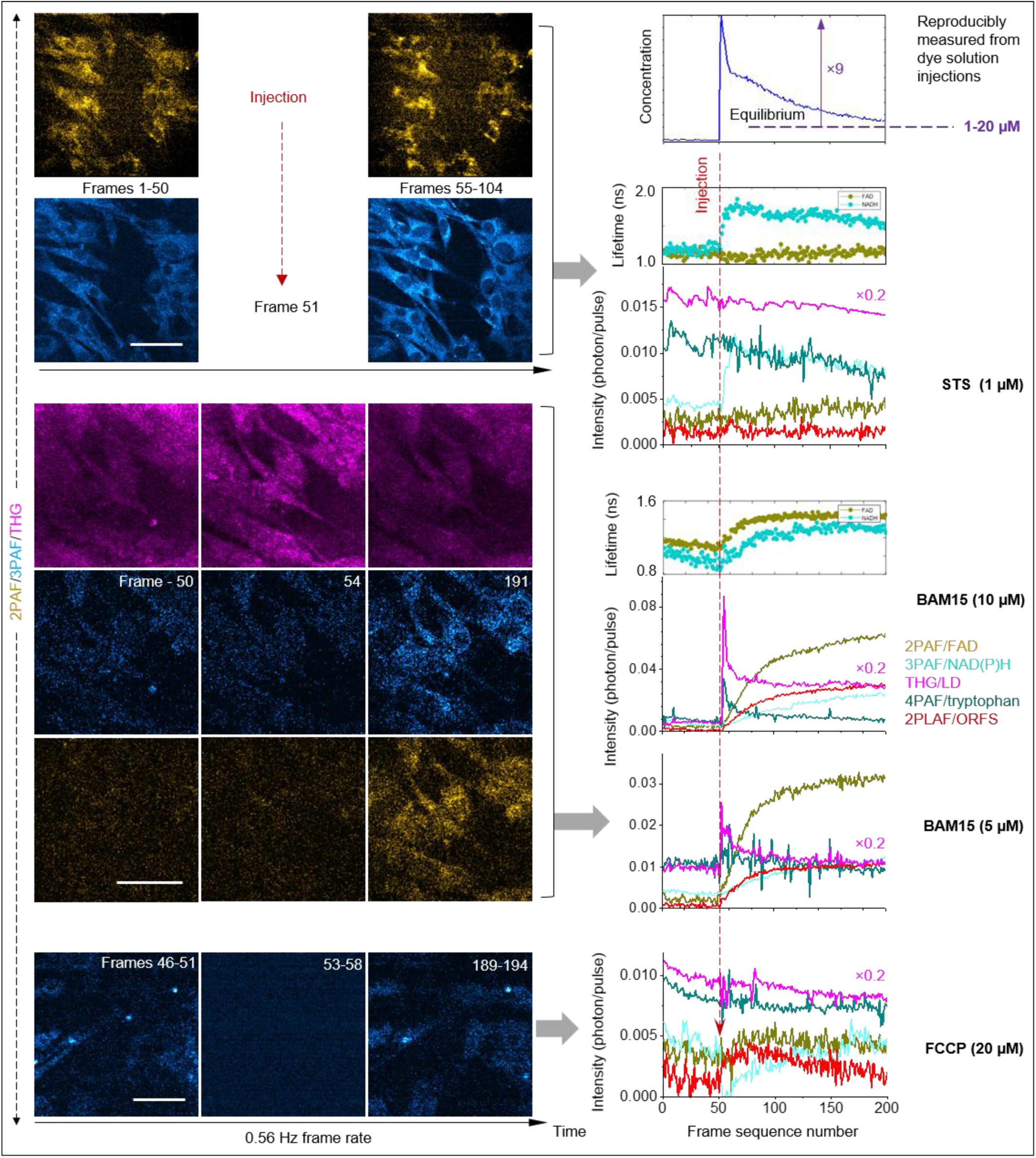
*In vitro* kinetic imaging assays under drug treatments. Time-dependent concentration profile of an injected drug can be measured by fluorescence signal before and after the injection of a dye solution at the center of imaging dish. Similar injections of a non-fluorescent drug (STS, BAM15, or FCCP), which should follow a similar concentration profile, produces different responses from hamster kidney cells in THG/fluorescence intensities and fluorescence lifetimes. Scale bar, 50 µm.

**Supplementary Fig. 11.**
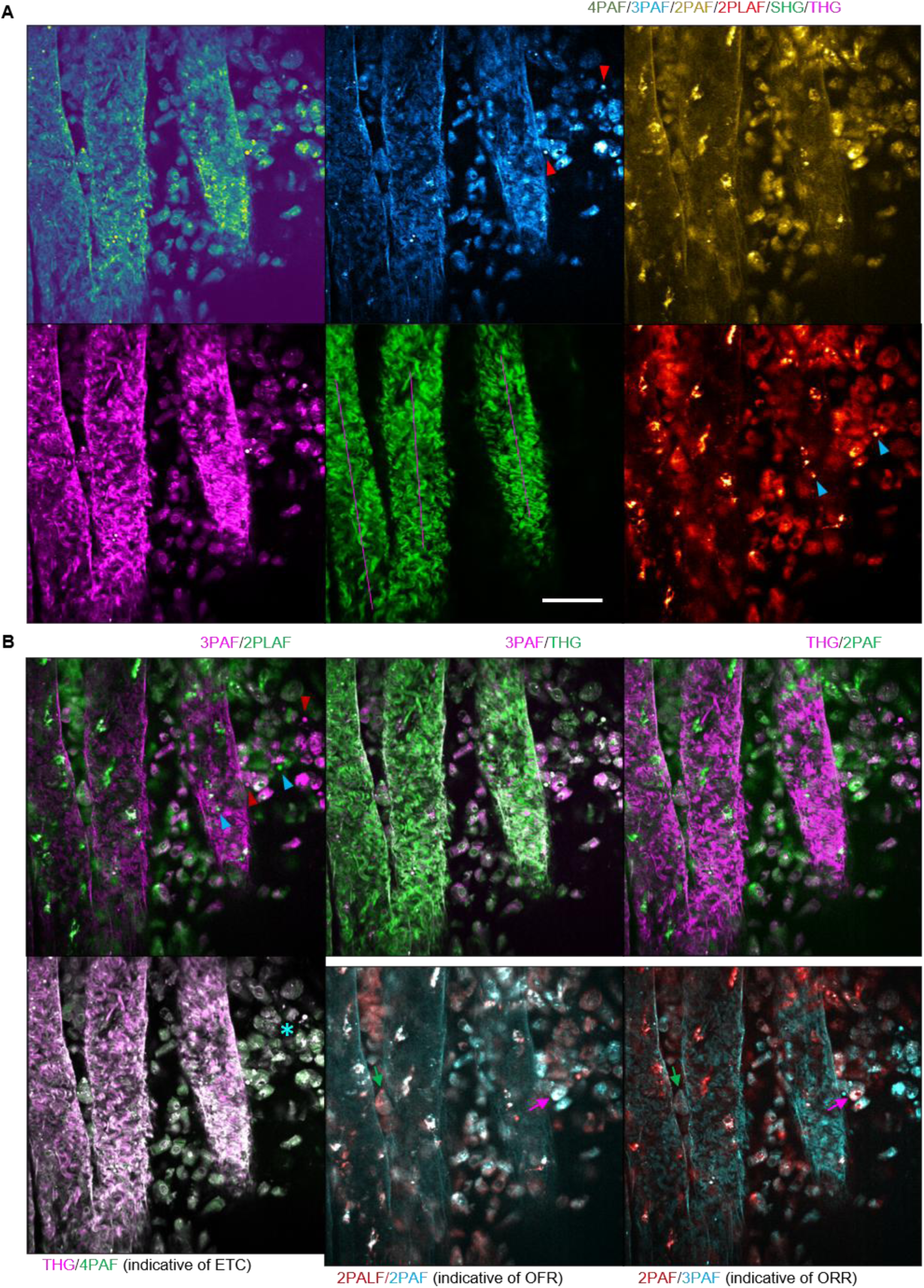
Rabbit intestinal microenvironment with villi near epithelium. Co-registered 6-color SOMI images (top) show stromal/immune cells with few bacteria (arrowheads) due to the antimicrobial peptides secreted by villi (magenta lines), while selective dual-color visualizations (bottom) reveal the THG-4PAF intensity correlation of the stromal cells (star) with a gray-like hue and high-OFR low-ORR cell (green arrow) versus low-OFR high-ORR cell (magenta arrow). Scale bar, 50 µm.

**Supplementary Fig. 12.**
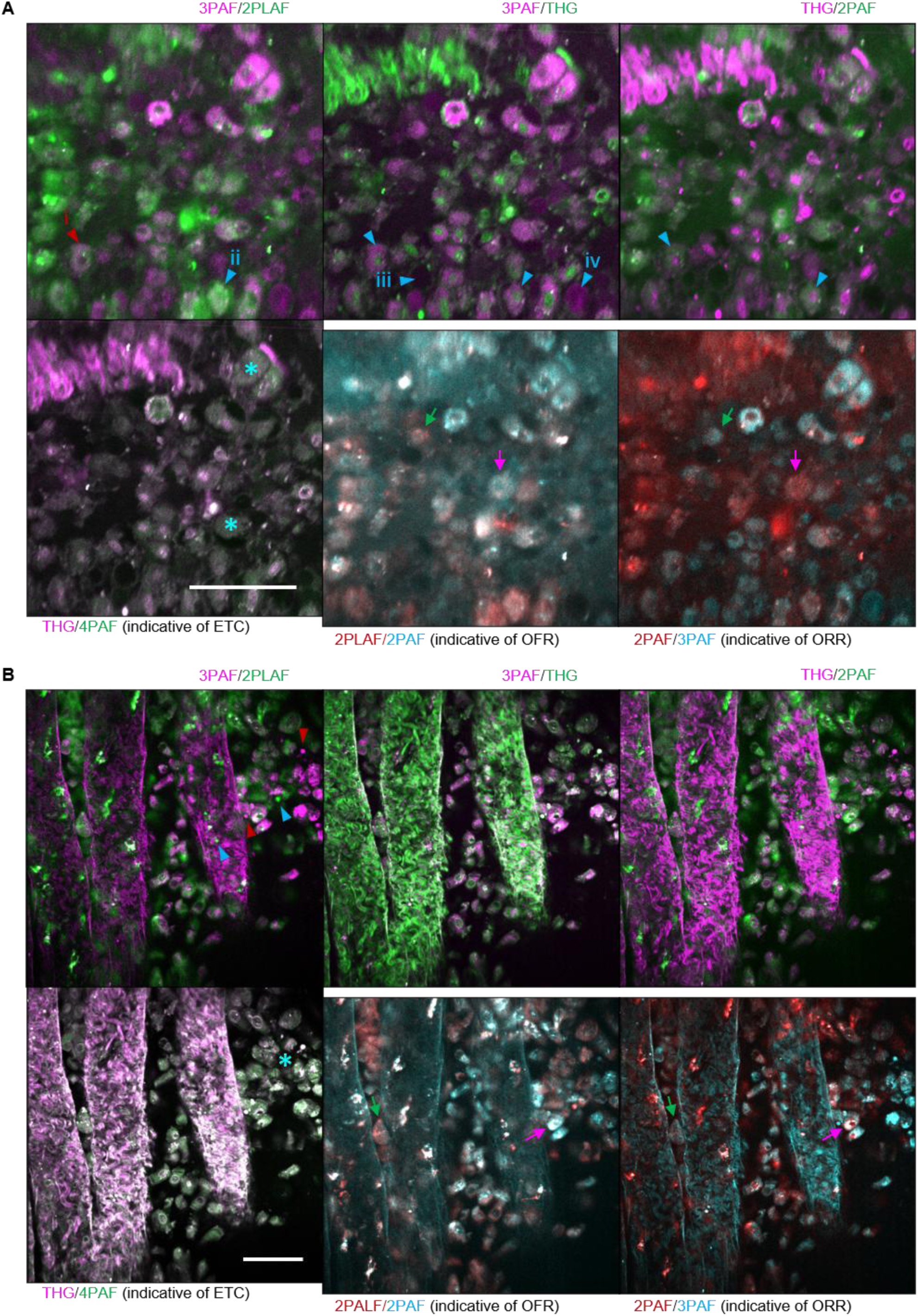
Diverse stromal cells in *ex vivo* rabbit small intestine. Co-registered 6-color SOMI images are obtained from one niche (top) near the villi-visible microenvironment (bottom), which reveal 4 cell subtypes (i-iv), cellular THG-4PAF intensity correlation with a gray-like hue (stars), and high-OFR low-ORR cell (green arrows) versus low-OFR high-ORR cell (magenta arrows). Scale bar, 50 µm.

**Supplementary Fig. 13.**
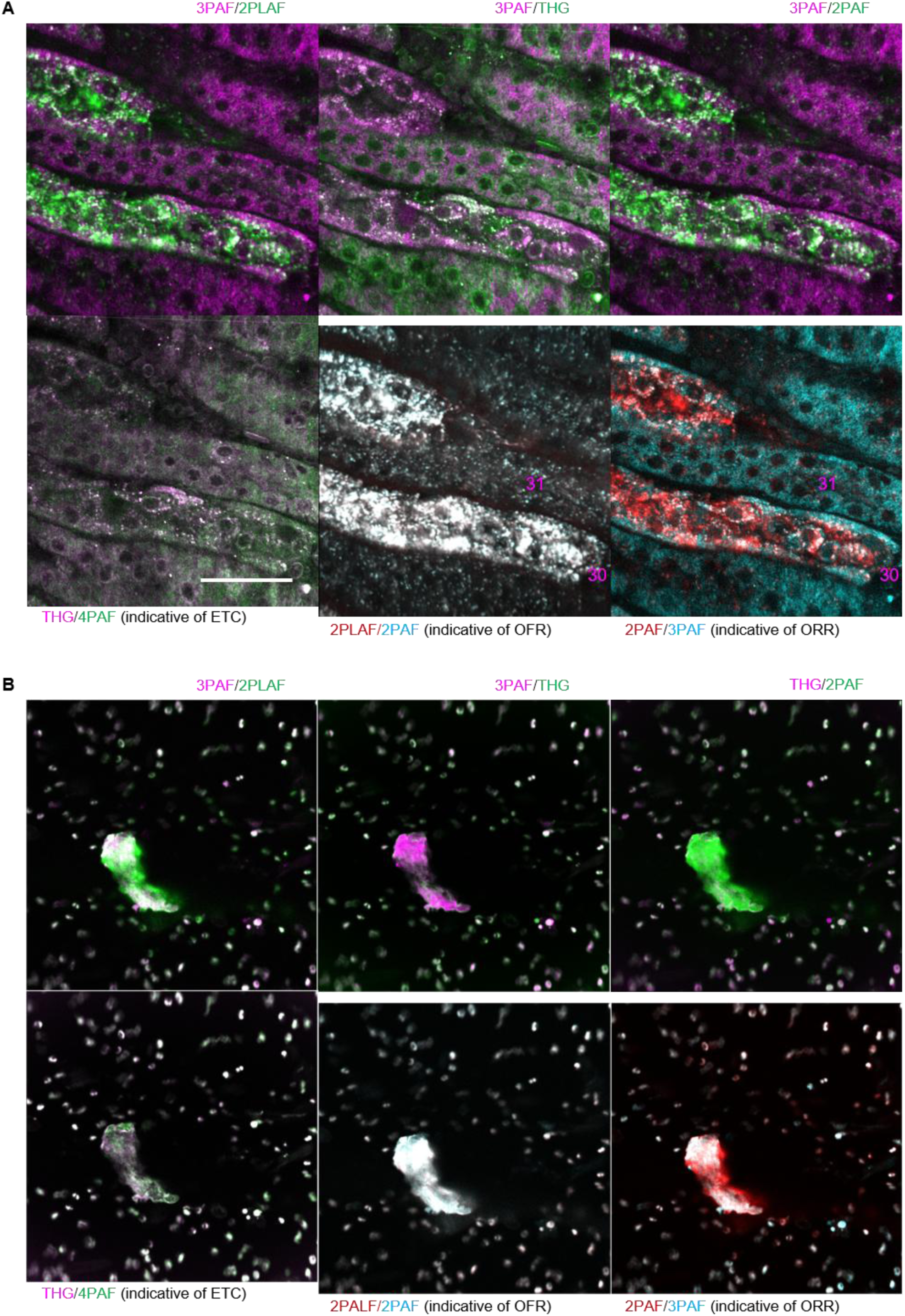
Rabbit kidney with epithelial cells (top) and intestinal microenvironment in mucus with bacteria (bottom). Selective dual-color visualizations highlight differences in single epithelial cells and bacteria absent from single-color visualizations. Epithelial cells in proximal/oxygenated (Cell type 30) versus distal/deoxygenated tubules (Cell type 31) have similar OFR (gray hue in 2PLAF/2PAF image) but different ORR (red and cyan colors in 2PAF/3PAF image), Similarly, the rather uniform gray hue of bacterial OFR in the 2PALF/2PAF image is in sharp contrast with the more colorful bacterial ORR in the 2PAF/3PAF composite image. Scale bar, 50 µm.

**Supplementary Fig. 14.**
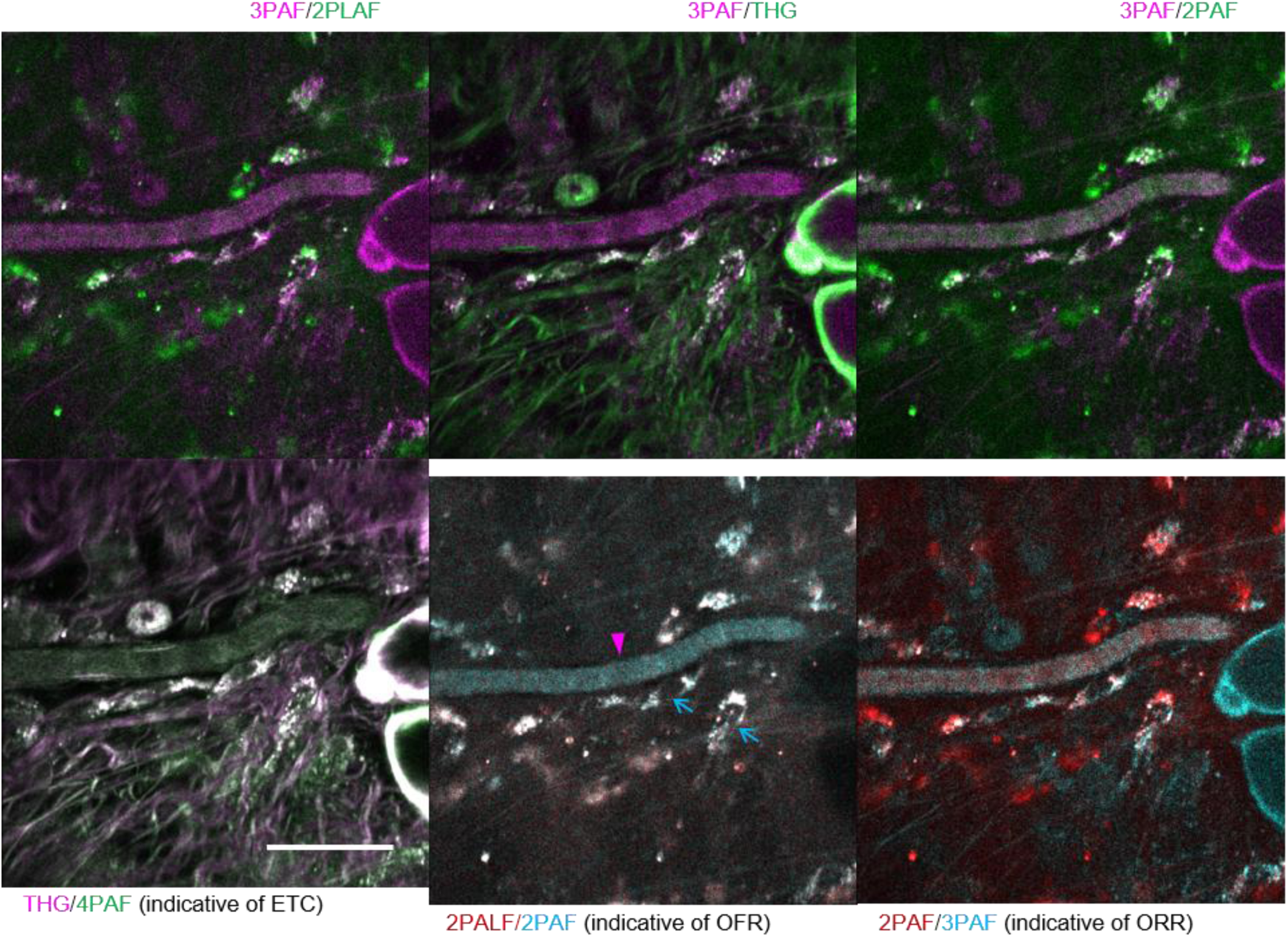
Detection of multiple cell types *in situ* by dual-color SOMI images. Erythrocytes in a blood vessel (arrowhead) versus fibroblasts (arrows) in a mouse skin flap under intravital imaging. Scale bar, 50 µm.

**Supplementary Fig. 15.**
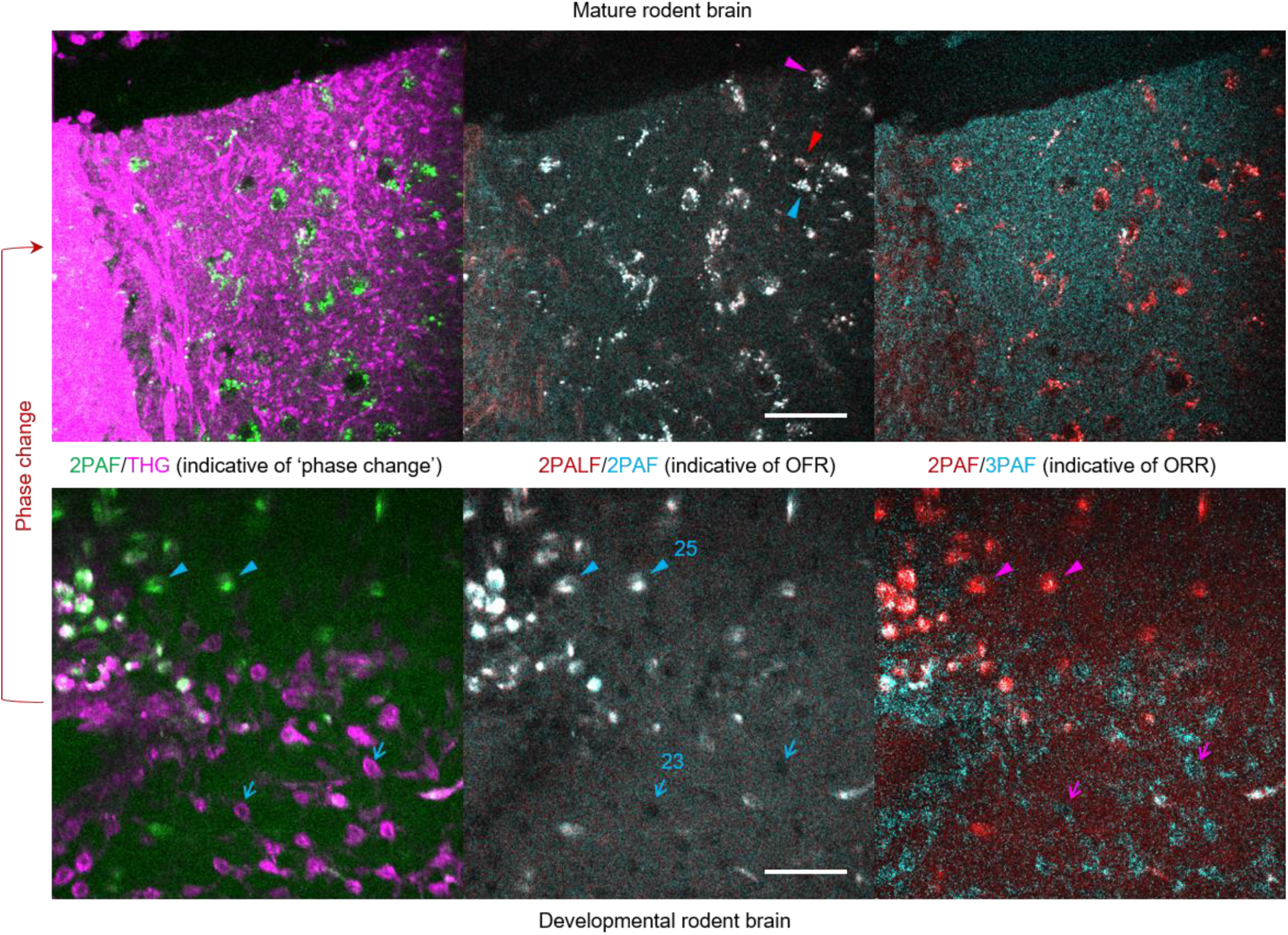
Dual-color SOMI visualization of mature rat brain (top) versus E13 embryo mouse brain (bottom). Single neurons are identified by strong 2PAF (arrowheads) while single oligodendrocyte progenitor cells by strong THG (arrows), which appear to migrate along brain vasculature (see Supplementary Movie 6). By comparing 2PAF/THG images, the oligodendrocyte progenitor cells may evolve into a continuous phase to surround the neurons via a ‘phase change’ like process in brain development. Scale bar, 50 µm.

**Supplementary Fig. 16.**
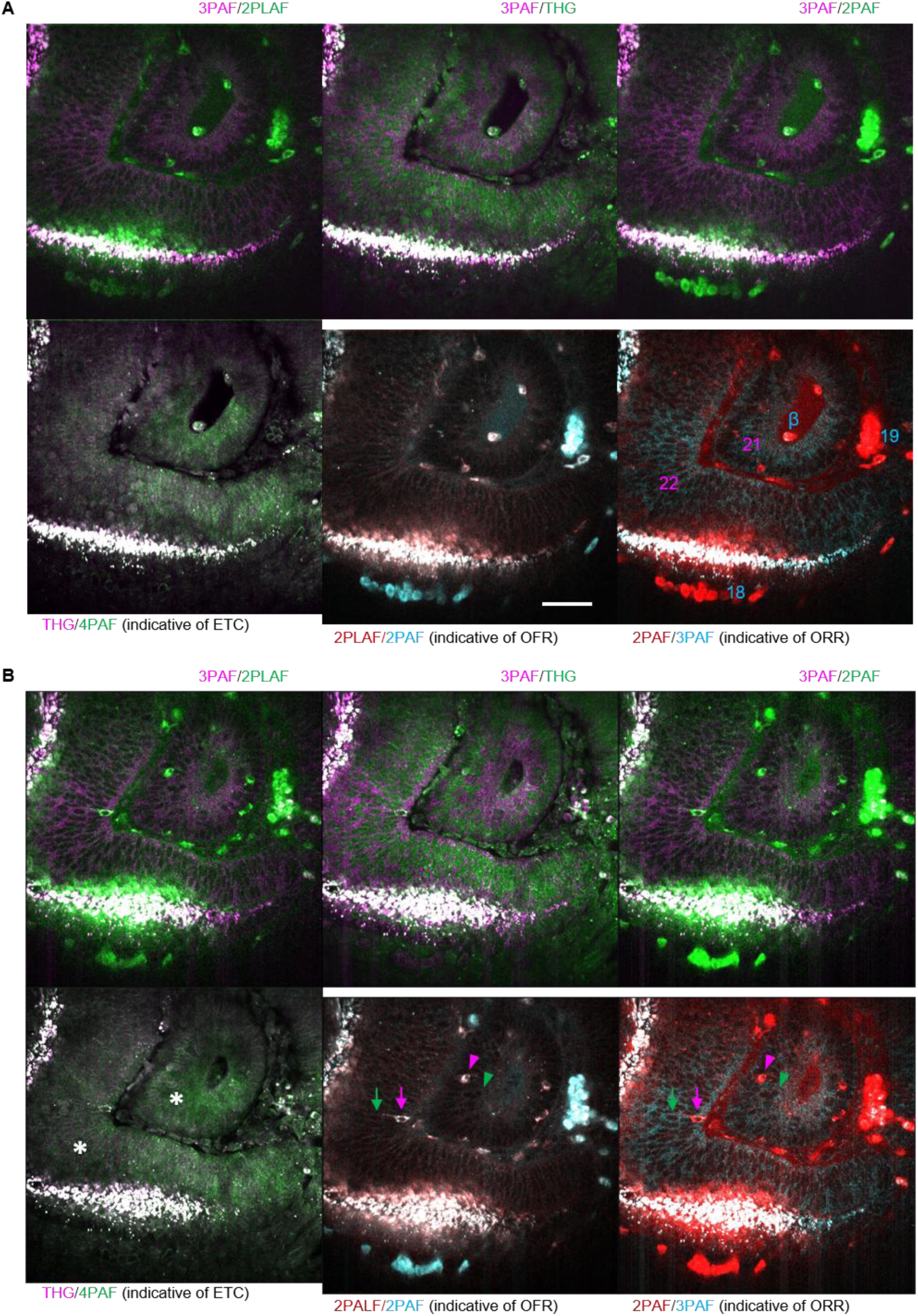
Developing eye of E13 mouse embryo at two imaging depths. Emergence of two cells inside the lens at one depth (top, β) not observable from another depth (bottom), and emergence of a specific cell at one depth (bottom, magenta arrows) not observable from another depth (top) (see Supplementary Movie 4). Selective dual-color visualizations (bottom) reveal the THG-4PAF intensity correlation in the lens and optic cup with a gray-like hue (stars) and a pair of cells with similar OFR but dramatically different ORR in the optic cup (arrows) or the lens (arrowheads) not obvious from single-color visualizations (not shown). The more oxidized cells with a high ORR (magenta arrow and arrowhead) are rare and may be attributed to residential stem cells. Scale bar, 50 µm.

**Supplementary Fig. 17.**
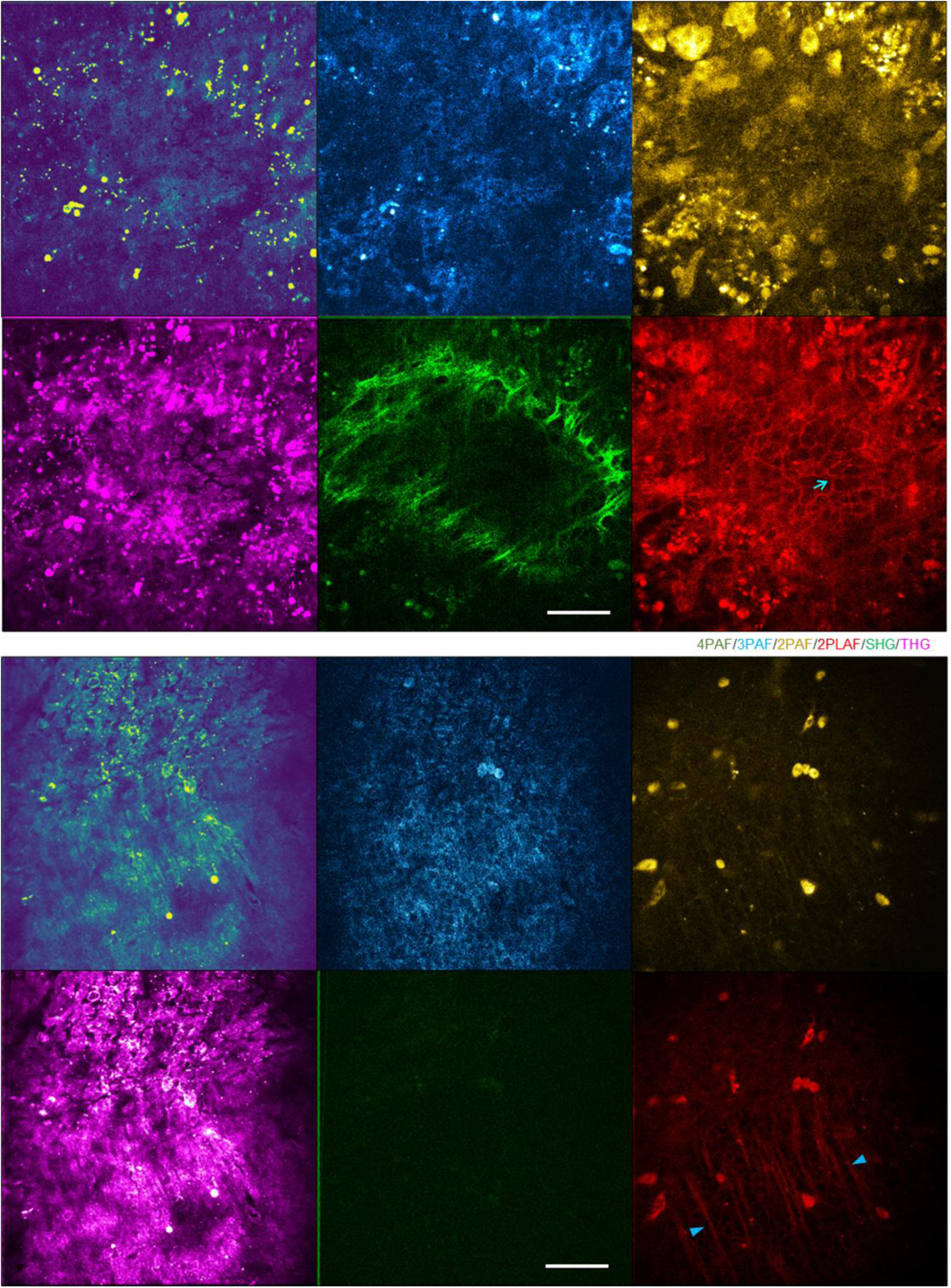
Two views of tissue microenvironment in mouse yolk sac. Emergent endothelial cells visible only by 2PLAF (arrow) may evolve into non-collagen/elastin fibers visible only by 2PLAF (arrowheads) in a pre-maturely aged organ (yolk sac), mimicking the progression of chronic diseases in brain, heart, and other aged organs. Scale bar, 50 µm.

**Supplementary Fig. 18.**
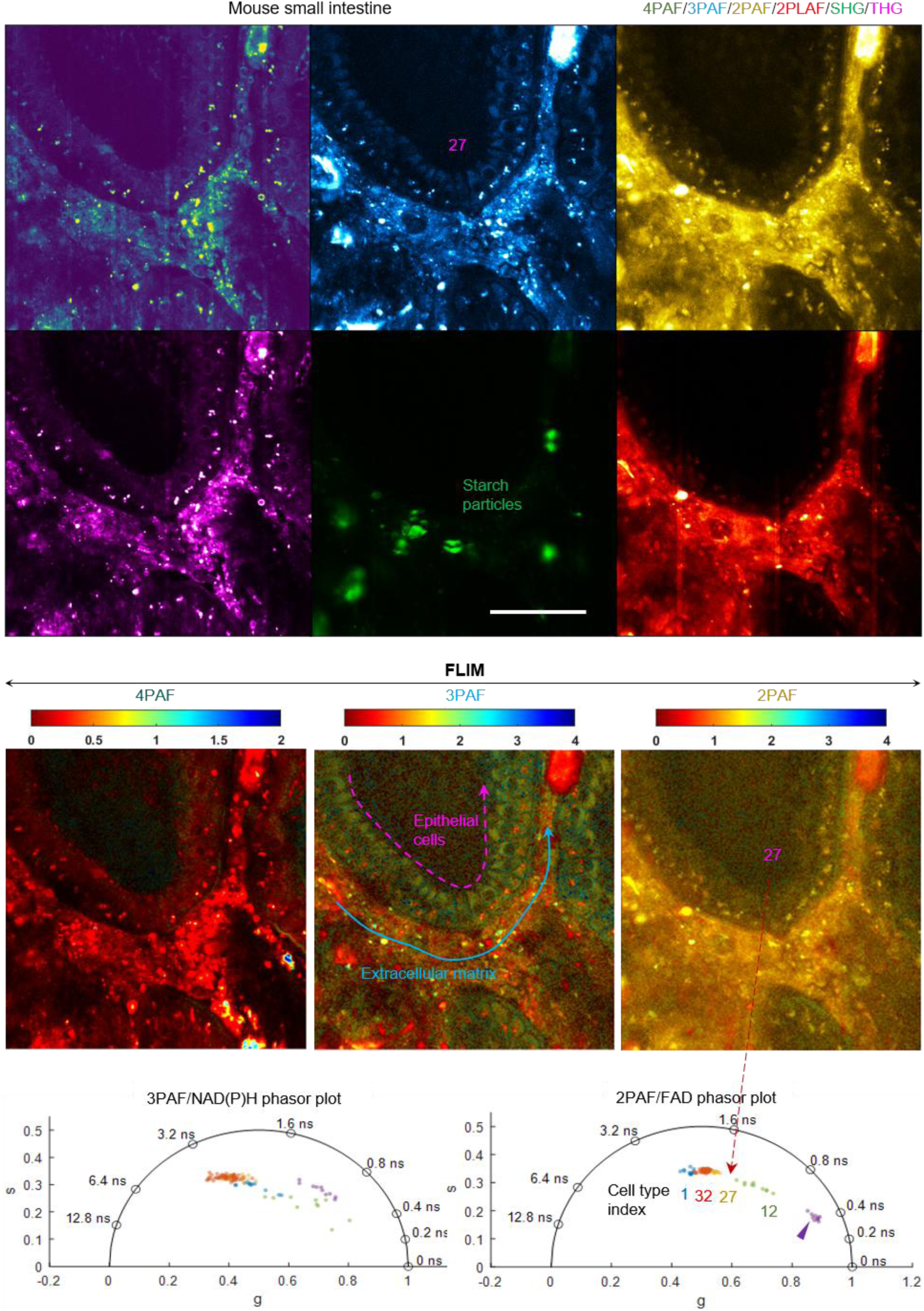
FLIM-incorporated SOMI profiling of single cells in tissue microenvironment. (Top): Co-registered 6-color SOMI images obtained from a niche of *ex vivo* mouse intestine with visible epithelial cells (Cell type 27). (Bottom): 3-color FLIM images with intensity overlay (9-pixel averaging over neighboring pixels) and NAD(P)H versus FAD phasor distributions of segmented cells including human breast cancer cells (blue dots, n = 12; Cell type 1), rabbit intestine stromal cells (red dots, n = 72; Cell type 32), mouse intestine epithelial cells (yellow dots, n = 9; Cell type 27), *in vitro* mouse neural stem cells (green dots, n = 10; Cell type 12), and *in vitro* AP3-dye-labeled BHK-21 (purple dots, n = 10). The FAD phasor distribution resolves these cell types better than the NAD(P)H phasor distribution. Scale bar, 50 µm.

**Supplementary Movie 1.** Selective dual-color time-lapse imaging (67-s) of the abaxial side of a green ivy leaf in one cycle of Kautsky effect showing increasingly visible chloroplasts (magenta dots).

**Supplementary Movie 2.** Time-lapse intravital imaging of mouse mammary tissue by simultaneous label-free autofluorescence multi-harmonic microscopy, showing a spike of 2PAF/FAD (yellow) signal in a peripheral neuron and a subsequent hot-spot (white) due to phototoxicity.

**Supplementary Movie 3.** Single-cell pharmacokinetic imaging (300-s) of *in vitro* hamster kidney cells demonstrating the ‘sensing’ ability of the cells to a transient exposure of BAM15 (see a flash of THG/magenta signal).

**Supplementary Movie 4.** Four-color volumetric imaging of a developing lens of E13 mouse embryo from 0- to 165-µm depth range.

**Supplementary Movie 5.** Six-color SOMI volumetric imaging of a ∼16-cell stage bovine embryo from 0- to 100-µm depth range.

**Supplementary Movie 6.** Selective dual- or single-color volumetric imaging of rat brain slice (top) with minimum collagen or weak SHG signal and *ex vivo* E13 mouse embryo brain (bottom) with prominent collagen or strong SHG signal from 20- to 100-µm depth range indicating a ‘phase change’ of brain development due to myelination (e.g. development from isolated oligodendrocyte progenitor cells in a continuous phase with neurons into isolated neurons in a continuous phase of myelin) and mitigatory oligodendrocyte progenitor cells along brain vasculature.

**Supplementary Movie 7.** Naturally moving *C. elegans* worm with a few spherically shaped eggs visible at some moments by time-lapse SOMI (80 frames in 110 s).

